# Primary somatosensory cortex and cerebellum play comprehensive yet flexible roles in affective touch

**DOI:** 10.64898/2026.12.17.774782

**Authors:** Giovanni Novembre, Kajsa Igelström, India Morrison

## Abstract

During pleasant touch stimulation, hemodynamic responses in primary somatosensory cortex and posterior insula and have been observed to segregate functionally. Stroking the arm skin at moderate, pleasant speeds has preferentially engaged posterior insula and nearby parietal opercular regions (PI/PO), while faster, less-pleasant stroking and palm stimulation have activated primary somatosensory cortex (SI). Though the tactile features of stimulus speed and site form a crucial basis for affective touch processing, their relative and specific contributions have never been directly tested. This study therefore aimed to disentangle contributions of stimulation site (arm vs. palm) and stroking speed (slower, 3 cm/s vs. faster, 30 cm/s) within SI and PI/PO, across two fMRI experiments. When site and speed factors were included in the same statistical model, SI and PI/PO responded robustly to palm stimulation, with multivoxel pattern analysis (MVPA) indicating that they jointly discriminated among all four combinations of stroking speed and stimulation site (Experiment 1). SI/MI showed both selective and discriminative responses when arm and palm stroking were included alongside a factor that was orthogonal to tactile features (whether the touch came from a partner or a stranger; Experiment 2). In both experiments, as well as across univariate and multivariate analyses, tactile stimulus features engaged Lobules V/VI and VII/VIII of the cerebellum with a functional profile comparable to that of SI/MI responses. These findings indicate that somatosensory cortices and cerebellum process multiple tactile feature dimensions, and imply that cortical responses to tactile stimulus features are flexible, depending on context and experimental design details.

## Introduction

Interpersonal touch during close social interactions can possess a strong positively-affective component. Yet the properties underlying the tactile neural processing of such “affective touch” are varied and complex. A fruitful approach to capturing some of the relevant features of affective touch has been to focus on the subjectively pleasant qualities of caress-like stroking on the skin, e.g. [1–13]. Using this approach, neuroscientific investigations of human pleasant touch have consistently shown that the posterior insula (PI) and nearby parietal operculum (PO) exhibit a functional preference for caress-like skin stroking on the arm, robust across various studies and experimental paradigms [14]. At the same time, primary somatosensory cortex (SI) has shown preferences for brisk stroking on the arm as well as stroking on the palm [14, 15]. However, the basis of the functional selectivity of PI/PO and both primary and secondary somatosensory cortices for different features of affective touch stimulation has never been systematically explored.

Sensitivity to how fast touch moves over the skin surface is a major characteristic of tactile processing in PI/PO. In human neuroimaging studies, PI/PO has consistently discriminated between slower and faster stroking speeds on the arm, with preferences largely for moderate speeds [2, 15, 16]. Similar selectivity among different velocities of dynamic touch has also been observed in the insular cortex of macaque monkeys [17–20], even when the animal is sedated [21]. This velocity-selectivity is consistent with PI/PO’s position as one of the first cortical regions to receive somatosensory input from specific peripheral afferent pathways in the spinothalamic tract (STT). This includes input from a subtype of touch-sensitive C afferent, referred to as C-tactile or CT afferents in humans. CT firing frequency increases for stroking speeds perceived as more pleasant (around 3-10 cm/s), decreasing for faster (about 30 cm/s) and slower (about 0.3 cm/s) speeds [1,22].

In humans, PI/PO has also shown selective responses for stroking on the arm compared to the palm [14–16]. This is consistent with putative CT afferent input as well, since CT afferents are found in hair-follicle-containing skin (as on the arm) and are sparse or nonexistent in the glabrous (smooth) skin of the palm, e.g. [23], but see [24]. In contrast, palm compared to arm touch preferentially activates SI [14, 15, 25]. SI’s preference for palm stimulation is consistent with the high degree of input to SI from large-diameter, thickly-myelinated Aβ afferents, which densely innervate the palm skin and ascend to the brain via the dorsal column spinal pathway. Tactile processing in this pathway is rapid and highly spatially acute, associated with “discriminative” processing and sensorimotor coordination, especially of the hands [26–29].

The apparent tactile feature selectivity of PI/PO and SI has been interpreted as indicating a functional dissociation between affective and discriminative touch. Such strong selectivity differences would support the proposal that these regions contain neural populations which preferentially process distinct aspects of stimulus location and velocity. This idea lends itself in turn to the interpretation that affective touch is dissociable from discriminative touch, at least to some degree. In this perspective, central tactile processing occurs along more or less segregated neural pathways, determined in large part by different spinal inputs, perhaps even giving rise to distinct categories of tactile perception. On the other hand, if selectivity for stimulus features such as stimulation site and stroking speed are less robust across experimental paradigms and analytical approaches, it would indicate that cortical touch processing might be contingent on aspects of experimental testing (such as what condition sets and tasks are presented in the experimental paradigm), as well as methodological and analytical factors (such as how the experiment is designed and analyzed).

If cortical network processing of affective touch is *not* primarily driven by peripheral afferent signaling, selective activations in PI/PO and SI for speed and stimulus site would offer limited insight into their respective functional roles. Since speed and stimulus site have been independently tested but never included in the same paradigm, it has not yet been ruled out whether presenting them in the same experiment would give rise to an interaction among these factors in BOLD responses, or some other shift in previously-observed selectivity patterns in PI and SI. A further possibility is that SI or other somatosensory regions can distinguish among these factors, yet without necessarily being selective for any specific one in a factorial contrast.

In Experiment 1 of the present study, we therefore explored the relative effects of soft brush stroking on the arm and palm at 3 cm/s and 30 cm/s in the same paradigm. We predicted that PI/PO would show selective activation for arm and 3 cm/s stroking, and that SI activation would be selective for palm and 30 cm/s stroking, with possible interactions between stimulus and site in these regions. In Experiment 2, we performed a focused analysis on a dataset involving stroking touch on the arm or palm, delivered not by an experimenter’s brush (as in Experiment 1) but by touch from participants’ familiar partner or an unfamiliar stranger. The touch was therefore less controlled in terms of stimulus features such as velocity but carried greater social significance. The aim of this analysis was to investigate whether cortical selectivity for stroking to the arm and palm would be influenced by the familiarity of the person delivering the touch (partner or stranger) or the order of their presentation (partner before stranger or vice-versa), or both. For Experiment 2, we predicted that PI/PO would show selectivity for arm touch and SI for palm, irrespective of toucher familiarity and order.

For both Experiment 1 and Experiment 2, a secondary aim was to chart any selective responses to stimulus properties (velocity, stimulation site, toucher familiarity) in the cerebellum. The functional contribution to affective touch of cerebellar sensorimotor processing has remained virtually uninvestigated. The cerebellum analysis was wholly exploratory, but we expected tactile activation in lobules IV and V, consistent with previous literature on tactile selectivity of BOLD responses in cerebellum, e.g. [30]. We also predicted that cerebellar activity would vary across conditions following a response pattern similar to that of SI.

## Materials and methods

### Experiment 1

#### Participants

Nineteen healthy participants (11 female; age range 19-48) took part in the study. Ethical approval was obtained from the Regional Ethical Review Board in Linköping, Sweden. All participants gave informed consent in accordance with the Declaration of Helsinki and were compensated for their time at 200 SEK/hour.

#### Experimental design and session structure

The experimental paradigm employed a 2 × 2 within-subject factorial design with the factors *Site* (arm vs. palm) and *Speed* (3 cm/s, “slow” vs. 30 cm/s, “fast”). Participants received 12-second brush strokes on the left lower arm across two 7-minute runs. Each run comprised twelve stimulation trials (three per condition, pseudorandomized). Following each brush stroke, participants rated the pleasantness of the stimulation on a Visual Analog Scale ranging from “very unpleasant” to “very pleasant.” *fMRI data acquisition.* MRI data were acquired using a 3.0 Tesla Siemens scanner (Prisma, Siemens) with a 64-channel head coil. For each functional run, 500 2D T2*-weighted echo-planar images (EPIs) were acquired (repetition time: 901 ms; echo time: 30 ms; slice thickness: 3 mm; no slice gap; matrix size: 64 × 64; field of view: 488 × 488 mm^2^; in-plane voxel resolution: 3 mm^2^; flip angle: Ernst angle, 59°). Three dummy volumes were acquired before each scan to ensure that data collection started after magnetizations reached a steady state. A high-resolution 3D T1-weighted (MP-RAGE) anatomical image was acquired before the first EPI (repetition time: 2300ms; slice thickness: 0.90 mm; no slice gap; matrix size: 64 × 64; field of view: 288 × 288 mm^2^; voxel resolution: 0.87 × 0.87 × 0.90 mm; flip angle: 8°, number of slices: 208).

### fMRI preprocessing and analysis

#### Univariate whole brain analysis

Preprocessing and statistical analysis were performed using Analysis of Functional Neuroimages (AFNI) statistical software (version 19.1.12). Functional data were first de-spiked. Each EPI volume and the T1 were then aligned to the EPI volume with the minimum outlier fraction (using the AFNI outlier definition) to correct for motion. Functional images were warped to the MNI 152 template using a combination of affine and non-linear transformations (31). Finally, spatial smoothing was applied with a 4 mm full-width at the half-maximum filter. Residual effects of head motion were corrected by including the estimated motion parameters (and their first-order derivatives) as regressors of no interest. Motion censoring was applied using a framewise displacement threshold of 0.3 mm and a voxel outlier limit of 5% per TR. Across subjects and conditions of interest, a mean of 662.53 TRs were retained out of 668 (M = 99.18%, SD = 1.09%, range = 95.81–100%). The number of retained TRs did not differ significantly across conditions (Friedman χ²(3) = 1.61, p = .657, RM-ANOVA all p > .05; all tests run on SPSS 30, IBM), indicating that motion did not differentially affect any experimental condition. For each participant, whole-brain voxel-wise general linear models (GLM) were created after concatenation of the two runs. One regressor (convolved with a standard model of the hemodynamic response function, HRF) modeled each of the conditions: slow arm, fast arm, slow palm, fast palm. Each regressor modeled 10s within the 12s touch periods, beginning 2s after the onset of touch stimulation and ending with stimulation offset. We also included additional regressors of no interest to model the effects of motor responses during the rating of the touch stimuli.

At the group level, we performed a linear mixed-effects modeling analysis (3dLME in AFNI) to reveal blood-oxygen-level-dependent (BOLD) activations related to the site of stimulation (arm, palm), the speed of stimulation (slow, fast), and the pleasantness rating. Pleasantness ratings were operationalized as the average score for each condition per participant, and these values were mean-centered within each of the four conditions prior to analysis. The maps were first thresholded at *p* < .002 (voxel-level); then, AFNI program 3dClustSim was used to determine cluster-size thresholds for identifying effects significant at *α* = .05 family-wise-error (FWE, within-cluster). Average spatial smoothness estimates, across all participants, used by 3dClustSim were obtained using the 3dFWHMx function with the ACF flag, as per AFNI recommendations (31).

Because AFNI reports only one peak coordinate per surviving cluster, a custom script was used to identify the top 10 peaks within each cluster, with a minimum separation of 10 mm between peaks.

#### Univariate cerebellum analysis

To achieve higher accuracy in cerebellar activation mapping through the SUIT toolbox (integrated within SPM, https://www.diedrichsenlab.org/imaging/suit.htm), we re-preprocessed the raw imaging data using SPM12. For each participant, functional volumes were first realigned to the mean image across the two runs and then co-registered to the anatomical image.

Whole-brain voxel-wise GLMs were then constructed in the same way as in the AFNI analysis, modeling the four touch conditions (slow arm, fast arm, slow palm, fast palm) convolved with a canonical HRF, and including regressors of no interest to account for head motion and the motion related to the rating intervals. From these models, beta maps were generated for each condition. The cerebellum was then isolated from each participant’s anatomical image using the SUIT isolation procedure, and the resulting mask was used to normalize the condition-specific beta maps to SUIT space. The normalized maps were resliced into the SUIT atlas space and subsequently smoothed with a 4 mm full-width at half-maximum Gaussian kernel prior to group-level analysis. At the group level, a full factorial 2 × 2 ANOVA was conducted to examine the effects of touch speed (slow vs. fast) and touch location (arm vs. palm) on cerebellar activation. Statistical significance was assessed using a voxel-level threshold of *p* < 0.001 (uncorrected) combined with cluster-level family-wise error correction at *p* < 0.05 (FWE).

#### Multivoxel Pattern Analysis

Multivoxel pattern analysis (MVPA) was performed using The Decoding Toolbox (TDT) implemented in SPM12 to examine whether distributed activation patterns discriminated between stimulation site and stroking velocity within the 2 × 2 factorial design. Functional images were realigned and coregistered to the anatomical T1-weighted image. At the first level, a general linear model (GLM) was specified including condition-specific regressors modeling the factorial combination of stimulation site and velocity (slow arm, slow palm, fast arm, fast palm). Regressors modeling the rating period and the six motion parameters derived from realignment were included as regressors of no interest, yielding condition-specific beta images for each participant.

These beta images were entered into whole-brain searchlight analyses (radius = 3 voxels) using a linear support vector machine (SVM) classifier. A four-class decoding analysis was first conducted to discriminate among the four factorial conditions (chance level = 25%). To assess the main effects of stimulation site and velocity, two additional binary decoding analyses were performed: arm versus palm (collapsed across velocity) and slow versus fast (collapsed across stimulation site), each with a chance level of 50%. Because all conditions were present within each run, a leave-one-run-out cross-validation scheme was employed to ensure independence between training and test data.

Decoding was restricted to gray matter by applying a subject-specific gray matter mask derived from segmentation of the T1-weighted image. Decoding performance was quantified as accuracy minus chance, resulting in individual accuracy-minus-chance maps for each of the three classifiers. In addition, the confusion matrix was obtained at each searchlight location, i.e. the percentage of test samples of each true condition assigned to each predicted condition. Each cell of the matrix was written as a separate map.

For group-level inference, T1-weighted images were segmented to obtain deformation fields, which were applied to normalize individual accuracy maps and confusion-matrix maps to MNI space. The normalized maps were smoothed with a 4 mm full-width at half-maximum (FWHM) Gaussian kernel. For each of the three classifiers, smoothed accuracy maps were submitted to a non-parametric one-sample t-test implemented in SnPM13, using 5,000 sign-flipping permutations to build the empirical null distribution. This approach was preferred over standard parametric inference given the known inflation of spatial autocorrelation in searchlight accuracy maps introduced by the overlapping searchlight neighborhoods, which violates the smoothness assumptions underlying Random Field Theory. Results were thresholded using a cluster-forming threshold of *p* < .001 uncorrected (T = 3.61, df = 18) with cluster-level family-wise error correction at p < .05. Because searchlight MVPA yielded large spatially extended clusters with numerous closely spaced local maxima, a separate custom MATLAB script was used to iteratively identify local maxima separated by a minimum Euclidean distance of 20 mm. To characterize which conditions drove classification, group-mean confusion matrices were extracted at each local maximum and averaged across the voxels of each significant cluster. For the four-class classifier, we further derived site accuracy (the percentage of samples assigned to a condition with the correct stimulation site, regardless of speed) and speed accuracy within site (the percentage of correctly sited samples also assigned the correct speed), each with a chance level of 50%. As local maxima and clusters were defined from the same data, confusion matrices were used descriptively and not tested statistically.

### Experiment 2

#### Participants

The sample for this study consisted of 35 participants (all females; age range: 19-40), representing a subset of a larger cohort previously described in [25]. These participants were selected for the current analysis based on the availability of complete fMRI datasets for all experimental sessions.

#### Experimental design and session structure

The experimental paradigm employed a 2 × 2 × 2 factorial design with the factors *Familiarity* (partner vs. stranger), *Site* (arm vs. palm), and *Order* (partner first, stranger first). Among the 35 participants included here, 18 were touched by their partner during the first run, and 17 were touched by the stranger. Participants received 12-second manual caresses on the right lower arm across two 7-minute runs (one per familiarity condition). Each run comprised twelve stimulation trials (6 for each site, pseudorandomized). Following each touch, participants rated the pleasantness of the stimulation on a Visual Analog Scale ranging from ‘the most unpleasant touch imaginable’ to ‘the most pleasant touch imaginable (see Handlin, Novembre et al., 2023 for further details).

#### fMRI data acquisition

MRI data for this study were acquired using the same setup as Experiment 1. The only difference was that 456 (rather than 500) 2D T2*-weighted echo-planar images (EPIs) were acquired for each run.

### fMRI preprocessing and analysis

#### Univariate whole brain analysis

Preprocessing was performed as in Experiment 1. Motion censoring was applied using a framewise displacement threshold of 0.3 mm and a voxel outlier limit of 5% per TR. Across subjects, a mean of 641.8 TRs were retained out of 668 (M = 96.1%, SD = 4.8%, range = 84.0–100%). Four subjects lost more than 10% of their data (range of available data: 84.0–89.4%) but were retained in the analysis to maximize the amount of available data. Crucially, the number of retained TRs did not differ significantly across conditions (Friedman χ²(3) = 3.70, p = .296; RM-ANOVA all *p* > .05), indicating that motion did not differentially affect any experimental condition and that the data loss was balanced across conditions. For each participant, whole-brain voxel-wise GLMs were created separately for the Partner run and the Stranger run, and both were fed as separate inputs into the group-level analysis. One regressor (convolved with a standard HRF) modeled each of the conditions: partner arm, partner palm, stranger arm, stranger palm. Additional regressors of no interest modeled the effects of motor responses during the rating of touch stimuli separately for the Partner and Stranger runs.

At the group level, a linear mixed-effects modeling analysis (3dLME in AFNI) was performed to reveal BOLD activations related to the familiarity of the toucher (partner, stranger), the site of stimulation (arm, palm), and the pleasantness rating. As in Experiment 1, pleasantness ratings were operationalized as the average score for each condition per participant and mean-centered within each of the four conditions prior to analysis. The same thresholding procedure as in Study 1 was applied (voxel-level *p* < .002, cluster-level α = .05 FWE), and a custom script was used to extract the coordinates for the first 10 peaks with the highest F scores for each surviving cluster.

#### Univariate cerebellum analysis

Raw data were preprocessed in SPM12 and the same pipeline as for Study 1 was followed, with the only difference that the two runs (partner and stranger) were preprocessed independently, matching the whole-brain approach. Whole-brain voxel-wise GLMs modeled the two conditions for each run (partner arm, partner palm, and stranger arm, stranger palm, respectively) and included regressors of no interest to account for head motion and motion during rating periods. At the group level, a full factorial 2 × 2 ANOVA was conducted to examine the effects of touch Site (arm vs. palm) and Familiarity (partner vs. stranger) on cerebellar activation. Statistical significance was assessed using a voxel-level threshold of *p* < 0.001 (uncorrected) combined with cluster-level family-wise error correction at *p* < 0.05 (FWE).

#### Multivariate pattern analysis (MVPA)

Experiment 2 followed the same preprocessing pipeline as Experiment 1. Differently from the univariate GLM, here the runs were concatenated and modeled within a single first-level GLM to ensure consistent voxel-wise scaling and maximize pattern stability across conditions, while including run-specific regressors to account for mean signal differences between runs. Therefore, the GLM was specified with four separate regressors corresponding to partner arm, partner palm, stranger arm, and stranger palm stimulation. Rating-period regressors and the six motion parameters were included as regressors of no interest. This resulted in four condition-specific beta images per participant (partner arm, partner palm, stranger arm, stranger palm).

Unlike Experiment 1, the two scanning runs corresponded to different social contexts (partner touch in one run and stranger touch in the other), resulting in complete confounding between social identity and run. Under these circumstances, partner versus stranger could not be decoded with leave-one-run-out cross-validation, because each training set would have contained only a single class. More fundamentally, any cross-validated partner-versus-stranger decoding would necessarily reflect run-related variance rather than social-identity-specific neural representations. Accordingly, identity-based decoding was not performed.

Instead, decoding analyses discriminated arm versus palm stimulation. Because both stimulation sites were represented within each run, we used a leave-one-run-out cross-validation scheme in which the classifier was trained on the arm and palm patterns from one social context and tested on those from the other, and vice versa. This ensured that training and test data were independent and class-balanced in every fold. It also meant that above-chance decoding required site-related patterns that generalized across social contexts (partner and stranger touch). As in Study 1, decoding was restricted to gray matter using subject-specific masks derived from T1 segmentation. Obtained accuracy-minus-chance maps were normalized to MNI space using the deformation fields obtained from segmentation, smoothed with a 4 mm FWHM Gaussian kernel, and entered a second-level non-parametric one-sample t-tests implemented in SnPM13, using 5,000 sign-flipping permutations to build the empirical null distribution, as described in Study 1. Results were thresholded using a cluster-forming threshold of *p* < .001 uncorrected (T = 3.37, df = 34) with cluster-level family-wise error correction at *p* < .05. As in Experiment 1, confusion matrices were also obtained and summarized at local maxima and across significant clusters.

## Results

### Experiment 1

#### Pleasantness ratings

Average pleasantness ratings calculated for each condition for each participant entered a Repeated-Measure ANOVA on SPSS 30, IBM (factors: Site and Speed; Figure 1). The results of the repeated-measures ANOVA revealed a significant interaction between Site and Speed, F(1,18) = 4.77, p = .042, indicating that the effect of speed on pleasantness ratings differed between the arm and the palm. Specifically, the drop in pleasantness from slow (3 cm/s) to fast (30 cm/s) touch was greater on the arm than on the palm. This was supported by significant main effects of Speed, F(1,18) = 26.74, *p* < .001, with slow touch rated as more pleasant than fast touch, and Site, F(1,18) = 10.67, *p* = .004, with touch on the arm rated as more pleasant than on the palm.

**Figure 1.**
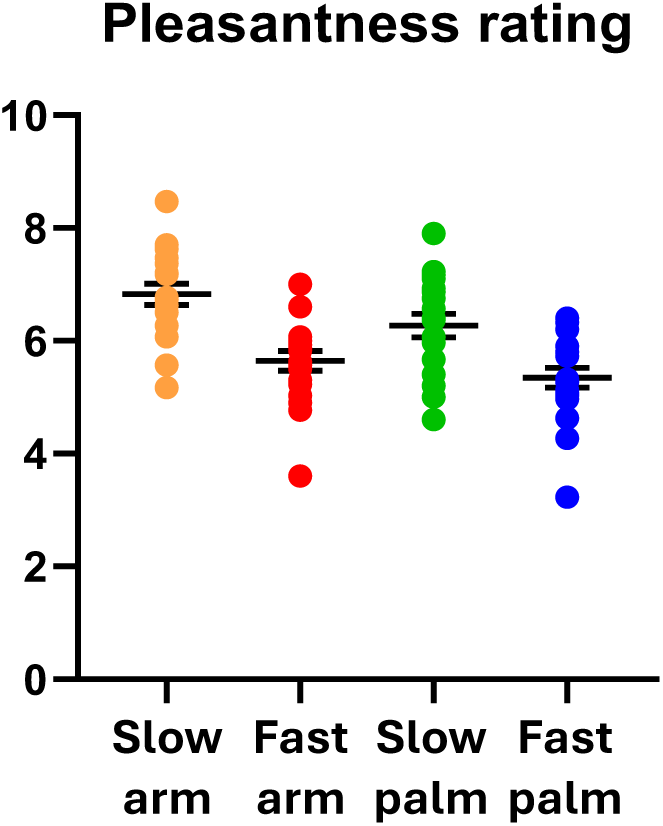
Pleasantness ratings for Experiment 1. Each circle represents the mean pleasantness rating for one participant per condition. Black horizontal lines represent the group mean and standard error of the mean (SEM).

#### Univariate whole brain analysis

Based on 3dClustSim simulations, a minimum cluster size of 8 voxels was required for a cluster to be considered significant at α = .05 FWE. Peak activations and related statistics are reported in Tables 1–2 and Supplementary Tables 1-4, and thresholded maps of significant main effects are reported in Figure 2. For descriptive purposes, single-condition T-maps for each stimulation condition are also shown in the figure. These maps illustrate condition-specific activation patterns but were not subjected to additional statistical inference beyond the LME results reported below.

**Figure 2.**
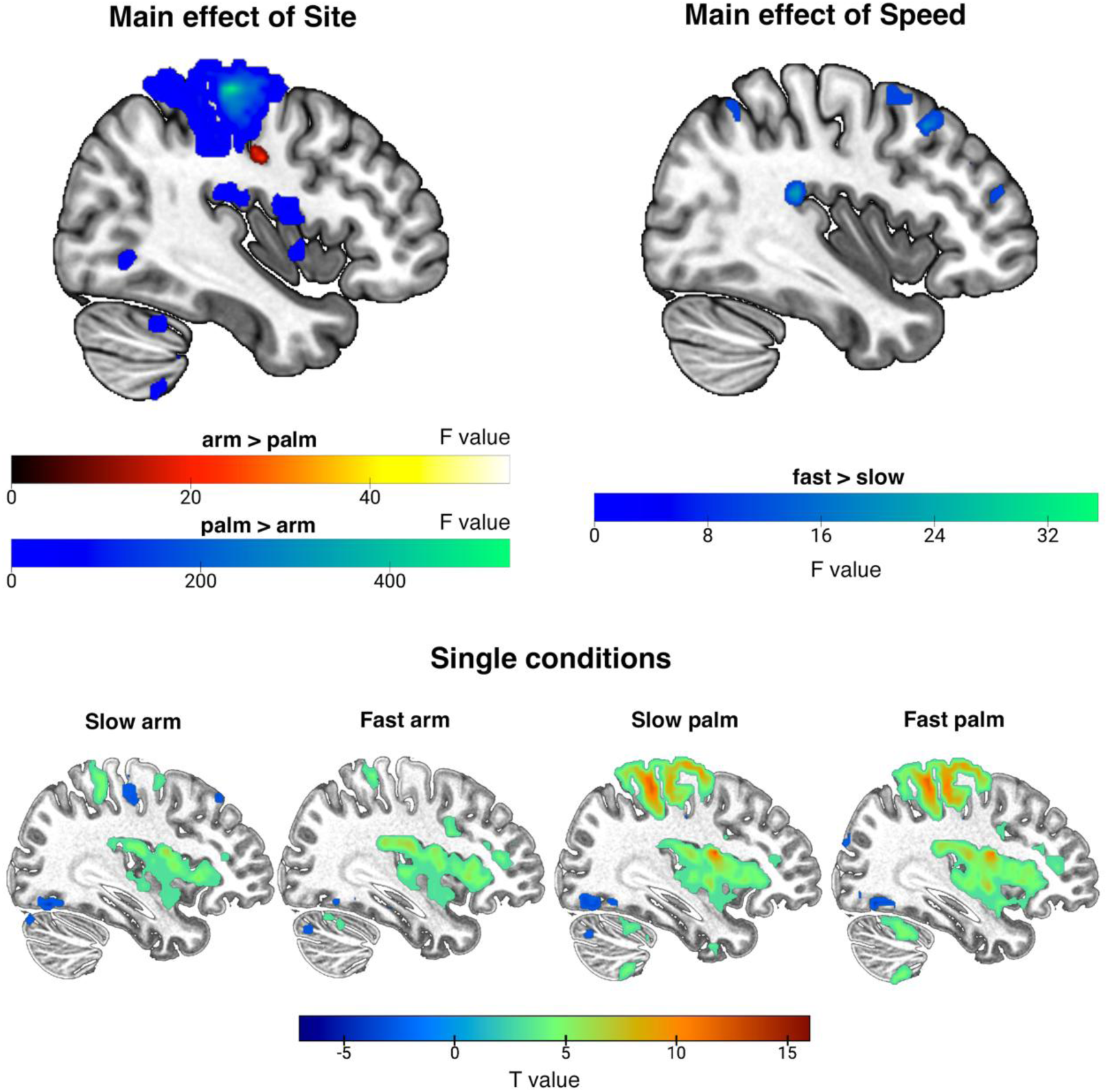
Univariate whole-brain results for Experiment 1. Top row: Clusters of significant activation for the main effect of stimulation site (left) and main effect of stroking velocity (right), displayed on a sagittal section (x = 40 and x =39, respectively) of a representative T1-weighted image. For the main effect of site, warm colors (red–yellow) indicate greater activation for arm > palm and cool colors (blue–green) indicate greater activation for palm > arm. For the main effect of velocity, cool colors (blue–green) indicate greater activation for fast > slow stroking. Color bars reflect F values. Bottom row: Activation maps for each of the four individual conditions (Slow arm, Fast arm, Slow palm, Fast palm), displayed on a sagittal section (x = 36 for all) with the shared color bar reflecting T values. All results thresholded at p < .002 uncorrected at the voxel level with cluster-level family-wise error correction at p < .05 (k = 10).

**Table 1.** Univariate whole-brain analysis: main effect of stimulation site.

| Region | H | x | y | z | *F* |
|---|---|---|---|---|---|
| ***Palm > Arm*** |  |  |  |  |  |
| **Cluster 1** (1,863 voxels) |  |  |  |  |  |
| Precentral Gyrus | R | 40 | −23 | 61 | 571.24 |
| Postcentral Gyrus | R | 55 | −17 | 52 | 322.67 |
| Postcentral Gyrus | R | 55 | −20 | 40 | 178.00 |
| Postcentral Gyrus | R | 46 | −32 | 58 | 152.04 |
| Postcentral Gyrus | R | 34 | −38 | 52 | 151.56 |
| Precentral Gyrus | R | 28 | −14 | 70 | 101.12 |
| Rolandic Operculum | R | 49 | −17 | 16 | 94.05 |
| Postcentral Gyrus | R | 61 | −11 | 37 | 93.23 |
| Superior Parietal Lobule | R | 34 | −53 | 64 | 79.90 |
| Supplementary Motor Area | R | 4 | −5 | 55 | 73.13 |
| **Cluster 2** (1,069 voxels) |  |  |  |  |  |
| Inferior Parietal Lobule | L | −50 | −26 | 46 | 194.71 |
| Postcentral Gyrus | L | −50 | −35 | 55 | 136.52 |
| Supramarginal Gyrus | L | −59 | −23 | 37 | 115.24 |
| Postcentral Gyrus | L | −41 | −44 | 61 | 99.44 |
| Rolandic Operculum | L | −50 | −23 | 22 | 89.44 |
| Postcentral Gyrus | L | −65 | −17 | 31 | 82.51 |
| Superior Parietal Lobule | L | −35 | −50 | 70 | 67.87 |
| Superior Parietal Lobule | L | −23 | −53 | 67 | 55.91 |
| Supramarginal Gyrus | L | −68 | −32 | 38 | 43.06 |
| Postcentral Gyrus | L | −35 | −38 | 70 | 36.54 |
| **Cluster 3** (820 voxels) |  |  |  |  |  |
| Cerebellum, lobule VI | L | −20 | −53 | −23 | 329.14 |
| Cerebellum, lobule VIII | L | −20 | −62 | −59 | 166.18 |
| Cerebellum, lobule VI | L | −5 | −65 | −23 | 158.18 |
| Cerebellum, lobule VIII | L | −5 | −71 | −41 | 110.74 |
| Cerebellum, lobule IV–V | L | −5 | −59 | −11 | 107.89 |
| Cerebellum, lobule VI | L | −17 | −68 | −17 | 85.87 |
| Cerebellum, lobule VIII | L | −32 | −44 | −53 | 38.03 |
| Cerebellum, lobule VIII | L | −23 | −77 | −56 | 24.02 |
| **Cluster 4** (277 voxels) |  |  |  |  |  |
| Cerebellum, lobule VIII | R | 22 | −59 | −59 | 46.29 |
| Cerebellum, lobule VIII | R | 16 | −68 | −50 | 40.09 |
| Cerebellum, lobule VII | R | 7 | −77 | −50 | 39.34 |
| Cerebellum, lobule VIII | R | 28 | −44 | −50 | 35.64 |
| **Cluster 5** (255 voxels) |  |  |  |  |  |
| Precentral Gyrus | L | −35 | −14 | 67 | 91.27 |
| Paracentral Lobule | L | −8 | −14 | 76 | 42.42 |
| Superior Frontal Gyrus | L | −20 | 4 | 70 | 22.63 |
| Middle Frontal Gyrus | L | −29 | 1 | 64 | 14.32 |
| **Cluster 6** (162 voxels) |  |  |  |  |  |
| Cerebellum, lobule VI | R | 25 | −53 | −23 | 77.34 |
| Cerebellum, lobule VI | R | 16 | −68 | −23 | 56.50 |
| Cerebellum, Crus I | R | 40 | −50 | −32 | 30.16 |
| Cerebellum, lobule VI | R | 28 | −59 | −35 | 16.08 |
| **Cluster 7** (128 voxels) |  |  |  |  |  |
| Inferior Occipital Gyrus | L | −56 | −65 | −17 | 26.59 |
| Inferior Occipital Gyrus | L | −56 | −71 | −8 | 26.09 |
| Middle Temporal Gyrus | L | −59 | −65 | 4 | 21.64 |
| Middle Temporal Gyrus | L | −47 | −65 | 7 | 18.26 |
| **Cluster 8** (102 voxels) |  |  |  |  |  |
| Insula | L | −41 | −8 | 1 | 47.39 |
| Insula | L | −38 | −2 | 16 | 47.06 |
| **Cluster 9** (100 voxels) |  |  |  |  |  |
| Precentral Gyrus | L | −59 | 1 | 37 | 79.59 |
| **Cluster 10** (92 voxels) |  |  |  |  |  |
| Inferior Temporal Gyrus | R | 46 | −62 | −5 | 49.84 |
| **Cluster 11** (92 voxels) |  |  |  |  |  |
| Putamen | R | 28 | −8 | 4 | 83.20 |
| Putamen | R | 25 | 1 | 7 | 39.41 |
| **Cluster 12** (63 voxels) |  |  |  |  |  |
| Precentral Gyrus | R | 58 | 10 | 34 | 113.24 |
| Inferior Frontal Gyrus | R | 58 | 13 | 10 | 15.90 |
| **Cluster 13** (44 voxels) |  |  |  |  |  |
| Thalamus | R | 16 | −20 | 10 | 55.91 |
| Thalamus | R | 7 | −14 | 7 | 18.32 |
| **Cluster 14** (44 voxels) |  |  |  |  |  |
| Insula | R | 40 | 1 | 16 | 85.13 |
| **Cluster 15** (31 voxels) |  |  |  |  |  |
| Thalamus | L | −11 | −17 | 7 | 28.50 |
| Thalamus | L | −17 | −26 | 7 | 21.43 |
| **Cluster 16** (15 voxels) |  |  |  |  |  |
| Middle Cingulate Cortex | L | −2 | 13 | 34 | 16.53 |
| **Cluster 17** (12 voxels) |  |  |  |  |  |
| Cerebellum, lobule VI | R | 34 | −44 | −41 | 24.37 |
| **Cluster 18** (12 voxels) |  |  |  |  |  |
| Middle Frontal Gyrus | L | −32 | 40 | 34 | 20.56 |
| **Cluster 19** (8 voxels) |  |  |  |  |  |
| Insula | R | 40 | 1 | −2 | 19.78 |
| ***Arm > Palm*** |  |  |  |  |  |
| **Cluster 1** (102 voxels) |  |  |  |  |  |
| Postcentral Gyrus | L | −41 | −26 | 58 | 61.73 |
| Postcentral Gyrus | L | −44 | −20 | 43 | 36.61 |
| Precentral Gyrus | L | −29 | −29 | 61 | 19.98 |
| **Cluster 2** (66 voxels) |  |  |  |  |  |
| Cuneus | R | 13 | −89 | 43 | 35.34 |
| Superior Occipital Gyrus | R | 19 | −92 | 34 | 14.74 |
| **Cluster 3** (30 voxels) |  |  |  |  |  |
| Middle Temporal Gyrus | L | −62 | −47 | 7 | 26.21 |
| Superior Temporal Gyrus | L | −65 | −38 | 16 | 14.48 |
| **Cluster 4** (30 voxels) |  |  |  |  |  |
| Cuneus | L | −8 | −95 | 34 | 25.80 |
| Superior Occipital Gyrus | L | −17 | −89 | 43 | 25.26 |
| **Cluster 5** (24 voxels) |  |  |  |  |  |
| Superior Temporal Gyrus | R | 70 | −32 | 7 | 26.12 |
| **Cluster 6** (17 voxels) |  |  |  |  |  |
| Precentral Gyrus | R | 46 | −11 | 37 | 33.96 |
| **Cluster 7** (16 voxels) |  |  |  |  |  |
| Middle Occipital Gyrus | L | −26 | −92 | 10 | 21.60 |
| **Cluster 8** (12 voxels) |  |  |  |  |  |
| Superior Occipital Gyrus | L | −23 | −98 | 25 | 23.66 |
| **Cluster 9** (11 voxels) |  |  |  |  |  |
| Middle Temporal Gyrus | R | 52 | −71 | 10 | 16.39 |
| **Cluster 10** (10 voxels) |  |  |  |  |  |
| Hippocampus | R | 28 | −17 | −14 | 22.00 |
| **Cluster 11** (9 voxels) |  |  |  |  |  |
| Superior Parietal Lobule | R | 19 | −44 | 67 | 29.34 |
| **Cluster 12** (8 voxels) |  |  |  |  |  |
| Superior Temporal Gyrus | R | 61 | −26 | 10 | 18.09 |

*Note.* Linear mixed-effects model (AFNI 3dLME). Voxel-level threshold *p* < .002 (uncorrected); cluster-level FWE α = .05 (3dClustSim, minimum cluster size k = 8 voxels). Clusters ordered by size; up to 10 peaks per cluster, separated by ≥ 10 mm and ordered by *F*. Coordinates in MNI space (mm). Anatomical labels from the AFNI CA\_ML\_18\_MNI (Macro Labels, N27-MNI) atlas. H = hemisphere; L = left, R = right, M = midline.

**Table 2.** Univariate whole-brain analysis: main effect of stroking speed.

| Region | H | x | y | z | *F* |
|---|---|---|---|---|---|
| ***Fast > Slow*** |  |  |  |  |  |
| **Cluster 1** (163 voxels) |  |  |  |  |  |
| Supplementary Motor Area | L | −5 | 16 | 49 | 34.42 |
| Superior Medial Gyrus | L | −5 | 28 | 43 | 26.35 |
| Supplementary Motor Area | R | 4 | 25 | 58 | 23.68 |
| Superior Medial Gyrus | R | 1 | 40 | 49 | 20.86 |
| Middle Cingulate Cortex | R | 7 | 22 | 40 | 17.54 |
| **Cluster 2** (90 voxels) |  |  |  |  |  |
| Inferior Frontal Gyrus | R | 49 | 19 | 37 | 24.49 |
| Inferior Frontal Gyrus | R | 52 | 28 | 31 | 24.00 |
| Middle Frontal Gyrus | R | 37 | 19 | 46 | 22.50 |
| Middle Frontal Gyrus | R | 43 | 40 | 31 | 13.85 |
| **Cluster 3** (72 voxels) |  |  |  |  |  |
| Superior Frontal Gyrus | R | 25 | 22 | 58 | 27.47 |
| Superior Frontal Gyrus | R | 28 | 7 | 64 | 25.69 |
| Supplementary Motor Area | R | 16 | 22 | 64 | 20.29 |
| Middle Frontal Gyrus | R | 25 | 13 | 52 | 11.30 |
| **Cluster 4** (36 voxels) |  |  |  |  |  |
| Inferior Parietal Lobule | L | −47 | −50 | 46 | 19.26 |
| **Cluster 5** (32 voxels) |  |  |  |  |  |
| Angular Gyrus | R | 46 | −59 | 52 | 22.45 |
| **Cluster 6** (32 voxels) |  |  |  |  |  |
| Paracentral Lobule | R | 7 | −35 | 73 | 38.06 |
| **Cluster 7** (31 voxels) |  |  |  |  |  |
| Insula | R | 34 | −29 | 22 | 32.59 |
| **Cluster 8** (30 voxels) |  |  |  |  |  |
| Precuneus | R | 4 | −71 | 52 | 19.04 |
| **Cluster 9** (27 voxels) |  |  |  |  |  |
| Middle Frontal Gyrus | L | −41 | 4 | 52 | 21.01 |
| **Cluster 10** (27 voxels) |  |  |  |  |  |
| Middle Frontal Gyrus | R | 43 | 10 | 55 | 29.62 |
| **Cluster 11** (24 voxels) |  |  |  |  |  |
| Middle Frontal Gyrus | L | −35 | 58 | 7 | 24.73 |
| **Cluster 12** (24 voxels) |  |  |  |  |  |
| Superior Temporal Gyrus | L | −44 | −38 | 22 | 37.66 |
| **Cluster 13** (23 voxels) |  |  |  |  |  |
| Angular Gyrus | L | −41 | −65 | 46 | 22.00 |
| Inferior Parietal Lobule | L | −35 | −56 | 43 | 17.52 |
| **Cluster 14** (23 voxels) |  |  |  |  |  |
| Postcentral Gyrus | L | −56 | −11 | 49 | 24.28 |
| **Cluster 15** (21 voxels) |  |  |  |  |  |
| Superior Orbital Gyrus | R | 31 | 61 | −5 | 23.86 |
| **Cluster 16** (15 voxels) |  |  |  |  |  |
| Inferior Temporal Gyrus | R | 61 | −47 | −11 | 18.82 |
| **Cluster 17** (15 voxels) |  |  |  |  |  |
| Inferior Frontal Gyrus | L | −50 | 22 | 28 | 18.11 |
| **Cluster 18** (14 voxels) |  |  |  |  |  |
| Superior Parietal Lobule | L | −8 | −80 | 52 | 17.93 |
| **Cluster 19** (12 voxels) |  |  |  |  |  |
| Middle Frontal Gyrus | L | −47 | 31 | 37 | 21.45 |
| **Cluster 20** (12 voxels) |  |  |  |  |  |
| Superior Medial Gyrus | L | −11 | 28 | 58 | 14.44 |
| **Cluster 21** (11 voxels) |  |  |  |  |  |
| Cerebellum, Crus I | L | −32 | −71 | −26 | 19.13 |
| Cerebellum, Crus I | L | −38 | −80 | −26 | 16.48 |
| **Cluster 22** (11 voxels) |  |  |  |  |  |
| Inferior Frontal Gyrus | R | 49 | 49 | −2 | 16.77 |
| **Cluster 23** (10 voxels) |  |  |  |  |  |
| Cerebellum, Crus I | L | −23 | −68 | −32 | 25.19 |
| **Cluster 24** (9 voxels) |  |  |  |  |  |
| Cerebellum, Crus I | R | 34 | −59 | −32 | 20.05 |
| **Cluster 25** (9 voxels) |  |  |  |  |  |
| Middle Orbital Gyrus | R | 28 | 43 | −14 | 14.57 |
| **Cluster 26** (8 voxels) |  |  |  |  |  |
| Superior Temporal Gyrus | R | 64 | −29 | 13 | 17.71 |
| **Cluster 27** (8 voxels) |  |  |  |  |  |
| Middle Frontal Gyrus | R | 43 | 49 | 22 | 17.77 |

*Note.* Linear mixed-effects model (AFNI 3dLME). Voxel-level threshold *p* < .002 (uncorrected); cluster-level FWE α = .05 (3dClustSim, minimum cluster size k = 8 voxels). No clusters survived for Slow > Fast. Clusters ordered by size; up to 10 peaks per cluster, separated by ≥ 10 mm and ordered by *F*. Coordinates in MNI space (mm). Anatomical labels from the AFNI CA\_ML\_18\_MNI (Macro Labels, N27-MNI) atlas. H = hemisphere; L = left, R = right, M = midline.

### Main effect of Site

#### Palm > Arm

Palm stimulation elicited widespread increases in activity within the bilateral precentral and postcentral gyri, extending into the bilateral inferior and superior parietal lobules, supramarginal gyrus, and rolandic operculum (Figure 2, Table 1). Additional effects were observed in the supplementary motor area, middle cingulate cortex, and bilateral insula. Subcortical involvement included the bilateral thalamus and right putamen. Robust activation was also present in the bilateral cerebellum (lobules VI, VIII, Crus I/II, and vermis; confirmed by SUIT analysis, see below). Additional clusters were detected in occipito-temporal regions, including the inferior and middle occipital gyri, middle and inferior temporal gyri, and right inferior frontal gyrus.

#### Arm > Palm

Arm stimulation produced more circumscribed effects in the left postcentral and precentral gyri, bilateral occipital cortex (cuneus and superior/middle occipital gyri), and bilateral superior and middle temporal gyri (Figure 2, Table 1). Additional clusters were observed in the right hippocampus and right superior parietal lobule.

### Main effect of Speed

#### Fast > Slow

Faster stimulation was associated with greater activation in the bilateral supplementary motor area and superior medial frontal gyrus, extending into the middle cingulate cortex (Figure 2, Table 2). Widespread frontal involvement included the bilateral middle, inferior, and superior frontal gyri, as well as the right orbital cortex. Parietal effects encompassed the bilateral inferior parietal lobule, angular gyrus, superior parietal lobule, precuneus, and postcentral gyrus. Additional clusters were observed in the right insula, bilateral superior temporal gyrus, right inferior temporal gyrus, and bilateral cerebellar Crus I.

#### Slow > Fast

No significant clusters were found for this contrast.

### Main effect of Pleasantness Rating

A significant positive association with pleasantness ratings was identified in the left calcarine gyrus and left superior medial gyrus (Supplementary Table 1).

### Interactions

#### Site x speed

No significant clusters were found for this interaction.

#### Site x pleasantness rating

Significant interactions were observed in the bilateral precuneus and superior parietal lobule, extending into the right paracentral lobule (Supplementary Table 2). Additional clusters were found in bilateral occipital cortex (inferior and middle occipital gyri, cuneus, lingual gyrus), left middle temporal gyrus, right inferior temporal gyrus, and bilateral fusiform gyrus. Fronto-medial involvement included the bilateral supplementary motor area, bilateral middle cingulate cortex, and left precentral gyrus. Subcortical and cerebellar effects were observed in the right thalamus, bilateral cerebellar hemispheres (including Crus I and lobules IV–V), and the cerebellar vermis.

#### Speed x pleasantness rating

This interaction revealed clusters in the left anterior cingulate cortex, left rolandic operculum, left middle frontal gyrus, and left precentral gyrus (Supplementary Table 3).

#### Site x speed x pleasantness rating

The three-way interaction was observed in the left middle frontal gyrus, right middle temporal gyrus, and left occipital cortex (inferior and middle occipital gyri, Supplementary Table 4).

### Univariate cerebellum analysis

Thresholded maps of significant main effects from the SUIT analysis are shown in Figure 3, along with descriptive single-condition T-maps. The latter maps are presented for visualization only and were not used for additional statistical testing. Peak activations and related statistics are reported in Tables 3–4.

**Figure 3.**
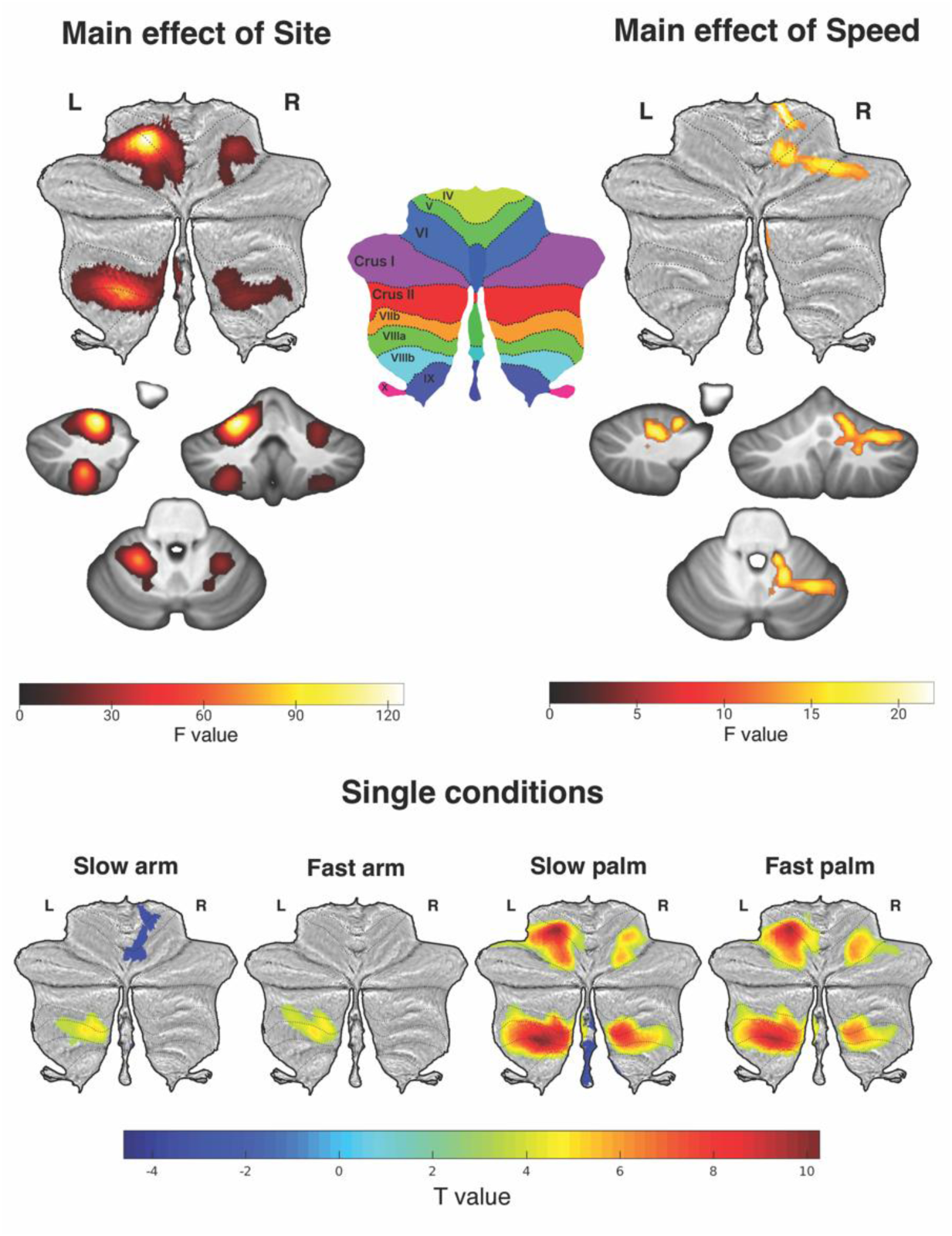
Cerebellar activations from SUIT analysis for Experiment 1. Top left: Clusters of significant cerebellar activation for the main effect of stimulation site (Palm > Arm), displayed on the SUIT flatmap (left) and on three orthogonal sections (x = -20, y = -50, z = -27) of the SUIT template in MRIcroGL. Top right: Clusters of significant cerebellar activation for the main effect of stroking velocity (Fast > Slow), displayed on the SUIT flatmap (left) and on three orthogonal sections (x = 18, y = -58, z = -28) of the SUIT template in MRIcroGL. Color bar reflects F values. Top center: SUIT flatmap showing the boundaries and nomenclature of the cerebellar lobules, for reference (adapted from (32). Bottom section: Activation maps for each of the four individual conditions (Slow arm, Fast arm, Slow palm, Fast palm) displayed on the SUIT flatmap; colour bar reflects T values, with warm colors (yellow–red) indicating positive activation relative to baseline and cool colors (blue) indicating deactivation. All results thresholded at p < .001 uncorrected at the voxel level with cluster-level family-wise error correction at p < .05.

**Table 3.** Univariate cerebellar analysis (SUIT): main effect of stimulation site.

| Region | H | x | y | z | *F* |
|---|---|---|---|---|---|
| ***Palm > Arm*** |  |  |  |  |  |
| **Cluster 1** (1,170 voxels) |  |  |  |  |  |
| Lobule V | L | −20 | −50 | −19 | 125.21 |
| Lobule VI | L | −16 | −66 | −21 | 22.76 |
| **Cluster 2** (913 voxels) |  |  |  |  |  |
| Lobule VIIIb | L | −18 | −58 | −49 | 78.64 |
| Vermis VIIIa | M | −6 | −66 | −41 | 23.43 |
| **Cluster 3** (297 voxels) |  |  |  |  |  |
| Lobule VI | R | 28 | −52 | −23 | 29.61 |
| Lobule VIIIa | R | 20 | −64 | −49 | 17.40 |
| **Cluster 4** (510 voxels) |  |  |  |  |  |
| Lobule VIIIb | R | 20 | −58 | −49 | 24.28 |
| Lobule VIIb | R | 16 | −72 | −53 | 20.22 |
| Lobule VIIIa | R | 32 | −50 | −57 | 17.63 |

*Note.* Full-factorial ANOVA (SPM12) on cerebellar data normalized to SUIT space. Voxel-level threshold *p* < .001 (uncorrected); cluster-level FWE *p* < .05. All clusters showed greater activity for palm than arm stimulation. Coordinates in SUIT space (mm), not directly comparable to MNI coordinates. Anatomical labels from the SUIT probabilistic atlas (Diedrichsen et al., 2009). H = hemisphere; L = left, R = right, M = midline.

**Table 4.**
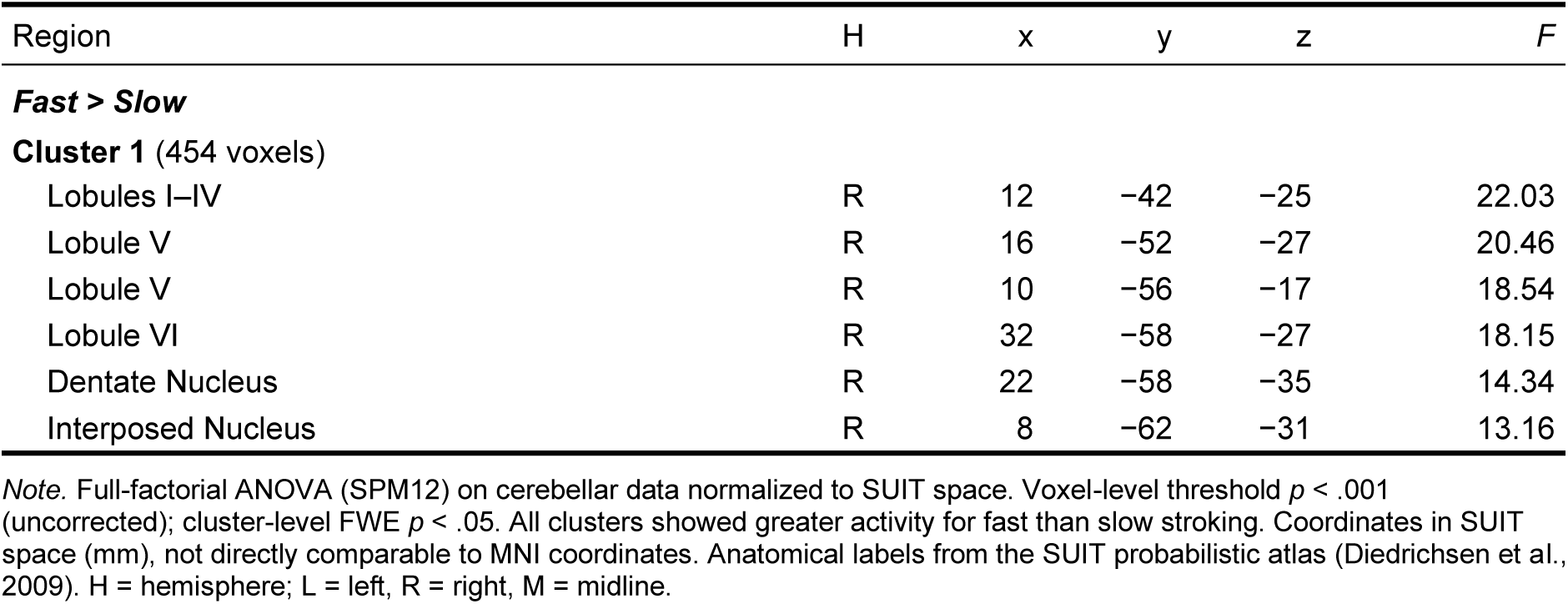
Univariate cerebellar analysis (SUIT): main effect of stroking speed.

#### Main effect of Site

##### Palm > arm

The SUIT analysis revealed robust bilateral cerebellar activations, with four clusters surviving threshold (Figure 3, Table 3). The largest cluster was in the left hemisphere, spanning Lobules V and VI, with its peak in Lobule V. A second large left-hemisphere cluster covered Lobules VIIIb, extending into Vermis VIIIa. Corresponding right-hemisphere activations were found in Lobule VI and Lobules VIIIa/b.

##### Arm > palm

No significant clusters were found for this contrast.

#### Main effect of Speed

##### Fast > slow

The SUIT analysis identified a single right-hemisphere cluster whose activity was modulated by the touch speed, spanning Lobules I, IV, V, and VI, with the peak located in Lobules I-IV. Notably, the cluster also encompassed the dentate and interposed deep cerebellar nuclei, suggesting involvement of cerebellar output pathways (Figure 3, Table 4).

##### Slow > fast

No significant clusters were found for this contrast.

##### Interactions

No significant clusters were found for the interaction between site and speed factors.

### Univariate cerebellar analysis (SUIT)

### Multivoxel Pattern Analysis

#### 4-class decoding

The four-class classifier (slow arm, fast arm, slow palm, fast palm) revealed seven significant clusters indicating that distributed patterns of activity contained information discriminating the four tactile conditions (Figure 4, top row; cluster sizes, peak MNI coordinates, and the mean decoding accuracy and standard deviation associated with each reported peak are provided in Table 5). The largest cluster encompassed a predominantly right-hemisphere frontoparietal sensorimotor network, including the precentral and postcentral gyri, supplementary motor area, superior parietal regions, supramarginal gyrus, rolandic operculum and adjacent insula, and cingulate cortex, with additional extensions into temporal regions. A second cluster covered the corresponding left-hemisphere sensorimotor and parietal regions. Peak decoding accuracy within this cluster reached approximately 56%, substantially above the 25% chance level for four-class classification, suggesting that both somatosensory and higher-order associative regions encoded condition-specific information. Four further clusters were located in the cerebellum, spanning left lobules IV-VI and Crus I, left lobule VIII, right lobule VIII, and right lobule IV-VI, indicating that cerebellar regions also contained discriminative information about the combined tactile conditions. Overall, these findings suggest that the joint representation of tactile location and stroking velocity is distributed across cortical sensorimotor networks and the cerebellum.

**Figure 4.**
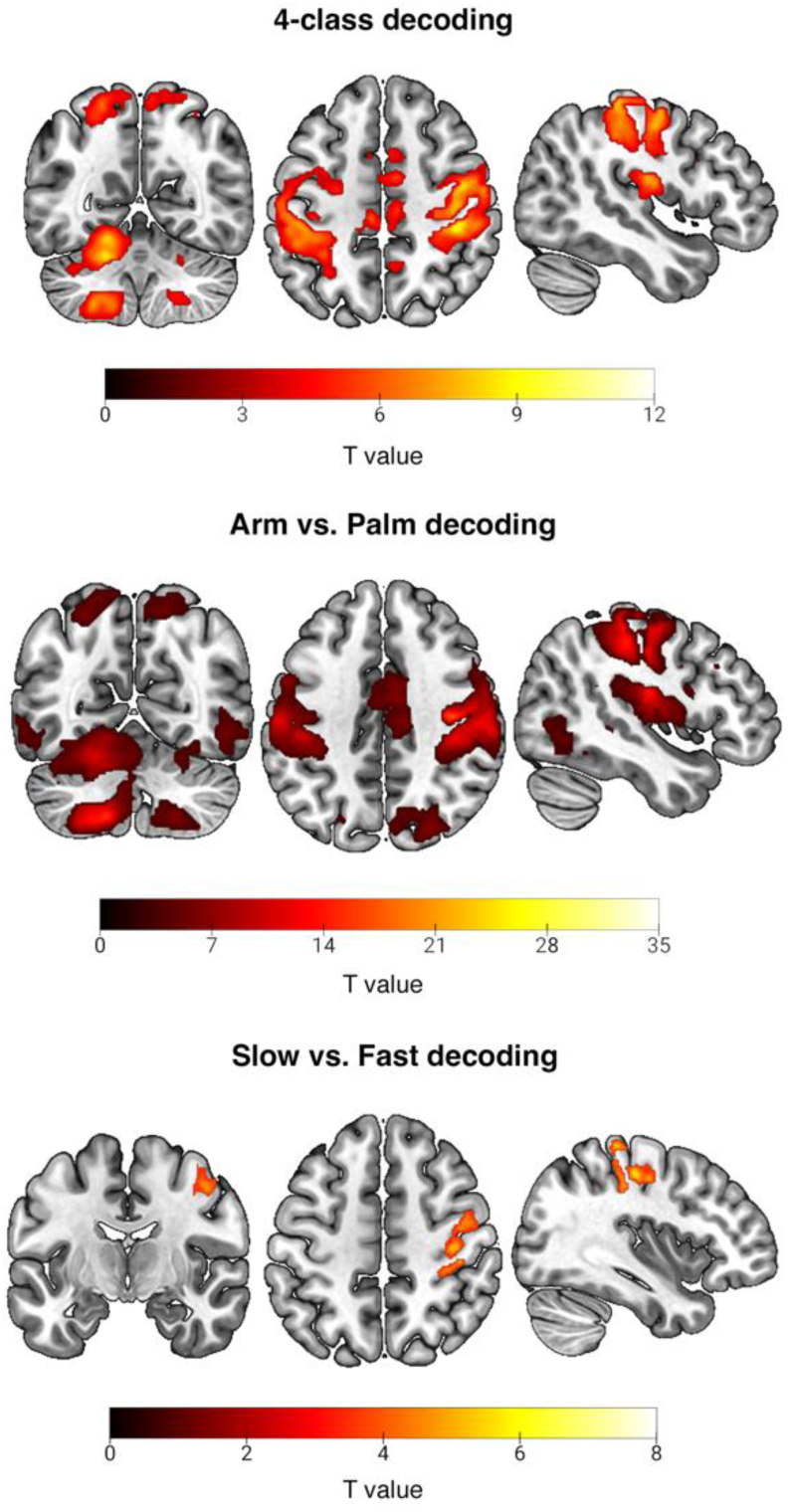
Whole-brain MVPA results for Experiment 1. Spatial maps of above-chance decoding accuracy for the four-class classifier (top row), arm vs. palm binary classifier (middle row), and slow vs. fast binary classifier (bottom row), displayed on axial, coronal, and sagittal sections of a standard MNI template (top row: x = 46, y = -58, z = 51; middle row: x = 45, y = -62, z = 40; bottom row: x =38, y = -9, z = 51). For visualization purposes, maps show the top 10% of voxels with the highest mean decoding accuracy within significant clusters. Color bars reflect T values. Group-level inference was performed using SnPM13 with 5,000 sign-flipping permutations, thresholded at p < .001 uncorrected with cluster-level family-wise error correction at p < .05. Chance levels were 25% for the four-class classifier and 50% for the binary classifiers.

**Table 5.** Multivoxel pattern analysis: four-class decoding (slow arm, fast arm, slow palm, fast palm)

| Region | H | x | y | z | *T* | Accuracy, *M* (*SD*) |
|---|---|---|---|---|---|---|
| **Cluster 1** (8,067 voxels) |  |  |  |  |  |  |
| Postcentral Gyrus | R | 40 | −30 | 48 | 9.97 | 56.1 (13.6) |
| Middle Frontal Gyrus | R | 40 | −6 | 60 | 9.77 | 48.1 (10.3) |
| Precentral Gyrus | R | 34 | −28 | 68 | 8.71 | 48.9 (11.9) |
| Rolandic Operculum | R | 44 | −14 | 18 | 8.61 | 48.8 (12.1) |
| Precentral Gyrus | R | 56 | −12 | 46 | 8.00 | 46.0 (11.4) |
| Superior Parietal Lobule | R | 26 | −48 | 70 | 7.88 | 37.4 (6.9) |
| Supplementary Motor Area | R | 6 | −8 | 68 | 6.96 | 36.6 (7.3) |
| Middle Cingulate Cortex | R | 14 | −20 | 44 | 6.62 | 37.7 (8.3) |
| Middle Cingulate Cortex | R | 12 | 4 | 44 | 6.07 | 34.3 (6.7) |
| Inferior Frontal Gyrus (pars opercularis) | R | 56 | 10 | 22 | 5.87 | 43.6 (13.8) |
| Paracentral Lobule | R | 14 | −40 | 56 | 5.46 | 34.7 (7.7) |
| Precentral Gyrus<sup>a</sup> | R | 36 | −12 | 40 | 5.27 | 34.6 (8.0) |
| Supramarginal Gyrus | R | 60 | −28 | 22 | 5.20 | 42.7 (14.8) |
| Precuneus | R | 4 | −56 | 64 | 5.19 | 33.3 (7.0) |
| Middle Cingulate Cortex | L | −12 | 2 | 42 | 4.57 | 31.0 (5.7) |
| Postcentral Gyrus | R | 64 | −8 | 28 | 4.49 | 38.2 (12.8) |
| Supplementary Motor Area | L | −6 | 8 | 66 | 4.42 | 38.9 (13.7) |
| Superior Parietal Lobule | R | 24 | −66 | 60 | 4.34 | 34.0 (9.0) |
| Rolandic Operculum | R | 40 | −34 | 20 | 3.82 | 33.0 (9.1) |
| Superior Temporal Gyrus | R | 62 | −10 | 8 | 3.80 | 33.9 (10.2) |
| Postcentral Gyrus | R | 14 | −34 | 78 | 3.69 | 33.2 (9.7) |
| Superior Frontal Gyrus | R | 24 | 2 | 70 | 3.68 | 33.3 (9.8) |
| **Cluster 2** (4,941 voxels) |  |  |  |  |  |  |
| Superior Parietal Lobule | L | −20 | −50 | 68 | 8.44 | 39.1 (7.3) |
| Inferior Parietal Lobule | L | −32 | −36 | 42 | 8.26 | 35.0 (5.3) |
| Supramarginal Gyrus | L | −58 | −24 | 42 | 7.93 | 43.6 (10.2) |
| Precentral Gyrus | L | −30 | −14 | 70 | 7.59 | 40.3 (8.8) |
| Postcentral Gyrus | L | −44 | −32 | 58 | 6.38 | 40.3 (10.5) |
| Middle Frontal Gyrus | L | −24 | −12 | 50 | 5.38 | 31.0 (4.9) |
| Precentral Gyrus | L | −54 | −2 | 32 | 5.33 | 36.8 (9.7) |
| Rolandic Operculum | L | −46 | −20 | 16 | 5.16 | 36.5 (9.8) |
| Precentral Gyrus | L | −46 | −6 | 56 | 4.93 | 31.4 (5.6) |
| Superior Temporal Gyrus | L | −60 | −36 | 18 | 4.75 | 38.7 (12.6) |
| Superior Parietal Lobule | L | −28 | −56 | 50 | 4.29 | 35.6 (10.8) |
| Superior Frontal Gyrus | L | −16 | 2 | 68 | 4.06 | 38.3 (14.2) |
| Paracentral Lobule | L | −10 | −16 | 76 | 3.90 | 32.4 (8.3) |
| Precuneus | L | −2 | −54 | 60 | 3.72 | 33.8 (10.3) |
| **Cluster 3** (1,458 voxels) |  |  |  |  |  |  |
| Cerebellum, lobule IV–V | L | −18 | −52 | −16 | 10.58 | 46.7 (8.9) |
| Cerebellum, lobule VI | L | −34 | −52 | −28 | 5.19 | 40.6 (13.1) |
| Cerebellum, lobule VI | L | −4 | −70 | −14 | 4.50 | 36.3 (11.0) |
| Cerebellum, Crus I | L | −20 | −76 | −28 | 4.10 | 35.1 (10.8) |
| **Cluster 4** (706 voxels) |  |  |  |  |  |  |
| Cerebellum, lobule VIII | L | −20 | −54 | −50 | 7.69 | 44.1 (10.8) |
| **Cluster 5** (366 voxels) |  |  |  |  |  |  |
| Cerebellum, lobule VIII | R | 12 | −66 | −46 | 6.07 | 36.3 (8.1) |
| Cerebellum, lobule VIII | R | 30 | −54 | −52 | 3.63 | 37.5 (15.1) |
| **Cluster 6** (217 voxels) |  |  |  |  |  |  |
| Paracentral Lobule | L | −8 | −26 | 50 | 8.24 | 32.2 (3.8) |
| **Cluster 7** (158 voxels) |  |  |  |  |  |  |
| Cerebellum, lobule IV–V | R | 22 | −46 | −28 | 5.84 | 33.4 (6.3) |
| Cerebellum, lobule VI | R | 20 | −66 | −26 | 3.64 | 35.3 (12.4) |

*Note.* Searchlight MVPA (linear SVM, radius = 3 voxels), leave-one-run-out cross-validation; group-level inference with SnPM13 (one-sample *t*-test, 5,000 permutations); cluster-forming threshold *T* = 3.61 (*p* < .001, df = 18), cluster-level FWE *p* < .05. Clusters ordered by size; peaks separated by ≥ 20 mm and ordered by *T*. Coordinates in MNI space (mm). Anatomical labels from the AFNI CA\_ML\_18\_MNI (Macro Labels, N27-MNI) atlas. Accuracy = mean (*SD*) decoding accuracy (%) across participants at the peak voxel; chance = 25%. H = hemisphere; L = left, R = right, M = midline. <sup>a</sup>Peak outside a labelled voxel; nearest label within 5 mm reported.

To characterize which conditions drove four-class classification, we examined confusion matrices at the local maxima (**Figure 5**; Supplementary Table 5). At the strongest peaks, each of the four conditions was classified above chance, with no single condition dominating (right postcentral gyrus: 52–64%; chance = 25%). Misclassifications, however, occurred almost exclusively between the two speeds at the same stimulation site. Accordingly, site was identified in 81–90% of cases at right SI/MI peaks, compared with 70–73% at left SI/MI peaks, whereas speed within the correct site was distinguished less reliably (56–63% in right SI/MI). A similar pattern was observed at the right rolandic operculum (site: 84%; speed within site: 58%), while cerebellar peaks showed an even stronger dominance of site (82–85%), with speed within site close to chance (54–55%).

**Figure 5.**
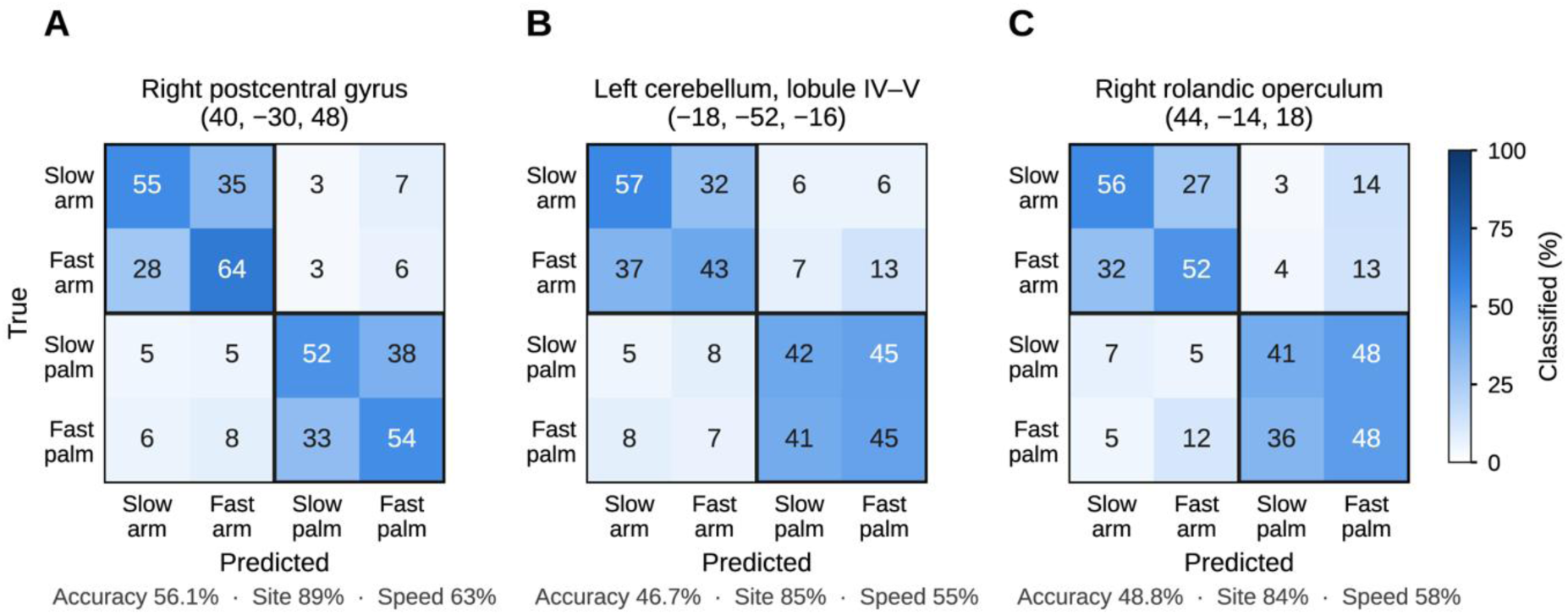
Confusion matrices for four-class decoding in Experiment 1. Group-mean confusion matrices at the peak voxels of the right postcentral gyrus (A), left cerebellar lobule IV–V (B) and right rolandic operculum (C). Rows indicate the true condition and columns the predicted condition; values are the percentage of test samples of each true condition assigned to each predicted condition (chance = 25%). Values are rounded to the nearest integer, so row sums may deviate slightly from 100%. Outlined squares mark conditions sharing the same stimulation site. Below each matrix: overall four-class accuracy; site accuracy, i.e. the percentage of samples assigned to a condition with the correct site regardless of speed (chance = 50%); and speed accuracy within site, i.e. the percentage of correctly sited samples also assigned the correct speed (chance = 50%). Values are descriptive, as peaks were selected from the same data. Coordinates in MNI space (mm).

#### Arm vs. palm decoding

Decoding tactile stimulation site (arm vs. palm, collapsed across velocity) yielded the most spatially extensive MVPA result, with six clusters spanning bilateral sensorimotor, parietal, frontal, temporal, insular, and cerebellar regions (Figure 4, middle row; cluster sizes, peak MNI coordinates, and the mean decoding accuracy and standard deviation associated with each reported peak are provided in Supplementary Table 6). The strongest decoding peaks were observed in the right postcentral gyrus, right rolandic operculum, right superior frontal gyrus, and left cerebellum (lobules IV–V and VIII), with peak classification accuracy exceeding 90%, indicating highly robust discrimination between arm and palm stimulation. Additional informative patterns were identified in bilateral postcentral and parietal cortex, left supramarginal gyrus, bilateral insula and rolandic operculum, cingulate cortex, occipital regions, and extensive cerebellar territories bilaterally. The widespread nature of this effect suggests that body-site information was strongly represented across both canonical somatosensory cortices and broader multimodal networks, consistent with the substantial anatomical and perceptual differences between arm and palm stimulation.

At the strongest peaks, arm and palm stimulation were classified equally well (e.g., right precentral gyrus: 95.7% vs. 95.9%), whereas at weaker locations arm was correctly classified more often than palm (all significant voxels: 70.6% vs. 64.0%; Supplementary Table 6).

#### Slow vs. fast decoding

Decoding stroking velocity (slow vs. fast, collapsed across stimulation site) produced a more focal pattern of significant results relative to site decoding (Figure 4, bottom row; cluster sizes, peak MNI coordinates, and the mean decoding accuracy and standard deviation associated with each reported peak are provided in Supplementary Table 7). Four significant clusters were found, centered in the right postcentral and precentral gyri, left supramarginal gyrus, and left superior parietal lobule, indicating that velocity-related information was represented within somatosensory and higher-order tactile processing regions. An additional cluster was observed in the supplementary motor area. Peak decoding accuracies ranged from approximately 57–65%, above the 50% chance level, suggesting reliable but less robust decoding than observed for stimulation site. Slow and fast stroking were classified equally well (all significant voxels: 59.8% each; Supplementary Table 7). Together, these findings indicate that tactile velocity is represented in a more spatially circumscribed network than body site, with strongest effects concentrated in somatosensory-parietal regions.

### Experiment 2

#### Pleasantness ratings

Average pleasantness ratings calculated for each condition for each participant entered a Repeated-Measure ANOVA on SPSS 30 (Figure 6). Partner touch was rated as more pleasant than stranger touch, F(1,34) = 30.03, *p* < 0.001. There was also a main effect of site, with higher ratings for arm than palm, F(1,34) = 11.070, *p* = 0.003. A significant three-way interaction emerged, F(1,34) = 4.73, *p* = 0.037. This interaction reflected that, among participants who received stranger touch first, stranger touch on the palm was rated significantly less pleasant than stranger touch on the arm, t(16), *p* = 0.007.

**Figure 6.**
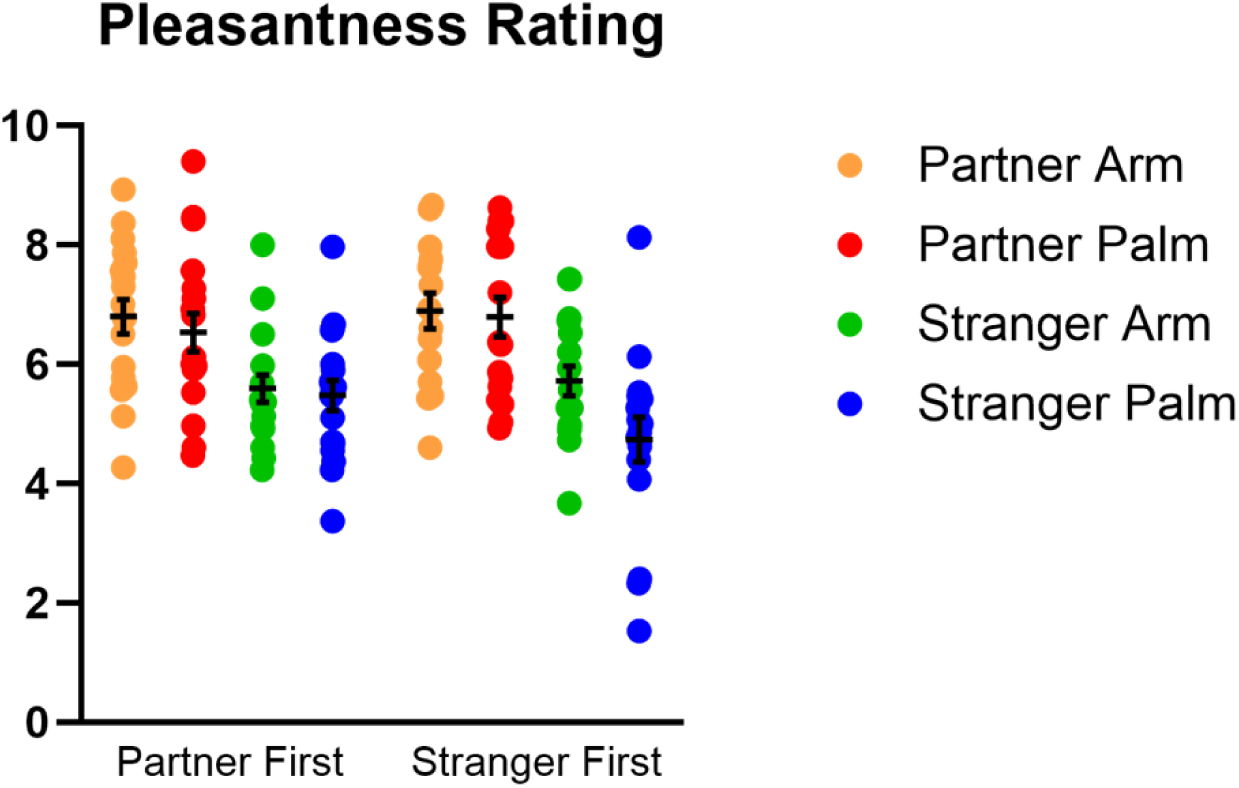
Pleasantness ratings for Experiment 2. Each circle represents the mean pleasantness rating for one participant per condition. Black lines represent the group mean and standard error of the mean (SEM).

#### Univariate whole-brain analysis

Based on 3dClustSim simulations, a minimum cluster size of 10 voxels was required for a cluster to be considered significant at α = .05 FWE. Peak activations and related statistics are reported in Tables 6–7, and thresholded maps of significant main effects are reported in Figure 7.

**Figure 7.**
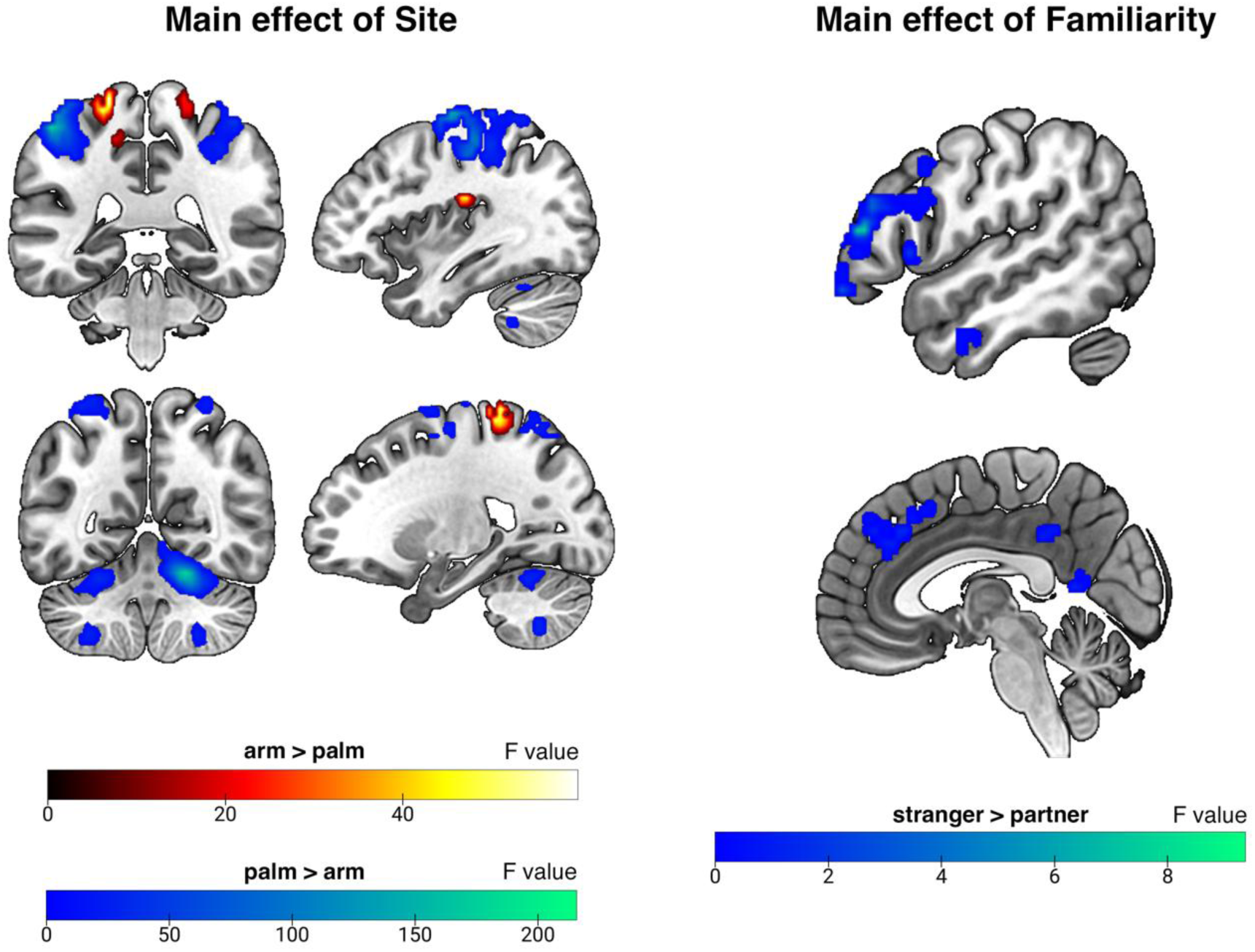
Univariate whole-brain results for Experiment 2. Clusters of significant activation for the main effect of stimulation site (left) and main effect of familiarity (right), displayed on coronal and sagittal sections of a standard MNI template. For the main effect of site, warm colors (red–yellow) indicate greater activation for arm > palm and cool colors (blue–green) indicate greater activation for palm > arm. Top slices: y = -38, x = -37; bottom slices: y = -56, x = -23. For the main effect of familiarity, cool colors (blue–green) indicate greater activation for stranger > partner. Color bars reflect F values. Top slice: x = -53; bottom slice: x = 3. All results thresholded at p < .002 uncorrected at the voxel level with cluster-level family-wise error correction at p < .05.

**Table 6.** Univariate whole-brain analysis: main effect of stimulation site.

| Region | H | x | y | z | *F* |
|---|---|---|---|---|---|
| ***Palm > Arm*** |  |  |  |  |  |
| **Cluster 1** (841 voxels) |  |  |  |  |  |
| Postcentral Gyrus | L | −50 | −32 | 55 | 232.15 |
| Postcentral Gyrus | L | −47 | −20 | 61 | 201.35 |
| Precentral Gyrus | L | −44 | −8 | 64 | 70.17 |
| Superior Parietal Lobule | L | −35 | −56 | 67 | 34.82 |
| Superior Parietal Lobule | L | −23 | −65 | 61 | 22.11 |
| Superior Frontal Gyrus | L | −26 | −2 | 73 | 20.95 |
| **Cluster 2** (411 voxels) |  |  |  |  |  |
| Postcentral Gyrus | R | 49 | −29 | 52 | 145.08 |
| Postcentral Gyrus | R | 58 | −17 | 49 | 104.72 |
| Superior Parietal Lobule | R | 34 | −50 | 67 | 29.40 |
| Superior Parietal Lobule | R | 40 | −44 | 58 | 23.89 |
| Rolandic Operculum | R | 49 | −20 | 16 | 22.26 |
| Supramarginal Gyrus | R | 58 | −20 | 22 | 18.36 |
| **Cluster 3** (393 voxels) |  |  |  |  |  |
| Cerebellum, lobule VI | R | 19 | −56 | −20 | 198.39 |
| Cerebellar vermis, lobule VI | M | 4 | −68 | −17 | 56.95 |
| Cerebellum, lobule VI | R | 13 | −62 | −11 | 53.86 |
| Cerebellum, lobule VI | R | 19 | −74 | −20 | 14.24 |
| **Cluster 4** (194 voxels) |  |  |  |  |  |
| Supplementary Motor Area | L | −2 | −2 | 52 | 47.79 |
| Supplementary Motor Area | R | 7 | 7 | 46 | 23.54 |
| Middle Cingulate Cortex | L | −11 | −23 | 49 | 19.72 |
| **Cluster 5** (187 voxels) |  |  |  |  |  |
| Cerebellum, lobule VIII | R | 19 | −65 | −50 | 104.83 |
| Cerebellar vermis, lobule VIII | M | 4 | −74 | −35 | 55.84 |
| **Cluster 6** (172 voxels) |  |  |  |  |  |
| Superior Frontal Gyrus | R | 34 | −11 | 67 | 84.75 |
| Supplementary Motor Area | R | 16 | 10 | 67 | 19.41 |
| Supplementary Motor Area | R | 13 | 19 | 61 | 17.24 |
| **Cluster 7** (70 voxels) |  |  |  |  |  |
| Cerebellum, lobule VI | L | −26 | −59 | −23 | 43.41 |
| Cerebellum, Crus I | L | −38 | −59 | −29 | 14.94 |
| **Cluster 8** (57 voxels) |  |  |  |  |  |
| Cerebellum, lobule VIII | L | −26 | −62 | −50 | 40.02 |
| Cerebellum, lobule VIII | L | −35 | −50 | −50 | 16.13 |
| **Cluster 9** (35 voxels) |  |  |  |  |  |
| Postcentral Gyrus | L | −53 | −20 | 16 | 26.80 |
| **Cluster 10** (27 voxels) |  |  |  |  |  |
| Thalamus | L | −20 | −23 | 4 | 43.74 |
| **Cluster 11** (23 voxels) |  |  |  |  |  |
| Inferior Occipital Gyrus | L | −56 | −74 | −5 | 33.86 |
| **Cluster 12** (20 voxels) |  |  |  |  |  |
| Superior Frontal Gyrus | L | −14 | −8 | 73 | 32.46 |
| **Cluster 13** (12 voxels) |  |  |  |  |  |
| Middle Frontal Gyrus | R | 31 | 55 | 19 | 24.16 |
| ***Arm > Palm*** |  |  |  |  |  |
| **Cluster 1** (52 voxels) |  |  |  |  |  |
| Postcentral Gyrus | L | −20 | −38 | 73 | 79.40 |
| **Cluster 2** (43 voxels) |  |  |  |  |  |
| Precuneus | L | −17 | −41 | 55 | 26.40 |
| Precuneus | L | −5 | −47 | 58 | 18.44 |
| **Cluster 3** (20 voxels) |  |  |  |  |  |
| Postcentral Gyrus | R | 19 | −38 | 73 | 24.48 |
| **Cluster 4** (17 voxels) |  |  |  |  |  |
| Superior Temporal Gyrus | R | 58 | −41 | 13 | 15.11 |
| **Cluster 5** (14 voxels) |  |  |  |  |  |
| Insula | L | −38 | −23 | 22 | 50.03 |
| **Cluster 6** (12 voxels) |  |  |  |  |  |
| Middle Temporal Gyrus | R | 43 | −71 | 22 | 14.04 |

*Note.* Linear mixed-effects model (AFNI 3dLME). Voxel-level threshold *p* < .002 (uncorrected); cluster-level FWE α = .05 (3dClustSim, minimum cluster size k = 10 voxels). Clusters ordered by size; up to 10 peaks per cluster, separated by ≥ 10 mm and ordered by *F*. Coordinates in MNI space (mm). Anatomical labels from the AFNI CA\_ML\_18\_MNI (Macro Labels, N27-MNI) atlas. H = hemisphere; L = left, R = right, M = midline.

**Table 7.**
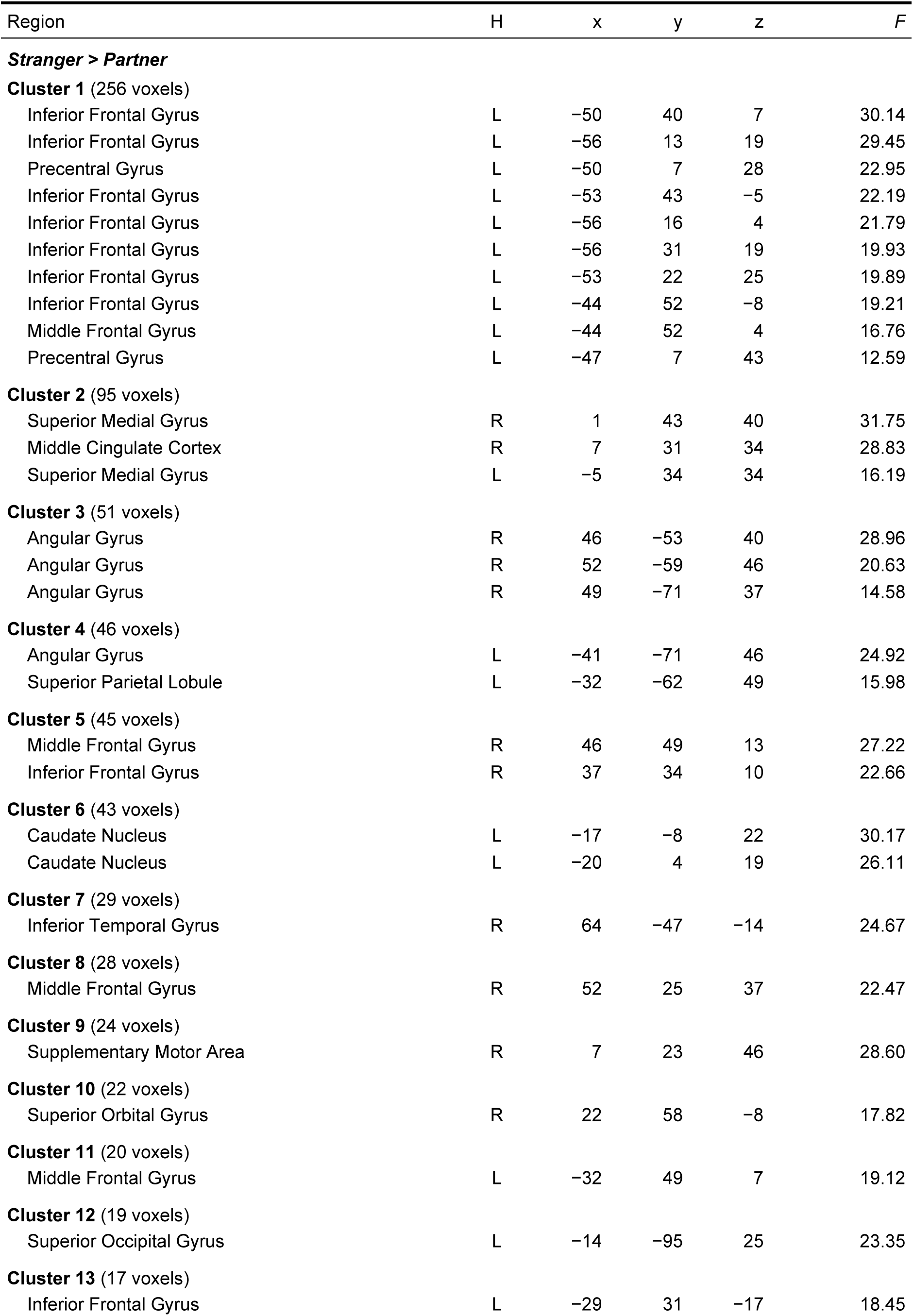
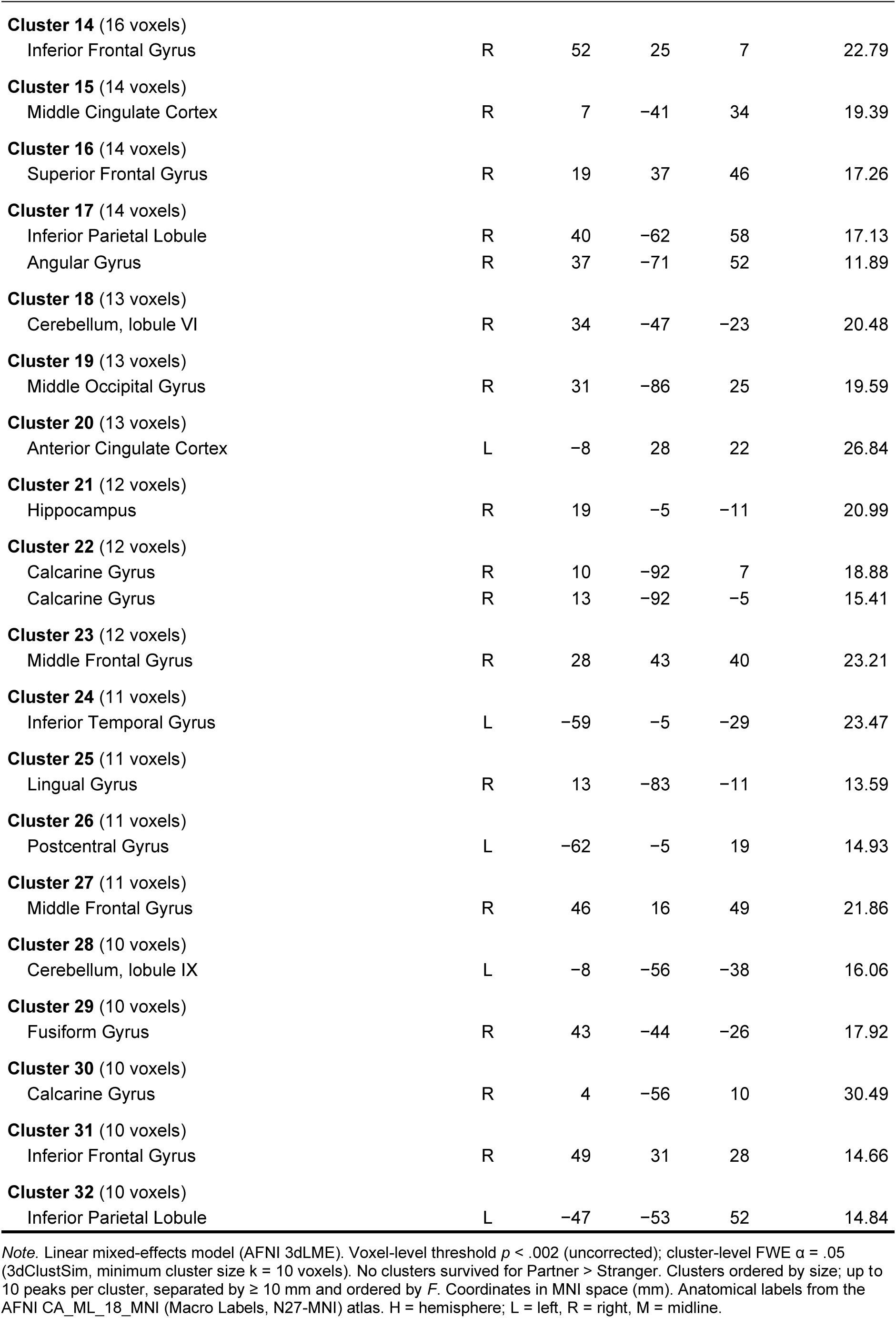
Univariate whole-brain analysis: main effect of familiarity.

#### Main effect of Site

##### Palm > arm

The largest cluster was in the left postcentral and precentral gyri, extending into the left superior parietal lobule (Figure 7, Table 6). A second cluster covered the right postcentral gyrus and superior parietal lobule, extending into the right Rolandic operculum. Cerebellar activations were found in right Lobule VI and Vermis 6, right Lobule VIII and Vermis 8, left Lobule VI extending into Crus I, and left Lobule VIII. Additional clusters were identified in the bilateral supplementary motor area and middle cingulate gyrus, right superior frontal gyrus and supplementary motor area, left postcentral gyrus, left thalamus, left inferior occipital gyrus, left superior frontal gyrus, and right middle frontal gyrus.

##### Arm > palm

Smaller clusters were found in the left postcentral gyrus, left precuneus, right postcentral gyrus, right superior temporal gyrus, left insula, and right middle temporal gyrus (Figure 7, Table 6).

#### Main effect of Familiarity

##### Stranger > partner

32 clusters survived correction (Figure 7, Table 7). The largest cluster was located in the left inferior frontal gyrus, extending into the left precentral gyrus. A second cluster covered the right superior medial gyrus and middle cingulate gyrus, extending into the left superior medial gyrus. Further clusters were identified in the right angular gyrus, left angular gyrus extending into the left superior parietal lobule, right middle and inferior frontal gyrus, and left caudate nucleus. Additional activations were found in the right inferior temporal gyrus, right middle frontal gyrus, right supplementary motor area, right superior orbital gyrus, left middle frontal gyrus, left superior occipital gyrus, left inferior frontal gyrus, right inferior frontal gyrus, right middle cingulate gyrus, right superior frontal gyrus, right inferior parietal lobule, right cerebellum Lobule VI, right middle occipital gyrus, left anterior cingulate gyrus, right hippocampus, right calcarine gyrus, left inferior temporal gyrus, right lingual gyrus, left postcentral gyrus, left cerebellum Lobule IX, right fusiform gyrus, and left inferior parietal lobule.

##### Partner > stranger

No significant clusters were found for this contrast.

#### Interaction Effects

##### Familiarity x pleasantness rating

A single cluster survived thresholding for the familiarity × rating interaction, located in the right precuneus (Supplementary Table 8).

No main effect of the pleasantness rating nor other interactions were observed.

#### Univariate cerebellum analysis

The thresholded map of the only significant effect (main effect of Site) from the SUIT analysis is shown in Figure 8. Peak activations and related statistics are reported in Table 8. No significant clusters were found for the main effect of Familiarity, nor for the interaction.

**Figure 8.**
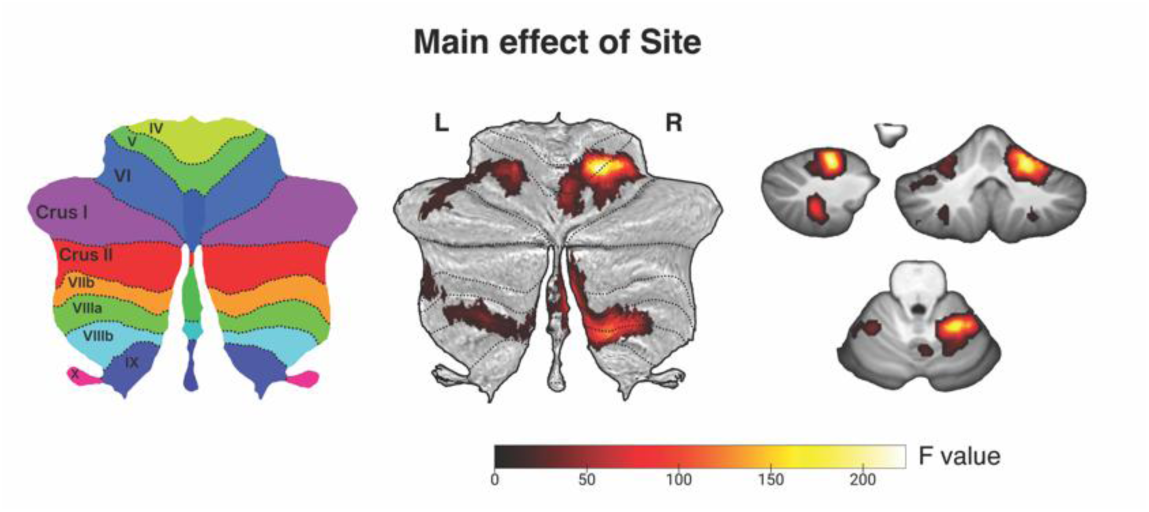
Cerebellar activations from SUIT analysis for Experiment 2. Left: SUIT flatmap showing the boundaries and nomenclature of the cerebellar lobules, for reference (adapted from (32). Center and right: Clusters of significant cerebellar activation for the main effect of stimulation Site (Palm > Arm), displayed on the SUIT flatmap (left) and on three orthogonal sections (x = 20, y = -51, z = -23) of the SUIT template in MRIcroGL (right); color bar reflects F values. Results thresholded at p < .001 uncorrected at the voxel level with cluster-level family-wise error correction at p < .05.

**Table 8.** Univariate cerebellar analysis (SUIT): main effect of stimulation site.

| Region | H | x | y | z | *F* |
|---|---|---|---|---|---|
| ***Palm > Arm*** |  |  |  |  |  |
| **Cluster 1** (877 voxels) |  |  |  |  |  |
| Lobule VI | R | 20 | −52 | −19 | 223.18 |
| Lobule VI | R | 30 | −50 | −21 | 158.60 |
| Lobule VI | R | 26 | −62 | −19 | 69.25 |
| Lobule V | R | 6 | −62 | −13 | 54.94 |
| Lobule V | R | 4 | −64 | −19 | 50.87 |
| Lobule V | R | 10 | −58 | −7 | 35.29 |
| **Cluster 2** (640 voxels) |  |  |  |  |  |
| Lobule VIIIb | R | 16 | −60 | −45 | 122.89 |
| Lobule VIIIa | R | 24 | −58 | −49 | 83.48 |
| Lobule VIIb | R | 8 | −68 | −37 | 69.77 |
| Lobule VIIIa | L | −22 | −58 | −49 | 40.05 |
| Lobule VIIIb | L | −14 | −60 | −47 | 27.80 |
| Lobule IX | R | 6 | −62 | −51 | 24.53 |
| Lobule VIIIa | L | −26 | −52 | −47 | 23.53 |
| Vermis VIIIb | M | 4 | −64 | −47 | 23.47 |
| Lobule VIIIa | L | −8 | −66 | −45 | 21.30 |
| Lobule VIIIa | L | −28 | −48 | −49 | 20.09 |
| **Cluster 3** (224 voxels) |  |  |  |  |  |
| Lobule VI | L | −24 | −54 | −17 | 73.01 |
| Lobule VI | L | −26 | −54 | −21 | 47.21 |
| Lobule VI | L | −24 | −50 | −25 | 40.89 |
| Crus I | L | −42 | −54 | −31 | 23.26 |
| Lobule VI | L | −32 | −50 | −29 | 18.86 |
| Lobule VI | L | −28 | −46 | −29 | 18.56 |
| Lobule VI | L | −34 | −50 | −23 | 16.40 |
| Lobule VI | L | −32 | −46 | −25 | 14.26 |
| Crus I | L | −42 | −62 | −29 | 12.98 |
| **Cluster 4** (32 voxels) |  |  |  |  |  |
| Crus II | L | −40 | −44 | −43 | 22.87 |
| Lobule VIIb | L | −36 | −48 | −49 | 13.89 |
| Lobule VIIb | L | −40 | −50 | −53 | 13.85 |

*Note.* Full-factorial ANOVA (SPM12) on cerebellar data normalized to SUIT space. Voxel-level threshold *p* < .001 (uncorrected); cluster-level FWE *p* < .05. All clusters showed greater activity for palm than arm stimulation. Coordinates in SUIT space (mm), not directly comparable to MNI coordinates. Anatomical labels from the SUIT probabilistic atlas (Diedrichsen et al., 2009). H = hemisphere; L = left, R = right, M = midline.

#### Main effect of Site

##### Palm > arm

The SUIT analysis identified four clusters surviving threshold for the main this contrast (Figure 8, Table 8). The largest cluster was in the right hemisphere spanning Lobules V and VI, with its peak in Lobule VI. A second large cluster covered right Lobules VIIIa, VIIIb, and VIIb, extending bilaterally into left Lobules VIIIa and VIIIb, Lobule IX, and Vermis VIIIb. A third cluster was found in the left Lobule VI extending into Crus I. A fourth smaller cluster (32 voxels) was in the left Crus II and Lobule VIIb.

##### Arm > palm

No significant clusters were found for this contrast.

#### Multivoxel Pattern Analysis

##### Arm vs. palm decoding

Multivariate pattern analysis for site decoding (arm vs. palm) yielded nine significant clusters (Figure 9; cluster sizes, peak MNI coordinates, and the mean decoding accuracy and standard deviation associated with each reported peak are provided in Table 9). The largest cluster was located in the left postcentral and precentral gyri, extending into the rolandic operculum, insula, supramarginal gyrus, superior and inferior parietal regions, and supplementary motor area, with peak decoding accuracy reaching approximately 87%, well above the 50% chance level. A second cluster covered the right postcentral and precentral gyri. Cerebellar clusters were found in the right anterior cerebellum (lobules IV–V, extending into the vermis), right lobule VIII, and left lobules IV–V, with peak accuracies of approximately 79–82% in the right cerebellum. Smaller clusters were observed in the right rolandic operculum and adjacent insula and in bilateral temporal and occipital regions. Confusion matrices showed comparable accuracy for arm and palm stimulation (all significant voxels: 65.4% vs. 66.3%; left postcentral peak: 89.6% vs. 85.3%; Supplementary Table 9). Because the classifier was trained on data from one social context and tested on the other, these results indicate that site-related patterns generalized across partner and stranger touch.

**Figure 9.**
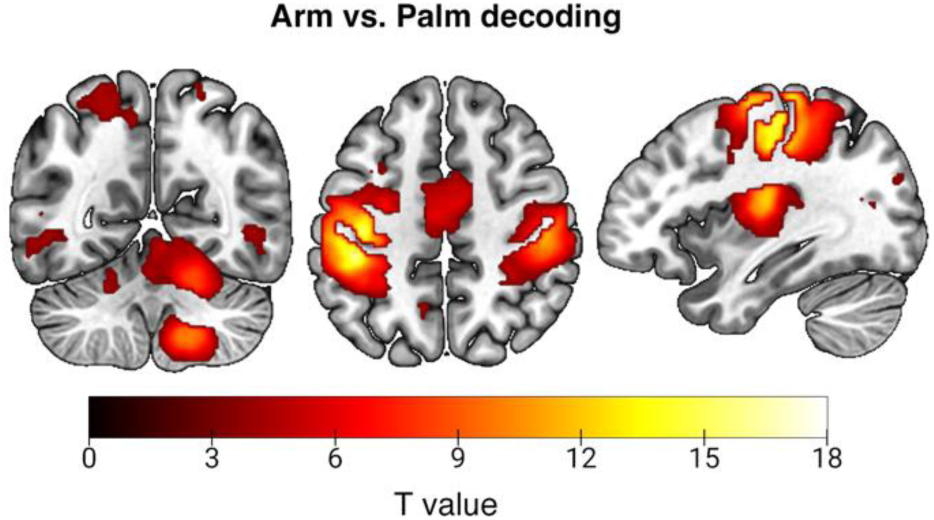
Whole-brain MVPA results for Experiment 2. Spatial maps of above-chance decoding accuracy for the arm vs. palm binary displayed on axial, coronal, and sagittal sections of a standard MNI template (x = -36, y = -58, z = 50). The color bar reflects the T score. Group-level inference was performed using SnPM13 with 5,000 sign-flipping permutations, thresholded at p < .001 uncorrected with cluster-level family-wise error correction at p < .05. Chance level was 50%.

**Table 9.** Multivoxel pattern analysis: site decoding (arm vs. palm)

| Region | H | x | y | z | *T* | Accuracy, *M* (*SD*) |
|---|---|---|---|---|---|---|
| **Cluster 1** (9,032 voxels) |  |  |  |  |  |  |
| Postcentral Gyrus | L | −42 | −32 | 48 | 16.66 | 87.5 (13.3) |
| Rolandic Operculum | L | −40 | −16 | 18 | 13.30 | 85.5 (15.8) |
| Postcentral Gyrus | L | −38 | −32 | 68 | 12.75 | 76.1 (12.1) |
| Precentral Gyrus | L | −30 | −12 | 60 | 12.62 | 75.5 (12.0) |
| Postcentral Gyrus | L | −46 | −12 | 48 | 9.96 | 78.0 (16.6) |
| Supramarginal Gyrus | L | −58 | −24 | 36 | 8.04 | 72.2 (16.3) |
| Postcentral Gyrus | L | −24 | −44 | 60 | 7.71 | 70.3 (15.6) |
| Supplementary Motor Area | L | −4 | −10 | 54 | 6.54 | 71.6 (19.5) |
| Superior Temporal Gyrus | L | −44 | −36 | 10 | 4.74 | 54.5 (5.6) |
| Precuneus | L | −10 | −58 | 52 | 4.64 | 60.7 (13.6) |
| Superior Temporal Gyrus | L | −46 | −10 | −2 | 4.60 | 59.3 (11.9) |
| Inferior Parietal Lobule<sup>a</sup> | L | −28 | −44 | 40 | 4.60 | 60.4 (13.4) |
| Precentral Gyrus | L | −40 | 0 | 32 | 4.49 | 59.1 (11.9) |
| Superior Frontal Gyrus | L | −16 | −8 | 74 | 4.38 | 59.2 (12.4) |
| Middle Frontal Gyrus | L | −34 | 6 | 52 | 4.18 | 58.8 (12.4) |
| Precentral Gyrus | L | −58 | 10 | 28 | 4.02 | 57.8 (11.4) |
| Postcentral Gyrus | L | −62 | −16 | 18 | 3.91 | 61.2 (17.0) |
| Supplementary Motor Area | R | 6 | 8 | 52 | 3.59 | 60.3 (17.0) |
| Middle Cingulate Cortex<sup>a</sup> | L | −14 | −18 | 38 | 3.47 | 55.5 (9.4) |
| **Cluster 2** (3,353 voxels) |  |  |  |  |  |  |
| Postcentral Gyrus | R | 48 | −22 | 46 | 12.41 | 80.8 (14.7) |
| Precentral Gyrus | R | 38 | −12 | 68 | 6.94 | 64.5 (12.3) |
| Postcentral Gyrus | R | 28 | −44 | 64 | 6.21 | 67.2 (16.4) |
| Postcentral Gyrus | R | 34 | −34 | 38 | 5.29 | 60.5 (11.8) |
| Postcentral Gyrus | R | 44 | −32 | 64 | 4.74 | 60.4 (13.0) |
| Postcentral Gyrus | R | 60 | −8 | 38 | 4.14 | 61.5 (16.5) |
| Precentral Gyrus | R | 22 | −14 | 56 | 4.11 | 55.7 (8.2) |
| **Cluster 3** (1,735 voxels) |  |  |  |  |  |  |
| Cerebellum, lobule IV–V | R | 16 | −52 | −24 | 12.48 | 79.0 (13.7) |
| Cerebellar vermis, lobule IV–V | M | 2 | −56 | −10 | 5.01 | 63.9 (16.4) |
| Cerebellum, lobule IV–V | R | 30 | −38 | −28 | 4.12 | 61.6 (16.7) |
| **Cluster 4** (945 voxels) |  |  |  |  |  |  |
| Cerebellum, lobule VIII | R | 16 | −58 | −50 | 10.03 | 81.7 (18.7) |
| **Cluster 5** (468 voxels) |  |  |  |  |  |  |
| Middle Temporal Gyrus | L | −48 | −60 | −2 | 4.86 | 59.9 (12.0) |
| Middle Occipital Gyrus | L | −40 | −74 | 10 | 4.31 | 59.9 (13.5) |
| **Cluster 6** (412 voxels) |  |  |  |  |  |  |
| Cerebellum, lobule IV–V | L | −22 | −50 | −18 | 6.27 | 66.4 (15.5) |
| **Cluster 7** (279 voxels) |  |  |  |  |  |  |
| Rolandic Operculum | R | 46 | −14 | 16 | 5.54 | 68.0 (19.2) |
| **Cluster 8** (269 voxels) |  |  |  |  |  |  |
| Middle Temporal Gyrus | R | 58 | −52 | 4 | 4.68 | 62.6 (16.0) |
| Middle Temporal Gyrus | R | 44 | −68 | 6 | 4.32 | 58.3 (11.3) |
| **Cluster 9** (210 voxels) |  |  |  |  |  |  |
| Superior Occipital Gyrus | L | −22 | −74 | 30 | 4.50 | 56.7 (8.9) |
| Middle Occipital Gyrus | L | −38 | −86 | 26 | 3.49 | 57.8 (13.3) |

*Note.* Searchlight MVPA (linear SVM, radius = 3 voxels), leave-one-run-out cross-validation across social contexts (trained on one toucher, tested on the other); group-level inference with SnPM13 (one-sample *t*-test, 5,000 permutations); cluster-forming threshold *T* = 3.37 (*p* < .001, df = 34), cluster-level FWE *p* < .05. Clusters ordered by size; peaks separated by ≥ 20 mm and ordered by *T*. Coordinates in MNI space (mm). Anatomical labels from the AFNI CA\_ML\_18\_MNI (Macro Labels, N27-MNI) atlas. Accuracy = mean (*SD*) decoding accuracy (%) across participants at the peak voxel; chance = 50%. H = hemisphere; L = left, R = right, M = midline. <sup>a</sup>Peak outside a labelled voxel; nearest label within 5 mm reported.

## Discussion

When the factors of site (stroking on arm vs palm) and speed (slower vs faster stroking) were included in the same statistical model in Experiment 1, PI/PO and SI did not show the clear tactile feature selectivity observed in previous studies that investigated these factors independently. Instead, both PI/PO and SI/MI were engaged predominantly by palm stimulation, yet responding in varying degrees to each of the four conditions. In Experiment 2, which did not include a speed manipulation, PI/PO and SI/MI showed main effects of site (arm > palm for PI/PO, palm > arm for SI/MI), consistent with previous results.

MVPA classification revealed that SI/MI showed distinct activity patterns that discriminated among slower arm, faster arm, slower palm, and faster palm stroking conditions (Experiment 1), as well as between arm and palm stroking (Experiment 2). Lobules V/VI and VII/VIII of the cerebellum showed generally greater activation for palm than for arm touch in both experiments, with activation comparable to that of SI/MI, showing least activation for arm and most for palm stroking. Clusters here also discriminated accurately between arm and palm stimulation in multivoxel response patterns.

Taken together, these findings failed to support the hypothesis that somatosensory and insular cortices follow a uniform and robust functional segregation, in which PI/PO is selective for arm touch and slower stroking, and SI for palm touch and faster stroking. Rather, they suggest that cortical selectivity for tactile stimulus features is likely contingent on the specifics of experimental conditions and statistical modeling. This study also advances a functional understanding of how SI/MI and cerebellum contribute comprehensively and flexibly to processing of affective touch.

### Tactile feature selectivity in SI/MI and PI/PO: univariate models

Within a univariate model, greater relative activation in a given region is interpreted as indicating a selective or specific response from the underlying neural populations. Across affective touch studies that use univariate statistical models to directly contrast levels of stimulation site and stimulation speed factors, respectively, PI/PO has emerged as selective for slower stroking and for arm stimulation, while SI has emerged as selective for faster stroking and for palm stimulation. Yet the question of whether the factors of site (arm, palm) and speed (slower, faster) would interact or otherwise show a different selectivity pattern when presented in the same experimental paradigm and analyzed within the same statistical model has so far not been disentangled.

In Experiment 1 of the present study, both site (arm vs palm) and velocity (slower vs faster) factors were therefore tested in the same linear mixed model. No site-velocity interactions emerged within Experiment 1’s univariate model, suggesting that somatosensory and insular cortices processed the location and speed of affective touch stimuli independently of one another. Moreover, neither SI nor PI/PO showed the site selectivity observed in previous studies. Instead, primary somatomotor cortices (SI and neighboring MI) and PI/PO showed a “winner takes all” response, activating predominantly for palm stimulation (Figure 2).

Mapping each condition separately revealed that both SI/MI and PI/PO were engaged by all four conditions (slow arm, fast arm, slow palm, fast palm), as compared to a resting baseline. These activations’ voxel extent and statistical magnitude (indexed by t-values) followed a progression, with least activation for the slow arm condition, more for fast arm and slow palm respectively, and greatest for fast palm (Figure 2). SI/MI may thus become biased towards palm touch when both levels of both factors in the paradigm involve tactile features (palm stimulation and faster stroking), as in Experiment 1. Under such conditions any variance within PI/PO for arm and slower speeds may be accounted for by palm and fast touch regressors on a whole-brain level. This suggests that palm stimulation exerts a general “pull” on processing and response variance in somatosensory networks, which may reflect a link with sensorimotor functions of the hand.

Unlike in Experiment 1, site selectivity was present in Experiment 2, which modelled arm and palm stroking alongside a “toucher familiarity” (romantic partner or stranger) factor. Here, neither SI/MI nor PI/PO had been selectively modulated as a function of endogenous oxytocin changes during a task involving stroking touch from the partner or a stranger [25]. However, PI/PO activation was greater for arm compared to palm touch, and SI/MI activation was greater for palm compared to arm touch, regardless of who delivered the stroking stimulation (Figure 7). Arm-specific clusters were also seen in bilateral SI, similarly to a small arm-specific cluster at the boundary of the SI/MI palm cluster in Experiment 1.

The absence of PI/PO arm selectivity in Experiment 1’s univariate model, and its presence in Experiment 2 (in which the toucher-familiarity factor was unrelated to inherent tactile stimulus features), further suggests that site and speed preferences in somatosensory cortices depend on the presence of other factors in the experimental paradigm and statistical model. For example, arm selectivity in PI/PO may be more detectable in a univariate model when one factor is orthogonal to tactile features, and its regressors are likely to explain less variance in BOLD responses to tactile stimulation. Whereas PI/PO did show a main effect of velocity in Experiment 1, its velocity preference was for faster, compared to slower, stroking speeds rather than vice-versa. This PI cluster lay slightly posterior to the PI/PO cluster that distinguished arm and palm, suggesting that the same voxels do not distinguish among site and speed features when presented within the same paradigm.

Main effects of velocity may be particularly robust in a subset of studies that employ orthogonal tasks (for example, a n-back task focusing on an aspect of stimulus presentation rather than tactile stimulus features), use a region-of-interest approach (for example, testing voxels only within one region), and/or (as in some cases) exclude somatosensory cortices from slice selection at the image acquisition stage [*eg*, 2]. Nonetheless, a similar velocity-selectivity “reversal” in Experiment 1 has been observed in other recent individual studies, most notably in two which use the same experimental paradigm [5,10]. It is possible that selective PI/PO responses are more variable, with respect to both presence and direction, in paradigms in which trial-by-trial ratings are included as between-subject regressors, though it is not possible to pinpoint the critical difference between paradigms and models *a posteriori*. More broadly, unbalanced factorial designs, insufficient randomization or hidden asymmetries in stimulus presentation, or insufficient control/comparison conditions may also affect the detection of cortical selectivity in a univariate analysis.

### Tactile feature discrimination in PI/PO: multivariate models

In directly contrasting two variables, univariate modeling may miss important information about the way groups of voxels discriminate among types of stimulation. A multivariate pattern analysis (MVPA) approach can address how accurately patterns across multiple voxels can distinguish among different conditions. MVPA analyzes spatial patterns over many voxels by employing a machine classifier to distinguish among condition-specific response patterns. This allows assessment of whether underlying neural populations yield distinctive response patterns for different experimental conditions, even where overall BOLD activation magnitude does not reveal selectivity.

We therefore used an MVPA approach to test whether distributed patterns of activity across neighboring voxels contained information discriminating the experimental conditions. A spherical searchlight (radius = 3 voxels) was moved across the whole brain, and at each location a linear support vector machine (SVM) classified the local multivoxel activity patterns using cross-validation. In Experiment 1, we trained a four-class classifier to discriminate the slow arm, fast arm, slow palm, and fast palm conditions, and two binary classifiers to discriminate stimulation site (arm vs. palm, collapsed across velocity) and stroking velocity (slow vs. fast, collapsed across site). In Experiment 2, a binary classifier was used to discriminate arm vs. palm touch.

In Experiment 1, site-decoding clusters extended bilaterally into the parietal operculum and adjacent insula, which discriminated arm and palm stimulation with high accuracy (up to ∼88% at the right opercular peak). No significant speed decoding was found in these regions, suggesting that stroking speed is represented less robustly there than stimulation site, although the four-class decoding in Experiment 1 indicated speed-related discrimination in the right opercular peak (Figure 5). Recordings from macaque insula have demonstrated a preference in insular cortex for slower over more rapid stroking [17–19], even in unconscious animals [20]. This velocity selectivity in PI/PO, alongside an observed preference for arm touch, have been interpreted as reflecting signaling from CT-afferent pathways to the brain [1,22–24]. Like other C afferent types, CTs are thought to follow the spinothalamic tract to specific thalamic nuclei, and onward to PI/PO [2, 6,7,11, 14–17, 28, 29, 33].

However, a growing body of neuroimaging, patient, and other human data is inconsistent with a simple selective CT-pathway involvement in affective touch. For example, surgical ablation of an anterolateral portion of STT did not alter touch pleasantness ratings, despite decreasing ratings of pain and itch [34]. In stroke patients, PI/PO lesions resulted in a reduction in reported touch pleasantness but also in intensity, suggesting that lesion damage effects were not selective for affective measures [35]. BOLD responses in PI have also consistently failed to correlate directly with subjective pleasantness measures *eg* [2, 31; but see 5]. Any tactile feature selectivity in PI/PO may thus be contingent on aspects of design and modeling, as discussed above, and wider network activations may also play a role. For example, during arm touch, insula has coactivated with medial prefrontal cortex and amygdala [36], and superior temporal cortex has also shown preferential activation for arm stroking during functional near-infrared spectroscopy [37]. The body of available evidence thus increasingly fails to support a straightforwardly bottom-up view in which tactile feature selectivity in cortex is driven primarily by selectivity in peripheral afferent pathways.

### Tactile feature discrimination in SI/MI: multivariate models

Though specific functional roles of somatosensory cortices in affective touch have not been extensively mapped, SI/MI and related somatomotor networks have been more associated with discriminative than affective touch tasks [14, 27]. SI/MI preference for palm compared to arm touch [14, 15, 25, 27–29, 31] also suggests a predominant influence from projections originating in large-diameter, thickly-myelinated Aβ afferents, which densely innervate the palm skin and ascend to the brain via the dorsal column spinal pathway. However, such a role does not necessarily exclude SI from involvement in affective touch.

In Experiment 1, multivariate patterns in SI/MI discriminated among all four conditions, and each was classified above chance with no single condition dominating. Discrimination was structured by stimulation site, though, with misclassifications occurring almost exclusively between speeds at the same site (Figures 4 and 5). In Experiment 2, SI/MI likewise discriminated stimulation site, with comparable accuracy for arm and palm touch, generalizing across partner and stranger touch (Figure 9). In Experiment 1, SI/MI clusters with significant classification accuracy were bilateral, but more extensive in the hemisphere contralateral to stimulation (rather than to the response hand; Figure 4). The same pattern was found in Experiment 2, with stronger decoding contralateral to stimulation (Figure 9). In Experiment 1, stroking speed was also discriminated in contralateral SI/MI, in a cluster spanning the post- and precentral gyri which overlapped with a cluster discriminating stimulation site, although with lower accuracy (Figure 4, bottom row). Multivariate patterns distinguished all four combinations of stimulation site and speed, although site was represented far more robustly than speed.

Overall, these findings indicate that SI/MI carries information about multiple stimulus dimensions relevant to affective touch. In Experiment 1, site discrimination in SI/MI generalized across social context, since response classification based on one person’s touch allowed classification of another’s (Experiment 2). SI/MI may thus provide a detailed representation of the sensory features of touch that is at least partly shared across individual touchers.

Though SI/MI was not selectively modulated by touch as a function of endogenous oxytocin changes in Experiment 2 [25], another study found that, for a task requiring trial-by-trial ratings of faster or slower stroking speeds, BOLD in SI was modulated by both endogenous oxytocin changes and 3,4-methylenedioxymethamphetamine (MDMA) administration [5]. This suggests that task demands and state-dependent parameters influence neuromodulation in sensory networks. Moreover, SI and secondary somatosensory cortex (SII) have been observed to habituate over 40 minutes of continuous stroking, while PI activation magnitude remained consistent (38). Further, the delivery of repetitive electromagnetic pulses using transcranial magnetic stimulation (rTMS) over SII reduced the perceived intensity of fast brushing without altering touch pleasantness or spatial discrimination [29], though across the literature SII is equally likely to be activated during affective and discriminative touch tasks [14].

In both Experiments 1 and 2, arm touch was rated as more pleasant than palm touch, and slower (3 cm/s) stroking was rated as more pleasant than faster (30 cm/s) stroking in Experiment 1, consistent with previous research. In Experiment 2, partner touch was rated as more pleasant than stranger touch. There was no covariation with pleasantness in either SI/MI or PI/PO, regardless of stimulation site or person delivering the touch. However, on the behavioral level, palm touch from a stranger was experienced as less pleasant by participants for whom the stranger’s touch preceded the partner’s, compared to when the stranger’s touch followed the partner’s. This suggests a palm-specific modulation of affective touch perception by contextual factors, which could be further explored in future research.

Since CTs are absent or sparse in the palm while Aβs are abundant, these findings are inconsistent with the proposal that CT afferent input is a main driver of pleasantness perception. Pleasantness ratings of palm, relative to arm, touch can be influenced by contextual factors such as person attractiveness [39], and is not uniquely selective for pleasant aspects of touch perception [40]. Furthermore, dampening of Aβ afferent signaling via ischemic nerve block, leaving C afferent signaling intact, nevertheless diminishes the perceived pleasantness of touch [41]. Stroking on the palm is comparably pleasant as for hairy (usually arm) skin and gives rise to a similar pattern of ratings across stroking speeds [27]. Moving vibrotactile stimulation is also rated as pleasant [42]. On the CT-rich hairy skin of the arm, touch that “hops” over the skin at varying velocities, without optimally activating CT receptors, does not differ from continuous stroking in pleasantness rating patterns [43].

### Tactile selectivity and discrimination in the cerebellum: univariate and multivariate models

Whether a touch is overtly responded to or not, tactile sensing often implies potential or actual active behavior. Although research participants usually receive tactile stimulation passively during an MR experiment, being touched is rarely a passive affair outside that context—especially during interactions with other people. However, despite being heavily implicated in active movement as well as in somatosensory processing, the cerebellum is often overlooked in affective touch investigations. We therefore mapped cerebellar responses with respect to tactile stimulus features in Experiments 1 and 2. To do so, we performed individual-by-individual registration of anatomical images using the SUIT toolbox.

For both Experiments 1 and 2, the univariate model revealed a main effect of site in lobules V/VI as well as VII/VIII bilaterally, with greater activation for palm than for arm. In both Experiments 1 and 2, lobules IV/V ipsilateral to simulation (left for Experiment1, right for Experiment 2) showed greater site-related activation. This may reflect a relatively large contribution from somatosensory projections, considering that afferent input to cerebellar hemispheres does not decussate opposite to body side as cortical hemispheres do. Lobule I also showed a main effect of stimulus speed bilaterally. The cerebellum receives tactile input via spinocerebellar proprioceptive and tactile pathways and has extensive reciprocal connections with cortical and subcortical motor networks [44]. Lobules V, VI, and VII have been particularly associated with sensorimotor function, while Lobules V, VI are associated with tactile stimulation and pain [30, 45]. Activation of the cerebellum for affective touch stimulation has been reported previously, though rarely explored. For example, a cluster around Lobule VII/VIII, contralateral to stroking stimulation, covaried with plasma oxytocin more under placebo than with administration of the drug MDMA [5]. In a meta-analytic connectivity model, Lobule IV was as likely to co-activate with PI as with SI [14].

We predicted that cerebellar responses would correspond to those of primary sensorimotor cortices, including SI. In Experiment 1 this prediction was supported for stimulation site, but not for stroking speed. In the univariate analyses, the cerebellum, like SI/MI, responded to all four conditions (slow arm, fast arm, slow palm, and fast palm). The extent and strength of activation in lobules V, VI and VIII mirrored those in SI/MI, with the weakest responses to the arm conditions and the strongest to the palm conditions (Figures 2 and 3). In Experiment 2, palm stimulation evoked stronger responses than arm stimulation in both SI/MI and cerebellar lobules V, VI and VIII, extending into lobule IX (Figures 7 and 8).

Likewise, four-class decoding using MVPA revealed clusters in ipsilateral lobules IV–V, VI and VIII, in which all four conditions were classified above chance (Figure 4). As in SI/MI, however, the classifier confused mainly conditions that differed only in speed, implying that classification accuracy was driven almost entirely by stimulation site, while speed was distinguished only at close to chance level (Figure 5). In both experiments, site information was strongest in the SI/MI contralateral to stimulation and in the ipsilateral cerebellum, in line with the crossed organization of cortico-cerebellar circuits, and this pattern reversed with the stimulation side between experiments (Figures 4 and 9). In contrast, the two regions diverged with respect to distinguishing speed. Speed was decoded in contralateral SI/MI (Figure 4, bottom row), but no significant cerebellar clusters were found for speed decoding, even though speed did modulate the overall cerebellar response in the univariate analysis (Figure 3).

The anatomical locations of the thresholded activations in Lobules IV-V and VII/VII for the main effect of site are comparable across Experiments 1 and 2, as well as their functional mapping in terms of cerebellar-cortical network patterns based on resting-state connectivity measures [46–50]. In both experiments the palm-related clusters crossed functional boundaries between a somatomotor network and an affective-motivational network that includes PI/PO [46]. The activation of voxels within the somatomotor network is consistent with the cerebellar co-activations with SI/MI in Experiment 1, as well as with their stronger activation for palm than arm stimulation, and their greater classification accuracy for site (arm, palm) compared to velocity (slower, faster). In Experiment 2, cerebellar activations were greater for palm than arm stimulation, though PI/PO activation was greater for arm than for palm stimulation. The main effect of site nonetheless suggests an overall sensitivity for stimulus localization in this affective-motivational network. Though this network is functionally distinguishable from the somatomotor network that includes SI/MI, regions within it (such as PI/PO and midcingulate cortex) are also tightly linked to processing of behaviorally-relevant aspects of somatosensory information [*eg*, 45, 51-53]. Future studies will further explore probabilistic and connectivity mapping of cerebellar tactile activations with wider brain networks during affective touch.

The cerebellum’s robust association with sensorimotor processing lies especially in the preparation, sequencing, and coordination of voluntary skeletomotor movements, including predictive processing. Neurons in the cerebellum homologue in electric fish predictively attenuate reafferent electrosensory signals resulting from the fish’s own movements [54]. Human and nonhuman primate cerebellum performs the same function, with complex dependencies on whether the current sensation matches the predicted sensation as an outcome of active movement [55, 56]. In communication with cortical and subcortical networks [*eg* 58, 46-50], including PI/PO [50] the somatomotor role of the cerebellum may generalize to a broader role in cognition [30, 60–62]. A general hypothesis of cerebellar function is that it provides a flexible, optimized foundation of current sensory information for the purposes of movement selection and execution [63]. This hypothesis is particularly relevant for the question of the cerebellum’s role in affective or social touch: if cortical networks respond differently to tactile stimulus features depending on context and situational demands, the cerebellum could support nimble and accurate coordination of somatosensory information processing.

## Conclusions

A view of affective and discriminative processing in the cortex as dichotomous—in which PI/PO processing segregates selectively for affective and SI/MI for discriminative touch—may offer limited insight into the functional nature of the underlying cortical mechanisms. Instead, the functional contributions of each region can be viewed as combinatorial and flexible—more along the lines of a piano keyboard, on which various chords can be struck depending on what combination of keys are pressed. For example, in the case of SI/MI, such flexible, combinatorial involvement in affective or social touch might depend on to what degree a tactile stimulus recruits efferent skeletomotor responses (especially in distal effectors such as hands), to what degree it involves predictive sensorimotor processing as opposed to reactive, and to what degree it involves active/interactive as opposed to passive touch [27].

These findings in SI/MI, PI/PO, and cerebellum are consistent with the proposition that neurons in primary somatosensory cortex respond to tactile stimulation in coalitions which vary depending on the situation and the behavior called for [64]. Peripheral coding of spatiotemporal tactile features may already rely on flexible contributions from different mechanoreceptive afferent classes [65], which are further integrated at the subcortical level [66]. More generally, cortical selectivity for tactile stimulus features as observed in fMRI studies may be contingent on the specifics of experimental conditions and statistical modeling. Recognizing the flexible nature of cortical and cerebellar somatosensory networks will help in further probing their relative contributions (and limitations) in affective touch, especially in going beyond approaches in which inferences about feature selectivity are based on direct comparison between an experimental and control condition.

## Author contributions

IM designed the experiment, IM and GN collected the data, GN and KI analyzed the data, IM, GN, and KI wrote the paper.

## Acknowledgements

This research was supported by Swedish Research Council grant 2018-01578 to I.M. We thank Linda Handlin and Helene Lindholm for their collaboration on Experiment 2. We are also grateful to Nathalie Enkvist for her contribution to the SUIT analysis.

## References

1. Löken LS, Wessberg J, Morrison I, McGlone F, Olausson H. (2002). Coding of pleasant touch by unmyelinated afferents in humans. Nat Neurosci 12(5), 547–8.

2. Morrison, I., M. Bjornsdotter, and H. Olausson, (2011). Vicarious responses to social touch in posterior insular cortex are tuned to pleasant caressing speeds. J Neurosci 31(26), 9554–62.

3. Mayo LM, Lindé J, Olausson H, Heilig M, Morrison I. (2018). Putting a good face on touch: Facial expression reflects the affective valence of caress-like touch across modalities. Biol Psychol 137, 83–90.

4. Trotter PD, McGlone F, McKie S, McFarquhar M, Elliott R, Walker SC, Deakin JF. (2016). Effects of acute tryptophan depletion on central processing of CT-targeted and discriminatory touch in humans. Eur J Neurosci 44(4), 2072–83.

5. Molla H, Novembre G, Bershad A, Handlin L, Perini I, de Wit H, Morrison I. (2024). MDMA modulates human sensorimotor cortical pathways during gentle touch. Imaging Neurosci 2.

6. Morrison I, Löken LS, Minde J, Wessberg J, Perini I, Nennesmo I, Olausson H. (2011). Reduced C-afferent fibre density affects perceived pleasantness and empathy for touch. Brain 134(Pt 4), 1116–26.

7. Croy I, Luong A, Triscoli C, Hofmann E, Olausson H, Sailer U. (2016). Interpersonal stroking touch is targeted to C tactile afferent activation. Behav Brain Res 297, 37–40.

8. Triscoli C, Croy I, Steudte-Schmiedgen S, Olausson H, Sailer U. (2017). Heart rate variability is enhanced by long-lasting pleasant touch at CT-optimized velocity. Biol Psychol 128, 71–81.

9. Zingaretti P, Petta AM, Cruciani G, Spitoni GF (2019). Tactile sensitivity, tactile acuity, and affective touch: from childhood to early adolescence. Somatosens Mot Res 36(1), 90–96.

10. Perini I, Gustafsson PA, Igelström K, Jasiunaite-Jokubaviciene B, Kämpe R, Mayo LM, Molander J, Olausson H, Zetterqvist M, Heilig M. (2021). Altered relationship between subjective perception and central representation of touch hedonics in adolescents with autism-spectrum disorder. Transl Psychiatry 11(1), 224.

11. von Mohr M, Crowley MJ, Walthall J, Mayes LC, Pelphrey KA, Rutherford HJV (2018). EEG captures affective touch: CT-optimal touch and neural oscillations. Cogn Affect Behav Neurosci 18(1), 155–166.

12. Wijaya M, Lau D, Horrocks S, McGlone F, Ling H, Schirmer A. (2020). The human “feel” of touch contributes to its perceived pleasantness. J Exp Psychol Hum Percept Perform 46(2), 155–171.

13. Crucianelli, L, Chancel M, and H.H. Ehrsson (2022). Modeling affective touch pleasantness across skin types at the individual level reveals a reliable and stable basic function. J Neurophysiol 128(6), 1435–1452.

14. Morrison, I (2016). ALE meta-analysis reveals dissociable networks for affective and discriminative aspects of touch. Hum Brain Mapp 37(4), 1308–20.

15. Perini, I, Morrison I, and Olausson, H (2015). Seeking pleasant touch: neural correlates of behavioral preferences for skin stroking. Frontiers in Behavioral Neuroscience 9.

16. Hagberg EE, Ackerley R, Lundqvist D, Schneiderman J, Jousmäki V, and Wessberg J (2019). Spatio-temporal profile of brain activity during gentle touch investigated with magnetoencephalography. Neuroimage 201,116024.

17. Grandi LC and Gerbella, M. (2016). Single neurons in the insular cortex of a Macaque monkey respond to skin brushing: preliminary data of the possible representation of pleasant touch. Front Behav Neurosci 10:90.

18. Grandi, LC (2016). From sweeping to the caress: similarities and discrepancies between human and non-human primates’ pleasant touch. Front Psychol 7, 1371.

19. Sharma, S., Fiave PA, and Nelissen, K (2018). Functional MRI responses to passive, active, and observed touch in somatosensory and insular cortices of the macaque monkey. J Neurosci 38(15), 3689–3707.

20. Ishida, H., Suzuki K, and Grandi, LC (2015). Predictive coding accounts of shared representations in parieto-insular networks. Neuropsychologia 70, 442–54.

21. Charbonneau JA, Santistevan AC, Raven EP, Bennett JL, Russ BE, and Bliss-Moreau E. (2024). Evolutionarily conserved neural responses to affective touch in monkeys transcend consciousness and change with age. Proc Natl Acad Sci U S A 121(18), e2322157121.

22. Ackerley R, Backlund Wasling H, Liljencrantz J, Olausson H, Johnson RD, and Wessberg J. (2014). Human C-tactile afferents are tuned to the temperature of a skin-stroking caress. J Neurosci 34(8), 2879–83.

23. Wessberg J, Olausson H, Fernström KW, and Vallbo AB. (2003). Receptive field properties of unmyelinated tactile afferents in the human skin. Journal of Neurophysiology 89(3), 1567–75.

24. Watkins RH, Dione M, Ackerley R, Backlund Wasling H, Wessberg J, and Löken LS. (2021). Evidence for sparse C-tactile afferent innervation of glabrous human hand skin. J Neurophysiol 125(1), 232–237.

25. Handlin L, Novembre G, Lindholm H, Kämpe R, Paul E, and Morrison I. (2023). Human endogenous oxytocin and its neural correlates show adaptive responses to social touch based on recent social context. Elife 12, 81197.

26. Vallbo, AB and Johansson RS (1984). Properties of cutaneous mechanoreceptors in the human hand related to touch sensation. Hum Neurobiol 3(1), 3–14.

27. Morrison, I (2002). Affective and discriminative touch: a reappraisal. Current Opinion in Behavioral Neurosciences 43, 145–151.

28. Case LK, Laubacher CM, Olausson H, Wang B, Spagnolo PA, and Bushnell MC. (2016). Encoding of touch intensity but not pleasantness in human primary somatosensory cortex. J Neurosci 36(21), 5850–60.

29. Case LK, Laubacher CM, Richards EA, Spagnolo PA, Olausson H, and Bushnell MC. (2017). Inhibitory rTMS of secondary somatosensory cortex reduces intensity but not pleasantness of gentle touch. Neurosci Lett 653:84–91.

30. Van Overwalle F, Manto M, Cattaneo Z, Clausi S, Ferrari C, Gabrieli JDE, Guell X, Heleven E, Lupo M, Ma Q, Michelutti M, Olivito G, Pu M, Rice LC, Schmahmann JD, Siciliano L, Sokolov AA, Stoodley CJ, van Dun K, Vandervert L, and Leggio M. (2020). Consensus paper: cerebellum and social cognition. Cerebellum 19(6), 833–868.

31. Cox RW, Chen G, Glen DR, Reynolds RC, and Taylor PA. (2017). fMRI clustering and false-positive rates. Proc Natl Acad Sci U S A. 114(17), E3370–E3371.

32. Diedrichsen J and Zotow E .(2015). Surface-based display of volume-averaged cerebellar imaging data. PLoS One 10(7):e0133402.

33. Morrison, I. (2016). Affective and social touch. In Positive Neuroscience. J. Greene, I. Morrison, and M. Seligman (Eds). Oxford: Oxford University Press.

34. Marshall, A. G., Sharma, M. L., Marley, K., Olausson, H., and McGlone, F. P. (2019). Spinal signalling of C-fiber mediated pleasant touch in humans. Elife 8, e51642.

35. Kirsch LP, Besharati S, Papadaki C, Crucianelli L, Bertagnoli S, Ward N, Moro V, Jenkinson PM, and Fotopoulou A. (2020). Damage to the right insula disrupts the perception of affective touch. Elife 9, e47895.

36. Gordon, I., Voos, A. C., Bennett, R. H., Bolling, D. Z., Pelphrey, K. A., and Kaiser, M. D. (2013). Brain mechanisms for processing affective touch. Human Brain Mapping 34(4), 914–922.

37. Bennett RH, Bolling DZ, Anderson LC, Pelphrey KA, Kaiser MD. (2014). fNIRS detects temporal lobe response to affective touch. Soc Cogn Affect Neurosci 9(4):470–6.

38. Sailer, U., Triscoli, C., Häggblad, G., Hamilton, P., Olausson, H., and Croy, I. (2016). Temporal dynamics of brain activation during 40 minutes of pleasant touch. NeuroImage 139, 360–367.

39. Novembre, G and Etzi, R (2021). Hedonic responses to touch are modulated by the perceived attractiveness of the caresser. Neuroscience 464, 79–89.

40. Sailer U, Hausmann M, and Croy I. (2020). Pleasantness Only? Exp Psychol 67(4):224–236.

41. Case LK, Madian N, McCall MV, Bradson ML, Liljencrantz J, Goldstein B, Alasha VJ, and Zimmerman MS. (2023). Aβ-CT Affective touch: touch pleasantness ratings for gentle stroking and deep pressure exhibit dependence on A-Fibers. eNeuro 10(5), ENEURO.0504-22.2023.

42. Le TS, Vinet D, Bailly G, Auvray M, and Gueorguiev D. Pleasant touch mediated by A*β*-afferents remains primarily dependent on tactile velocity doi: 10.64898/2025.11.29.690443 (preprint)

43. Pehkonen, L. J., Szczot, I., Olausson, H., and McIntyre, S. (2025). Tactile illusion reveals central neural basis for touch pleasantness. bioRxiv, 2025-03. (preprint)

44. Bloedel JR. (2004). Task-dependent role of the cerebellum in motor learning. Prog Brain Res 143:319–29.

45. Coombes SA and Misra G. (2016). Pain and motor processing in the human cerebellum. Pain157(1):117–127.

46. Ji JL, Spronk M, Kulkarni K, Repovš G, Anticevic A, and Cole MW. (2019). Mapping the human brain’s cortical-subcortical functional network organization. Neuroimage 185:35–57.

47. Diedrichsen J, Balsters JH, Flavell J, Cussans E, and Ramnani N. (2009). A probabilistic MR atlas of the human cerebellum. Neuroimage 46(1):39–46.

48. Buckner RL, Krienen FM, Castellanos A, Diaz JC, and Yeo BT. (2011). The organization of the human cerebellum estimated by intrinsic functional connectivity. J Neurophysiol 106(5):2322–45.

49. Wang P, Mao Y, Qian L, Xue M, Tang Q, and Biswal BB. (2026). The parcellation organization of cerebellum associated with white-matter functional systems. Neuroimage 340:122209.

50. Nettekoven C, Zhi D, Shahshahani L, Pinho AL, Saadon-Grosman N, Buckner RL, and Diedrichsen J. (2024). A hierarchical atlas of the human cerebellum for functional precision mapping. Nat Commun 15(1):8376.

51. Jensen KB, Regenbogen C, Ohse MC, Frasnelli J, Freiherr J, and Lundström JN (2016). Brain activations during pain: a neuroimaging meta-analysis of patients with pain and healthy controls. Pain 157(6):1279–1286.

52. Perini I, Ceko M, Cerliani L, van Ettinger-Veenstra H, Minde J, and Morrison I. (2020). Mutation carriers with reduced C-afferent density reveal cortical dynamics of pain-action relationship during acute pain. Cereb Cortex 30(9):4858–4870.

53. Koppel L, Novembre G, Kämpe R, Savallampi M, and Morrison I. (2023). Prediction and action in cortical pain processing. Cereb Cortex 33(3):794–810.

54. Wallach A and Sawtell NB. (2023). An internal model for canceling self-generated sensory input in freely behaving electric fish. Neuron 111(16):2570–2582.e5.

55. Brooks JX and Cullen KE. (2013). The primate cerebellum selectively encodes unexpected self-motion. Curr Biol 23(11):947–55.

56. Kilteni K and Ehrsson HH. (2024). Dynamic changes in somatosensory and cerebellar activity mediate temporal recalibration of self-touch. Commun Biol 7(1):522.

57. Bernard JA and Seidler RD. (2013). Relationships between regional cerebellar volume and sensorimotor and cognitive function in young and older adults. Cerebellum 12(5):721–37.

58. Limanowski J., Lopes P, Keck J, Baudisch P, Friston K, and Blankenburg, F (2020). Action-dependent processing of touch in the human parietal operculum and posterior insula. Cereb Cortex 30(2):607–617.

59. Fuentes CT and Bastian AJ (2007). ’Motor cognition’ - what is it and is the cerebellum involved? Cerebellum 6(3):232–6.

60. Bastian AJ. (2006). Learning to predict the future: the cerebellum adapts feedforward movement control. Curr Opin Neurobiol 16:645–9.

61. Bloedel JR and Courville J. (1981). Cerebellar afferent systems. In: Brookhart JM, Mountcastle VB, editors. Handbook of physiology, Sect. 1. Pt. 2. II. Bethesda: American Physiological Society, 735–829.

62. Koziol LF, Budding D, Andreasen N, D’Arrigo S, Bulgheroni S, Imamizu H, Ito M, Manto M, Marvel C, Parker K, Pezzulo G, Ramnani N, Riva D, Schmahmann J, Vandervert L, and Yamazaki T (2014). Consensus paper: the cerebellum’s role in movement and cognition. Cerebellum 13(1):151–77.

63. Bower JM (1997). Control of sensory data acquisition. Int Rev Neurobiol. 1997;41:489–513. doi: 10.1016/s0074-7742(08)60367-0. PMID: 9378605.

64. Luigi Tamè and Matthew R. Longo (2023) Emerging principles in functional representations of touch Nature Reviews Psychology 2, 459–71.

65. Corniani G, Casal MA, Panzeri S, and Saal HP (2002). Population coding strategies in human tactile afferents. PLoS Comput Biol. 2022 Dec 7;18(12):e1010763.

66. Emanuel AJ, Lehnert BP, Panzeri S, Harvey CD, and Ginty DD (2021). Cortical responses to touch reflect subcortical integration of LTMR signals. Nature. 2021 600(7890):680–685.

