## Supplementary Tables for "Primary somatosensory cortex and cerebellum play comprehensive yet flexible roles in affective touch"

#### Supplementary Table 1

*Main effect of pleasantness rating, Experiment 1*

| Region | H | x | y | z | $F$ |
|---|---|---|---|---|---|
| **Cluster 1** (13 voxels) | | | | | |
| Calcarine Gyrus | L | −20 | −53 | 7 | 22.47 |
| **Cluster 2** (9 voxels) | | | | | |
| Superior Medial Gyrus | L | −8 | 70 | 1 | 27.90 |

*Note.* Linear mixed-effects model (AFNI 3dLME). Voxel-level threshold $p < .002$ (uncorrected); cluster-level FWE $\alpha = .05$ (3dClustSim, minimum cluster size k = 8 voxels). Pleasantness ratings were averaged per condition and participant and mean-centred within condition. Clusters ordered by size; up to 10 peaks per cluster, separated by ≥ 10 mm and ordered by $F$. Coordinates in MNI space (mm). Anatomical labels from the AFNI CA_ML_18_MNI (Macro Labels, N27-MNI) atlas. H = hemisphere; L = left, R = right, M = midline.

#### Supplementary Table 2

*Site × pleasantness rating interaction, Experiment 1*

| Region | H | x | y | z | $F$ |
|---|---|---|---|---|---|
| **Cluster 1** (290 voxels) | | | | | |
| Precuneus | L | −11 | −50 | 73 | 47.22 |
| Precuneus | L | −5 | −59 | 64 | 35.54 |
| Paracentral Lobule | R | 4 | −44 | 70 | 31.94 |
| Precuneus | L | −14 | −47 | 58 | 26.91 |
| Precuneus | R | 7 | −50 | 46 | 22.02 |
| Superior Parietal Lobule | L | −20 | −53 | 67 | 21.67 |
| Precuneus | R | 1 | −56 | 55 | 21.56 |
| Precuneus | R | 7 | −62 | 67 | 19.83 |
| Superior Parietal Lobule | L | −29 | −62 | 64 | 19.67 |
| **Cluster 2** (50 voxels) | | | | | |
| Inferior Occipital Gyrus | L | −44 | −68 | −8 | 28.59 |
| Inferior Occipital Gyrus | L | −50 | −68 | −17 | 21.39 |
| **Cluster 3** (46 voxels) | | | | | |
| Middle Occipital Gyrus | L | −35 | −86 | 22 | 28.64 |
| Middle Occipital Gyrus | L | −29 | −89 | 34 | 21.92 |
| **Cluster 4** (28 voxels) | | | | | |
| Supplementary Motor Area | R | 1 | −14 | 55 | 32.23 |
| Supplementary Motor Area | L | −8 | −20 | 52 | 12.61 |
| **Cluster 5** (26 voxels) | | | | | |
| Middle Temporal Gyrus | L | −53 | −59 | 19 | 16.34 |
| Middle Temporal Gyrus | L | −65 | −53 | 13 | 14.09 |
| **Cluster 6** (24 voxels) | | | | | |
| Precuneus | R | 4 | −50 | 16 | 27.30 |
| Precuneus | L | −2 | −56 | 22 | 24.41 |
| **Cluster 7** (23 voxels) | | | | | |
| Inferior Temporal Gyrus | R | 46 | −68 | −11 | 33.28 |
| **Cluster 8** (22 voxels) | | | | | |
| Middle Cingulate Cortex | L | −2 | 7 | 37 | 18.70 |
| Middle Cingulate Cortex | R | 10 | 1 | 40 | 16.99 |
| **Cluster 9** (21 voxels) | | | | | |
| Fusiform Gyrus | L | −44 | −50 | −26 | 21.24 |

| Region | H | x | y | z | *F* |
| --- | --- | --- | --- | --- | --- |
| **Cluster 10** (19 voxels) | | | | | |
| Cerebellum, lobule IV–V | L | −26 | −47 | −20 | 21.14 |
| Fusiform Gyrus | L | −35 | −44 | −26 | 19.57 |
| **Cluster 11** (17 voxels) | | | | | |
| Lingual Gyrus | L | −11 | −62 | −8 | 22.25 |
| **Cluster 12** (14 voxels) | | | | | |
| Superior Parietal Lobule | L | −11 | −80 | 52 | 23.45 |
| **Cluster 13** (14 voxels) | | | | | |
| Superior Parietal Lobule | L | −20 | −71 | 49 | 22.97 |
| **Cluster 14** (13 voxels) | | | | | |
| Supplementary Motor Area | L | −5 | −11 | 64 | 15.93 |
| **Cluster 15** (12 voxels) | | | | | |
| Cerebellum, Crus I | R | 16 | −86 | −17 | 25.66 |
| **Cluster 16** (12 voxels) | | | | | |
| Superior Temporal Gyrus | R | 58 | −26 | 13 | 26.55 |
| **Cluster 17** (11 voxels) | | | | | |
| Middle Temporal Gyrus | L | −53 | −2 | −20 | 18.46 |
| **Cluster 18** (11 voxels) | | | | | |
| Cuneus | R | 7 | −83 | 43 | 25.22 |
| **Cluster 19** (10 voxels) | | | | | |
| Cerebellar vermis, lobule VIII | M | 4 | −68 | −35 | 27.93 |
| **Cluster 20** (10 voxels) | | | | | |
| Inferior Temporal Gyrus | R | 52 | −56 | −26 | 16.13 |
| **Cluster 21** (10 voxels) | | | | | |
| Cerebellar vermis, lobule IV–V | M | 7 | −59 | −8 | 18.43 |
| **Cluster 22** (10 voxels) | | | | | |
| Superior Occipital Gyrus | L | −23 | −68 | 19 | 24.57 |
| **Cluster 23** (10 voxels) | | | | | |
| Precuneus | R | 7 | −77 | 55 | 20.34 |
| **Cluster 24** (9 voxels) | | | | | |
| Postcentral Gyrus | L | −50 | −17 | 61 | 19.63 |
| **Cluster 25** (8 voxels) | | | | | |
| Fusiform Gyrus | R | 43 | −62 | −20 | 20.31 |
| **Cluster 26** (8 voxels) | | | | | |
| Lingual Gyrus | L | −14 | −35 | −2 | 16.84 |
| **Cluster 27** (8 voxels) | | | | | |
| Thalamus | R | 7 | −17 | 4 | 18.13 |
| **Cluster 28** (8 voxels) | | | | | |
| Lingual Gyrus | R | 16 | −50 | 7 | 18.03 |
| **Cluster 29** (8 voxels) | | | | | |
| Precuneus | L | −14 | −68 | 31 | 19.91 |
| **Cluster 30** (8 voxels) | | | | | |
| Precentral Gyrus | L | −29 | −11 | 70 | 15.23 |

*Note.* Linear mixed-effects model (AFNI 3dLME). Voxel-level threshold $p < .002$ (uncorrected); cluster-level FWE $\alpha = .05$ (3dClustSim, minimum cluster size k = 8 voxels). Pleasantness ratings were averaged per condition and participant and mean-centred within condition. Clusters ordered by size; up to 10 peaks per cluster, separated by ≥ 10 mm and ordered by $F$.

Coordinates in MNI space (mm). Anatomical labels from the AFNI CA_ML_18_MNI (Macro Labels, N27-MNI) atlas. H = hemisphere; L = left, R = right, M = midline.

#### Supplementary Table 3

*Speed × pleasantness rating interaction, Experiment 1*

| Region | H | x | y | z | *F* |
| --- | --- | --- | --- | --- | --- |
| **Cluster 1** (13 voxels) | | | | | |
| Anterior Cingulate Cortex | L | −8 | 43 | 4 | 17.45 |
| **Cluster 2** (9 voxels) | | | | | |
| Rolandic Operculum | L | −62 | −2 | 4 | 13.54 |
| **Cluster 3** (9 voxels) | | | | | |
| Middle Frontal Gyrus | L | −35 | 46 | 34 | 17.32 |
| **Cluster 4** (8 voxels) | | | | | |
| Precentral Gyrus | L | −29 | −29 | 61 | 18.51 |

*Note.* Linear mixed-effects model (AFNI 3dLME). Voxel-level threshold $p < .002$ (uncorrected); cluster-level FWE $\alpha = .05$ (3dClustSim, minimum cluster size k = 8 voxels). Pleasantness ratings were averaged per condition and participant and mean-centred within condition. Clusters ordered by size; up to 10 peaks per cluster, separated by ≥ 10 mm and ordered by $F$. Coordinates in MNI space (mm). Anatomical labels from the AFNI CA_ML_18_MNI (Macro Labels, N27-MNI) atlas. H = hemisphere; L = left, R = right, M = midline.

#### Supplementary Table 4

*Site × speed × pleasantness rating interaction, Experiment 1*

| Region | H | x | y | z | *F* |
| --- | --- | --- | --- | --- | --- |
| **Cluster 1** (16 voxels) | | | | | |
| Middle Frontal Gyrus | L | −29 | 22 | 55 | 18.71 |
| **Cluster 2** (11 voxels) | | | | | |
| Middle Temporal Gyrus | R | 61 | −44 | −8 | 32.62 |
| **Cluster 3** (8 voxels) | | | | | |
| Inferior Occipital Gyrus | L | −38 | −92 | −11 | 19.02 |
| **Cluster 4** (8 voxels) | | | | | |
| Middle Occipital Gyrus | L | −35 | −89 | 31 | 17.22 |

*Note.* Linear mixed-effects model (AFNI 3dLME). Voxel-level threshold $p < .002$ (uncorrected); cluster-level FWE $\alpha = .05$ (3dClustSim, minimum cluster size k = 8 voxels). Pleasantness ratings were averaged per condition and participant and mean-centred within condition. Clusters ordered by size; up to 10 peaks per cluster, separated by ≥ 10 mm and ordered by $F$. Coordinates in MNI space (mm). Anatomical labels from the AFNI CA_ML_18_MNI (Macro Labels, N27-MNI) atlas. H = hemisphere; L = left, R = right, M = midline.

#### Supplementary Table 5

*Four-class decoding in Experiment 1: classification of individual conditions, stimulation site and speed*

| Region | H | x | y | z | Acc. | SA | FA | SP | FP | Site | Speed |
| --- | --- | --- | --- | --- | --- | --- | --- | --- | --- | --- | --- |
| **Cluster 1** (8,067 voxels) | | | | | **40.0** | **40.0** | **44.1** | **37.7** | **38.2** | **70.7** | **56.6** |
| Postcentral Gyrus | R | 40 | −30 | 48 | 56.1 | 55.1 | 63.5 | 51.7 | 54.1 | 89.5 | 62.7 |
| Middle Frontal Gyrus | R | 40 | −6 | 60 | 48.1 | 47.5 | 48.2 | 55.9 | 40.6 | 82.6 | 58.1 |
| Precentral Gyrus | R | 34 | −28 | 68 | 48.9 | 49.5 | 57.2 | 42.4 | 46.4 | 82.0 | 59.5 |
| Rolandic Operculum | R | 44 | −14 | 18 | 48.8 | 55.7 | 51.5 | 40.6 | 47.5 | 84.5 | 58.0 |
| Precentral Gyrus | R | 56 | −12 | 46 | 46.0 | 50.6 | 52.1 | 38.6 | 42.7 | 81.3 | 56.4 |
| Superior Parietal Lobule | R | 26 | −48 | 70 | 37.4 | 34.7 | 43.3 | 37.0 | 34.6 | 69.8 | 53.6 |
| Supplementary Motor Area | R | 6 | −8 | 68 | 36.6 | 29.5 | 48.6 | 39.5 | 29.0 | 65.0 | 56.0 |
| Middle Cingulate Cortex | R | 14 | −20 | 44 | 37.7 | 37.6 | 39.7 | 36.3 | 37.1 | 68.3 | 55.2 |
| Middle Cingulate Cortex | R | 12 | 4 | 44 | 34.3 | 30.1 | 38.0 | 38.2 | 30.8 | 63.8 | 53.7 |
| Inferior Frontal Gyrus (pars opercularis) | R | 56 | 10 | 22 | 43.6 | 43.0 | 43.5 | 43.4 | 44.4 | 64.5 | 67.6 |
| Paracentral Lobule | R | 14 | −40 | 56 | 34.7 | 36.6 | 36.0 | 24.9 | 41.1 | 59.8 | 57.7 |
| Precentral Gyrus[a] | R | 36 | −12 | 40 | 34.6 | 33.1 | 33.7 | 31.3 | 40.5 | 67.5 | 51.3 |

| Region | H | x | y | z | Acc. | SA | FA | SP | FP | Site | Speed |
|---|---|---|---|---|---|---|---|---|---|---|---|
| Supramarginal Gyrus | R | 60 | −28 | 22 | 42.7 | 48.3 | 40.5 | 46.0 | 35.9 | 68.2 | 62.5 |
| Precuneus | R | 4 | −56 | 64 | 33.3 | 39.9 | 32.6 | 29.0 | 31.6 | 56.2 | 59.0 |
| Middle Cingulate Cortex | L | −12 | 2 | 42 | 31.0 | 30.6 | 33.0 | 32.3 | 28.0 | 54.9 | 56.5 |
| Postcentral Gyrus | R | 64 | −8 | 28 | 38.2 | 46.8 | 37.2 | 29.6 | 39.3 | 69.3 | 55.2 |
| Supplementary Motor Area | L | −6 | 8 | 66 | 38.9 | 47.7 | 35.9 | 38.5 | 33.4 | 59.1 | 65.9 |
| Superior Parietal Lobule | R | 24 | −66 | 60 | 34.0 | 32.8 | 41.2 | 32.2 | 29.6 | 58.4 | 58.1 |
| Rolandic Operculum | R | 40 | −34 | 20 | 33.0 | 28.4 | 36.0 | 33.5 | 34.0 | 55.4 | 59.4 |
| Superior Temporal Gyrus | R | 62 | −10 | 8 | 33.9 | 47.3 | 30.9 | 28.1 | 29.5 | 65.2 | 51.6 |
| Postcentral Gyrus | R | 14 | −34 | 78 | 33.2 | 30.8 | 40.0 | 20.2 | 41.9 | 61.3 | 53.8 |
| Superior Frontal Gyrus | R | 24 | 2 | 70 | 33.3 | 33.7 | 39.6 | 31.9 | 28.1 | 61.5 | 54.1 |
| **Cluster 2** (4,941 voxels) | | | | | **37.3** | **36.1** | **42.2** | **37.3** | **33.5** | **65.1** | **57.2** |
| Superior Parietal Lobule | L | −20 | −50 | 68 | 39.1 | 30.8 | 43.4 | 44.6 | 37.5 | 66.2 | 58.8 |
| Inferior Parietal Lobule | L | −32 | −36 | 42 | 35.0 | 36.3 | 46.0 | 36.0 | 21.7 | 63.9 | 53.9 |
| Supramarginal Gyrus | L | −58 | −24 | 42 | 43.6 | 32.9 | 48.8 | 58.1 | 34.7 | 74.6 | 57.8 |
| Precentral Gyrus | L | −30 | −14 | 70 | 40.3 | 37.4 | 41.8 | 43.4 | 38.7 | 70.5 | 57.3 |
| Postcentral Gyrus | L | −44 | −32 | 58 | 40.3 | 41.3 | 42.8 | 36.6 | 40.7 | 72.8 | 55.4 |
| Middle Frontal Gyrus | L | −24 | −12 | 50 | 31.0 | 30.6 | 34.3 | 29.7 | 29.6 | 56.2 | 55.3 |
| Precentral Gyrus | L | −54 | −2 | 32 | 36.8 | 35.8 | 37.8 | 35.7 | 38.0 | 61.7 | 59.9 |
| Rolandic Operculum | L | −46 | −20 | 16 | 36.5 | 50.8 | 33.0 | 27.7 | 34.7 | 66.0 | 54.9 |
| Precentral Gyrus | L | −46 | −6 | 56 | 31.4 | 29.1 | 33.6 | 33.5 | 29.3 | 56.0 | 56.0 |
| Superior Temporal Gyrus | L | −60 | −36 | 18 | 38.7 | 45.9 | 40.9 | 34.3 | 33.9 | 57.9 | 66.9 |
| Superior Parietal Lobule | L | −28 | −56 | 50 | 35.6 | 32.0 | 40.0 | 34.8 | 35.8 | 61.3 | 58.2 |
| Superior Frontal Gyrus | L | −16 | 2 | 68 | 38.3 | 37.1 | 43.1 | 34.8 | 38.0 | 64.1 | 59.6 |
| Paracentral Lobule | L | −10 | −16 | 76 | 32.4 | 27.5 | 41.9 | 28.9 | 31.3 | 57.5 | 56.1 |
| Precuneus | L | −2 | −54 | 60 | 33.8 | 39.1 | 38.3 | 25.3 | 32.3 | 57.6 | 58.4 |
| **Cluster 3** (1,458 voxels) | | | | | **40.1** | **42.9** | **42.6** | **38.0** | **36.8** | **74.1** | **54.1** |
| Cerebellum, lobule IV–V | L | −18 | −52 | −16 | 46.7 | 56.8 | 42.7 | 42.5 | 44.8 | 85.2 | 54.7 |
| Cerebellum, lobule VI | L | −34 | −52 | −28 | 40.6 | 35.4 | 47.8 | 41.2 | 38.0 | 73.0 | 56.2 |
| Cerebellum, lobule VI | L | −4 | −70 | −14 | 36.3 | 40.2 | 44.7 | 34.0 | 26.3 | 62.1 | 58.0 |
| Cerebellum, Crus I | L | −20 | −76 | −28 | 35.1 | 35.1 | 48.4 | 28.6 | 28.5 | 58.8 | 59.3 |
| **Cluster 4** (706 voxels) | | | | | **38.0** | **37.5** | **40.5** | **38.7** | **33.4** | **72.6** | **51.7** |
| Cerebellum, lobule VIII | L | −20 | −54 | −50 | 44.1 | 40.2 | 50.6 | 48.9 | 36.6 | 82.3 | 53.6 |
| **Cluster 5** (366 voxels) | | | | | **36.0** | **39.8** | **43.2** | **32.4** | **28.4** | **63.0** | **56.9** |
| Cerebellum, lobule VIII | R | 12 | −66 | −46 | 36.3 | 46.9 | 43.2 | 27.7 | 27.3 | 62.5 | 57.2 |
| Cerebellum, lobule VIII | R | 30 | −54 | −52 | 37.5 | 38.0 | 34.9 | 31.4 | 45.9 | 66.5 | 56.6 |
| **Cluster 6** (217 voxels) | | | | | **33.1** | **38.0** | **38.7** | **27.4** | **28.4** | **56.7** | **58.3** |
| Paracentral Lobule | L | −8 | −26 | 50 | 32.2 | 37.5 | 35.2 | 32.3 | 23.6 | 55.7 | 57.4 |
| **Cluster 7** (158 voxels) | | | | | **34.2** | **36.7** | **31.0** | **34.5** | **34.7** | **62.5** | **54.8** |
| Cerebellum, lobule IV–V | R | 22 | −46 | −28 | 33.4 | 36.2 | 27.8 | 36.8 | 32.9 | 62.7 | 53.2 |
| Cerebellum, lobule VI | R | 20 | −66 | −26 | 35.3 | 31.0 | 49.0 | 31.8 | 29.5 | 63.3 | 55.8 |
| **All significant voxels** | | | | | **38.8** | **38.9** | **43.0** | **37.3** | **36.0** | **68.9** | **56.3** |

*Note.* Group-mean values derived from the confusion matrices of the four-class searchlight classifier (radius = 3 voxels; see Supplementary Table 9 for peak statistics). Bold rows give averages across all voxels of each significant cluster; indented rows give values at each local maximum. Acc. = four-class decoding accuracy (chance = 25%). SA, FA, SP, FP = percentage of test samples of slow arm, fast arm, slow palm and fast palm correctly classified (chance = 25%). Site = percentage of samples assigned to a condition with the correct stimulation site, regardless of speed (chance = 50%). Speed = percentage of correctly sited samples also assigned the correct speed (speed accuracy within site; chance = 50%). Values are descriptive, as clusters and local maxima were defined from the same data. Coordinates in MNI space (mm). Anatomical labels from the AFNI CA_ML_18_MNI (Macro Labels, N27-MNI) atlas. H = hemisphere; L = left, R = right, M = midline. [a]Peak outside a labelled voxel; nearest label within 5 mm reported.

**Supplementary Table ~~5~~6**
*Site decoding (arm vs. palm), Experiment 1*

| Region | H | x | y | z | $T$ | Accuracy, *M* (*SD*) |
|---|---|---|---|---|---|---|
| **Cluster 1** (14,806 voxels) | | | | | | |
| Precentral Gyrus | R | 38 | −20 | 50 | 35.38 | 95.8 (5.7) |
| Superior Frontal Gyrus | R | 34 | −12 | 68 | 19.12 | 84.3 (7.8) |
| Postcentral Gyrus | R | 58 | −24 | 46 | 14.55 | 85.5 (10.6) |
| Rolandic Operculum | R | 44 | −14 | 18 | 14.37 | 88.3 (11.6) |
| Postcentral Gyrus | R | 28 | −40 | 60 | 14.03 | 81.6 (9.8) |
| Supplementary Motor Area | R | 8 | −20 | 48 | 13.68 | 81.3 (10.0) |
| Postcentral Gyrus | R | 62 | −12 | 30 | 11.04 | 78.4 (11.2) |
| Middle Cingulate Cortex | L | −4 | −4 | 48 | 9.34 | 71.6 (10.1) |
| Insula | R | 36 | 4 | 12 | 9.31 | 68.5 (8.7) |
| Postcentral Gyrus | R | 16 | −40 | 76 | 8.26 | 69.7 (10.4) |
| Precentral Gyrus | R | 56 | −4 | 48 | 8.24 | 64.0 (7.4) |
| Superior Frontal Gyrus | R | 18 | 2 | 66 | 7.79 | 68.6 (10.4) |
| Rolandic Operculum | R | 58 | −2 | 10 | 7.40 | 69.1 (11.3) |
| Superior Occipital Gyrus | R | 26 | −78 | 44 | 6.97 | 67.5 (11.0) |
| Superior Temporal Gyrus | R | 64 | −24 | 14 | 6.95 | 71.4 (13.4) |
| Inferior Frontal Gyrus (pars opercularis) | R | 60 | 10 | 26 | 6.36 | 69.0 (13.0) |
| Precuneus | R | 14 | −60 | 56 | 6.36 | 61.0 (7.5) |
| Inferior Parietal Lobule | R | 44 | −40 | 48 | 5.75 | 69.6 (14.9) |
| Supplementary Motor Area | R | 6 | −14 | 68 | 5.70 | 62.7 (9.7) |
| Superior Temporal Gyrus | R | 64 | −44 | 20 | 5.67 | 64.1 (10.8) |
| Middle Temporal Gyrus | R | 52 | −30 | −4 | 5.27 | 59.0 (7.4) |
| Putamen | R | 34 | −12 | 0 | 4.99 | 61.7 (10.2) |
| Precuneus | R | 8 | −42 | 44 | 4.79 | 58.7 (7.9) |
| Middle Frontal Gyrus | R | 34 | 0 | 52 | 4.74 | 63.6 (12.5) |
| Precuneus[a] | R | 4 | −78 | 42 | 4.72 | 55.1 (4.7) |
| Superior Temporal Gyrus | R | 46 | −34 | 18 | 4.66 | 57.8 (7.3) |
| Inferior Frontal Gyrus (pars opercularis) | R | 50 | 16 | 4 | 4.42 | 62.3 (12.1) |
| Middle Occipital Gyrus | R | 32 | −80 | 22 | 4.40 | 60.3 (10.2) |
| Middle Cingulate Cortex[a] | R | 14 | 4 | 42 | 4.35 | 56.8 (6.8) |
| Middle Frontal Gyrus | R | 44 | 24 | 32 | 3.96 | 56.8 (7.5) |
| **Cluster 2** (7,057 voxels) | | | | | | |
| Postcentral Gyrus | L | −58 | −18 | 38 | 12.61 | 80.7 (10.6) |
| Postcentral Gyrus | L | −44 | −30 | 50 | 12.31 | 79.4 (10.4) |
| Precentral Gyrus | L | −38 | −10 | 64 | 10.19 | 72.6 (9.7) |
| Supplementary Motor Area | L | −18 | −4 | 66 | 8.12 | 66.2 (8.7) |
| Precentral Gyrus | L | −56 | 8 | 32 | 7.62 | 69.2 (11.0) |
| Superior Parietal Lobule | L | −20 | −50 | 68 | 6.88 | 67.4 (11.0) |
| Inferior Parietal Lobule | L | −28 | −44 | 48 | 6.27 | 58.0 (5.5) |
| Rolandic Operculum | L | −42 | −8 | 12 | 5.87 | 69.8 (14.7) |
| Postcentral Gyrus | L | −32 | −34 | 66 | 5.44 | 64.3 (11.5) |
| Superior Parietal Lobule | L | −28 | −64 | 56 | 4.95 | 66.5 (14.5) |
| Middle Frontal Gyrus[a] | L | −24 | −12 | 48 | 4.82 | 54.3 (3.9) |
| Supramarginal Gyrus | L | −60 | −24 | 18 | 4.68 | 64.5 (13.5) |
| Middle Frontal Gyrus | L | −36 | 6 | 52 | 4.36 | 58.7 (8.7) |
| Postcentral Gyrus[a] | L | −38 | −18 | 34 | 4.33 | 54.3 (4.3) |
| Precuneus | L | −2 | −46 | 60 | 4.12 | 57.7 (8.1) |
| Superior Occipital Gyrus | L | −24 | −74 | 38 | 4.09 | 62.6 (13.4) |
| Inferior Parietal Lobule | L | −48 | −50 | 54 | 3.90 | 60.3 (11.5) |
| Rolandic Operculum | L | −60 | 2 | 12 | 3.89 | 61.5 (12.9) |

| Region | H | x | y | z | $T$ | Accuracy, $M$ ($SD$) |
|---|---|---|---|---|---|---|
| **Cluster 3** (6,800 voxels) | | | | | | |
| Cerebellum, lobule IV–V | L | −20 | −52 | −18 | 20.91 | 90.8 (8.5) |
| Cerebellum, lobule VIII | L | −24 | −56 | −52 | 20.70 | 90.8 (8.6) |
| Cerebellum, lobule VI | L | −18 | −72 | −18 | 11.29 | 65.9 (6.2) |
| Cerebellum, lobule VII | L | −10 | −76 | −46 | 8.56 | 69.3 (9.9) |
| Inferior Occipital Gyrus | L | −44 | −70 | −16 | 6.02 | 62.3 (8.9) |
| Cerebellum, Crus I | L | −36 | −56 | −30 | 5.90 | 68.9 (14.0) |
| Cerebellar vermis, lobule VI | M | 0 | −60 | −18 | 5.25 | 67.2 (14.3) |
| Middle Temporal Gyrus | L | −48 | −58 | 2 | 4.58 | 57.4 (7.0) |
| Cerebellum, Crus II | L | −28 | −84 | −40 | 4.21 | 61.8 (12.2) |
| Inferior Temporal Gyrus | L | −62 | −54 | −12 | 3.81 | 57.4 (8.4) |
| Cerebellar vermis, lobule VII | M | 0 | −78 | −28 | 3.72 | 56.5 (7.6) |
| **Cluster 4** (852 voxels) | | | | | | |
| Cerebellum, lobule VII | R | 18 | −78 | −48 | 6.82 | 65.2 (9.7) |
| Cerebellum, lobule VIII | R | 20 | −56 | −52 | 5.87 | 70.2 (15.0) |
| **Cluster 5** (758 voxels) | | | | | | |
| Cerebellum, lobule IV–V | R | 22 | −48 | −24 | 6.06 | 70.7 (14.9) |
| Cerebellum, lobule VI | R | 26 | −68 | −26 | 5.41 | 65.2 (12.3) |
| Cerebellum, Crus I | R | 30 | −88 | −28 | 3.95 | 54.4 (4.8) |
| **Cluster 6** (497 voxels) | | | | | | |
| Inferior Temporal Gyrus | R | 48 | −62 | −8 | 5.67 | 69.6 (15.1) |

*Note.* Searchlight MVPA (linear SVM, radius = 3 voxels), leave-one-run-out cross-validation; group-level inference with SnPM13 (one-sample *t*-test, 5,000 permutations); cluster-forming threshold $T = 3.61$ ($p < .001$, df = 18), cluster-level FWE $p < .05$. Clusters ordered by size; peaks separated by ≥ 20 mm and ordered by $T$. Coordinates in MNI space (mm). Anatomical labels from the AFNI CA_ML_18_MNI (Macro Labels, N27-MNI) atlas. Accuracy = mean ($SD$) decoding accuracy (%) across participants at the peak voxel; chance = 50%. H = hemisphere; L = left, R = right, M = midline. [a]Peak outside a labelled voxel; nearest label within 5 mm reported.

#### Supplementary Table ~~6~~7

*Speed decoding (slow vs. fast), Experiment 1*

| Region | H | x | y | z | $T$ | Accuracy, $M$ ($SD$) |
|---|---|---|---|---|---|---|
| **Cluster 1** (705 voxels) | | | | | | |
| Postcentral Gyrus | R | 40 | −30 | 64 | 6.54 | 60.6 (7.0) |
| Postcentral Gyrus | R | 28 | −48 | 62 | 6.28 | 60.3 (7.1) |
| Precentral Gyrus | R | 36 | −20 | 46 | 5.50 | 60.9 (8.6) |
| Precentral Gyrus | R | 46 | −2 | 48 | 4.85 | 56.9 (6.2) |
| **Cluster 2** (323 voxels) | | | | | | |
| Supramarginal Gyrus | L | −54 | −42 | 24 | 5.50 | 65.4 (12.2) |
| **Cluster 3** (315 voxels) | | | | | | |
| Superior Parietal Lobule | L | −24 | −52 | 64 | 5.88 | 59.6 (7.1) |
| **Cluster 4** (180 voxels) | | | | | | |
| Supplementary Motor Area | L | −2 | 4 | 68 | 6.16 | 60.5 (7.4) |
| Supplementary Motor Area | L | −6 | 22 | 60 | 4.14 | 61.6 (12.2) |

*Note.* Searchlight MVPA (linear SVM, radius = 3 voxels), leave-one-run-out cross-validation; group-level inference with SnPM13 (one-sample *t*-test, 5,000 permutations); cluster-forming threshold $T = 3.61$ ($p < .001$, df = 18), cluster-level FWE $p < .05$. Clusters ordered by size; peaks separated by ≥ 20 mm and ordered by $T$. Coordinates in MNI space (mm). Anatomical labels from the AFNI CA_ML_18_MNI (Macro Labels, N27-MNI) atlas. Accuracy = mean ($SD$) decoding accuracy (%) across participants at the peak voxel; chance = 50%. H = hemisphere; L = left, R = right, M = midline.

**Supplementary Table 7**

*Four-class decoding in Experiment 1: classification of individual conditions, stimulation site and speed*

| Region | H | x | y | z | Acc. | SA | FA | SP | FP | Site | Speed |
|---|---|---|---|---|---|---|---|---|---|---|---|
| **Cluster 1** (8,067 voxels) | | | | | **40.0** | **40.0** | **44.1** | **37.7** | **38.2** | **70.7** | **56.6** |
| Postcentral Gyrus | R | 40 | −30 | 48 | 56.1 | 55.1 | 63.5 | 51.7 | 54.1 | 89.5 | 62.7 |
| Middle Frontal Gyrus | R | 40 | −6 | 60 | 48.1 | 47.5 | 48.2 | 55.9 | 40.6 | 82.6 | 58.1 |
| Precentral Gyrus | R | 34 | −28 | 68 | 48.9 | 49.5 | 57.2 | 42.4 | 46.4 | 82.0 | 59.5 |
| Rolandic Operculum | R | 44 | −14 | 18 | 48.8 | 55.7 | 51.5 | 40.6 | 47.5 | 84.5 | 58.0 |
| Precentral Gyrus | R | 56 | −12 | 46 | 46.0 | 50.6 | 52.1 | 38.6 | 42.7 | 81.3 | 56.4 |
| Superior Parietal Lobule | R | 26 | −48 | 70 | 37.4 | 34.7 | 43.3 | 37.0 | 34.6 | 69.8 | 53.6 |
| Supplementary Motor Area | R | 6 | −8 | 68 | 36.6 | 29.5 | 48.6 | 39.5 | 29.0 | 65.0 | 56.0 |
| Middle Cingulate Cortex | R | 14 | −20 | 44 | 37.7 | 37.6 | 39.7 | 36.3 | 37.1 | 68.3 | 55.2 |
| Middle Cingulate Cortex | R | 12 | 4 | 44 | 34.3 | 30.1 | 38.0 | 38.2 | 30.8 | 63.8 | 53.7 |
| Inferior Frontal Gyrus (pars opercularis) | R | 56 | 10 | 22 | 43.6 | 43.0 | 43.5 | 43.4 | 44.4 | 64.5 | 67.6 |
| Paracentral Lobule | R | 14 | −40 | 56 | 34.7 | 36.6 | 36.0 | 24.9 | 41.1 | 59.8 | 57.7 |
| Precentral Gyrus[a] | R | 36 | −12 | 40 | 34.6 | 33.1 | 33.7 | 31.3 | 40.5 | 67.5 | 51.3 |
| Supramarginal Gyrus | R | 60 | −28 | 22 | 42.7 | 48.3 | 40.5 | 46.0 | 35.9 | 68.2 | 62.5 |
| Precuneus | R | 4 | −56 | 64 | 33.3 | 39.9 | 32.6 | 29.0 | 31.6 | 56.2 | 59.0 |
| Middle Cingulate Cortex | L | −12 | 2 | 42 | 31.0 | 30.6 | 33.0 | 32.3 | 28.0 | 54.9 | 56.5 |
| Postcentral Gyrus | R | 64 | −8 | 28 | 38.2 | 46.8 | 37.2 | 29.6 | 39.3 | 69.3 | 55.2 |
| Supplementary Motor Area | L | −6 | 8 | 66 | 38.9 | 47.7 | 35.9 | 38.5 | 33.4 | 59.1 | 65.9 |
| Superior Parietal Lobule | R | 24 | −66 | 60 | 34.0 | 32.8 | 41.2 | 32.2 | 29.6 | 58.4 | 58.1 |
| Rolandic Operculum | R | 40 | −34 | 20 | 33.0 | 28.4 | 36.0 | 33.5 | 34.0 | 55.4 | 59.4 |
| Superior Temporal Gyrus | R | 62 | −10 | 8 | 33.9 | 47.3 | 30.9 | 28.1 | 29.5 | 65.2 | 51.6 |
| Postcentral Gyrus | R | 14 | −34 | 78 | 33.2 | 30.8 | 40.0 | 20.2 | 41.9 | 61.3 | 53.8 |
| Superior Frontal Gyrus | R | 24 | 2 | 70 | 33.3 | 33.7 | 39.6 | 31.9 | 28.1 | 61.5 | 54.1 |
| **Cluster 2** (4,941 voxels) | | | | | **37.3** | **36.1** | **42.2** | **37.3** | **33.5** | **65.1** | **57.2** |
| Superior Parietal Lobule | L | −20 | −50 | 68 | 39.1 | 30.8 | 43.4 | 44.6 | 37.5 | 66.2 | 58.8 |
| Inferior Parietal Lobule | L | −32 | −36 | 42 | 35.0 | 36.3 | 46.0 | 36.0 | 21.7 | 63.9 | 53.9 |
| Supramarginal Gyrus | L | −58 | −24 | 42 | 43.6 | 32.9 | 48.8 | 58.1 | 34.7 | 74.6 | 57.8 |
| Precentral Gyrus | L | −30 | −14 | 70 | 40.3 | 37.4 | 41.8 | 43.4 | 38.7 | 70.5 | 57.3 |
| Postcentral Gyrus | L | −44 | −32 | 58 | 40.3 | 41.3 | 42.8 | 36.6 | 40.7 | 72.8 | 55.4 |
| Middle Frontal Gyrus | L | −24 | −12 | 50 | 31.0 | 30.6 | 34.3 | 29.7 | 29.6 | 56.2 | 55.3 |
| Precentral Gyrus | L | −54 | −2 | 32 | 36.8 | 35.8 | 37.8 | 35.7 | 38.0 | 61.7 | 59.9 |
| Rolandic Operculum | L | −46 | −20 | 16 | 36.5 | 50.8 | 33.0 | 27.7 | 34.7 | 66.0 | 54.9 |
| Precentral Gyrus | L | −46 | −6 | 56 | 31.4 | 29.1 | 33.6 | 33.5 | 29.3 | 56.0 | 56.0 |
| Superior Temporal Gyrus | L | −60 | −36 | 18 | 38.7 | 45.9 | 40.9 | 34.3 | 33.9 | 57.9 | 66.9 |
| Superior Parietal Lobule | L | −28 | −56 | 50 | 35.6 | 32.0 | 40.0 | 34.8 | 35.8 | 61.3 | 58.2 |
| Superior Frontal Gyrus | L | −16 | 2 | 68 | 38.3 | 37.1 | 43.1 | 34.8 | 38.0 | 64.1 | 59.6 |
| Paracentral Lobule | L | −10 | −16 | 76 | 32.4 | 27.5 | 41.9 | 28.9 | 31.3 | 57.5 | 56.1 |
| Precuneus | L | −2 | −54 | 60 | 33.8 | 39.1 | 38.3 | 25.3 | 32.3 | 57.6 | 58.4 |
| **Cluster 3** (1,458 voxels) | | | | | **40.1** | **42.9** | **42.6** | **38.0** | **36.8** | **74.1** | **54.1** |
| Cerebellum, lobule IV–V | L | −18 | −52 | −16 | 46.7 | 56.8 | 42.7 | 42.5 | 44.8 | 85.2 | 54.7 |
| Cerebellum, lobule VI | L | −34 | −52 | −28 | 40.6 | 35.4 | 47.8 | 41.2 | 38.0 | 73.0 | 56.2 |
| Cerebellum, lobule VI | L | −4 | −70 | −14 | 36.3 | 40.2 | 44.7 | 34.0 | 26.3 | 62.1 | 58.0 |
| Cerebellum, Crus I | L | −20 | −76 | −28 | 35.1 | 35.1 | 48.4 | 28.6 | 28.5 | 58.8 | 59.3 |
| **Cluster 4** (706 voxels) | | | | | **38.0** | **37.5** | **40.5** | **38.7** | **33.4** | **72.6** | **51.7** |
| Cerebellum, lobule VIII | L | −20 | −54 | −50 | 44.1 | 40.2 | 50.6 | 48.9 | 36.6 | 82.3 | 53.6 |
| **Cluster 5** (366 voxels) | | | | | **36.0** | **39.8** | **43.2** | **32.4** | **28.4** | **63.0** | **56.9** |
| Cerebellum, lobule VIII | R | 12 | −66 | −46 | 36.3 | 46.9 | 43.2 | 27.7 | 27.3 | 62.5 | 57.2 |
| Cerebellum, lobule VIII | R | 30 | −54 | −52 | 37.5 | 38.0 | 34.9 | 31.4 | 45.9 | 66.5 | 56.6 |
| **Cluster 6** (217 voxels) | | | | | **33.1** | **38.0** | **38.7** | **27.4** | **28.4** | **56.7** | **58.3** |
| Paracentral Lobule | L | −8 | −26 | 50 | 32.2 | 37.5 | 35.2 | 32.3 | 23.6 | 55.7 | 57.4 |
| **Cluster 7** (158 voxels) | | | | | **34.2** | **36.7** | **31.0** | **34.5** | **34.7** | **62.5** | **54.8** |
| Cerebellum, lobule IV–V | R | 22 | −46 | −28 | 33.4 | 36.2 | 27.8 | 36.8 | 32.9 | 62.7 | 53.2 |

| Region | H | x | y | z | Acc. | SA | FA | SP | FP | Site | Speed |
|---|---|---|---|---|---|---|---|---|---|---|---|
| Cerebellum, lobule VI | R | 20 | −66 | −26 | 35.3 | 31.0 | 49.0 | 31.8 | 29.5 | 63.3 | 55.8 |
| **All significant voxels** | | | | | **38.8** | **38.9** | **43.0** | **37.3** | **36.0** | **68.9** | **56.3** |

*Note.* Group-mean values derived from the confusion matrices of the four-class searchlight classifier (radius = 3 voxels; see Supplementary Table 9 for peak statistics). Bold rows give averages across all voxels of each significant cluster; indented rows give values at each local maximum. Acc. = four-class decoding accuracy (chance = 25%). SA, FA, SP, FP = percentage of test samples of slow arm, fast arm, slow palm and fast palm correctly classified (chance = 25%). Site = percentage of samples assigned to a condition with the correct stimulation site, regardless of speed (chance = 50%). Speed = percentage of correctly sited samples also assigned the correct speed (speed accuracy within site; chance = 50%). Values are descriptive, as clusters and local maxima were defined from the same data. Coordinates in MNI space (mm). Anatomical labels from the AFNI CA_ML_18_MNI (Macro Labels, N27-MNI) atlas. H = hemisphere; L = left, R = right, M = midline. [a]Peak outside a labelled voxel; nearest label within 5 mm reported.

#### Supplementary Table 8

*Site decoding in Experiment 1: classification of arm and palm stimulation*

| Region | H | x | y | z | Acc. | Arm | Palm |
|---|---|---|---|---|---|---|---|
| **Cluster 1** (14,806 voxels) | | | | | **68.5** | **71.6** | **65.5** |
| Precentral Gyrus | R | 38 | −20 | 50 | 95.8 | 95.7 | 95.9 |
| Superior Frontal Gyrus | R | 34 | −12 | 68 | 84.3 | 84.3 | 84.3 |
| Postcentral Gyrus | R | 58 | −24 | 46 | 85.5 | 88.8 | 82.1 |
| Rolandic Operculum | R | 44 | −14 | 18 | 88.3 | 87.4 | 89.2 |
| Postcentral Gyrus | R | 28 | −40 | 60 | 81.6 | 82.8 | 80.4 |
| Supplementary Motor Area | R | 8 | −20 | 48 | 81.3 | 86.2 | 76.4 |
| Postcentral Gyrus | R | 62 | −12 | 30 | 78.4 | 86.6 | 70.2 |
| Middle Cingulate Cortex | L | −4 | −4 | 48 | 71.6 | 72.9 | 70.4 |
| Insula | R | 36 | 4 | 12 | 68.5 | 68.1 | 69.0 |
| Postcentral Gyrus | R | 16 | −40 | 76 | 69.7 | 71.8 | 67.6 |
| Precentral Gyrus | R | 56 | −4 | 48 | 64.0 | 66.5 | 61.4 |
| Superior Frontal Gyrus | R | 18 | 2 | 66 | 68.6 | 73.5 | 63.7 |
| Rolandic Operculum | R | 58 | −2 | 10 | 69.1 | 73.1 | 65.2 |
| Superior Occipital Gyrus | R | 26 | −78 | 44 | 67.5 | 78.6 | 56.5 |
| Superior Temporal Gyrus | R | 64 | −24 | 14 | 71.4 | 76.0 | 66.7 |
| Inferior Frontal Gyrus (pars opercularis) | R | 60 | 10 | 26 | 69.0 | 73.8 | 64.2 |
| Precuneus | R | 14 | −60 | 56 | 61.0 | 65.4 | 56.6 |
| Inferior Parietal Lobule | R | 44 | −40 | 48 | 69.6 | 68.5 | 70.7 |
| Supplementary Motor Area | R | 6 | −14 | 68 | 62.7 | 65.7 | 59.8 |
| Superior Temporal Gyrus | R | 64 | −44 | 20 | 64.1 | 68.3 | 59.8 |
| Middle Temporal Gyrus | R | 52 | −30 | −4 | 59.0 | 59.8 | 58.2 |
| Putamen | R | 34 | −12 | 0 | 61.7 | 65.0 | 58.4 |
| Precuneus | R | 8 | −42 | 44 | 58.7 | 57.7 | 59.7 |
| Middle Frontal Gyrus | R | 34 | 0 | 52 | 63.6 | 67.3 | 59.9 |
| Precuneus[a] | R | 4 | −78 | 42 | 55.1 | 57.5 | 52.8 |
| Superior Temporal Gyrus | R | 46 | −34 | 18 | 57.8 | 62.2 | 53.5 |
| Inferior Frontal Gyrus (pars opercularis) | R | 50 | 16 | 4 | 62.3 | 67.8 | 56.9 |
| Middle Occipital Gyrus | R | 32 | −80 | 22 | 60.3 | 70.8 | 49.7 |
| Middle Cingulate Cortex[a] | R | 14 | 4 | 42 | 56.8 | 57.7 | 55.9 |
| Middle Frontal Gyrus | R | 44 | 24 | 32 | 56.8 | 60.3 | 53.4 |
| **Cluster 2** (7,057 voxels) | | | | | **65.6** | **69.1** | **62.1** |
| Postcentral Gyrus | L | −58 | −18 | 38 | 80.7 | 82.6 | 78.8 |
| Postcentral Gyrus | L | −44 | −30 | 50 | 79.4 | 81.5 | 77.2 |
| Precentral Gyrus | L | −38 | −10 | 64 | 72.6 | 76.2 | 69.0 |
| Supplementary Motor Area | L | −18 | −4 | 66 | 66.2 | 69.3 | 63.1 |
| Precentral Gyrus | L | −56 | 8 | 32 | 69.2 | 74.3 | 64.0 |
| Superior Parietal Lobule | L | −20 | −50 | 68 | 67.4 | 68.9 | 65.8 |
| Inferior Parietal Lobule | L | −28 | −44 | 48 | 58.0 | 63.2 | 52.7 |

| Region | H | x | y | z | Acc. | Arm | Palm |
|---|---|---|---|---|---|---|---|
| Rolandic Operculum | L | −42 | −8 | 12 | 69.8 | 75.4 | 64.1 |
| Postcentral Gyrus | L | −32 | −34 | 66 | 64.3 | 70.4 | 58.3 |
| Superior Parietal Lobule | L | −28 | −64 | 56 | 66.5 | 69.2 | 63.7 |
| Middle Frontal Gyrus[a] | L | −24 | −12 | 48 | 54.3 | 56.5 | 52.1 |
| Supramarginal Gyrus | L | −60 | −24 | 18 | 64.5 | 70.7 | 58.3 |
| Middle Frontal Gyrus | L | −36 | 6 | 52 | 58.7 | 54.7 | 62.6 |
| Postcentral Gyrus[a] | L | −38 | −18 | 34 | 54.3 | 53.5 | 55.1 |
| Precuneus | L | −2 | −46 | 60 | 57.7 | 63.6 | 51.8 |
| Superior Occipital Gyrus | L | −24 | −74 | 38 | 62.6 | 67.6 | 57.6 |
| Inferior Parietal Lobule | L | −48 | −50 | 54 | 60.3 | 62.3 | 58.4 |
| Rolandic Operculum | L | −60 | 2 | 12 | 61.5 | 60.3 | 62.7 |
| **Cluster 3** (6,800 voxels) | | | | | **67.8** | **70.7** | **64.6** |
| Cerebellum, lobule IV–V | L | −20 | −52 | −18 | 90.8 | 88.8 | 92.8 |
| Cerebellum, lobule VIII | L | −24 | −56 | −52 | 90.8 | 90.4 | 91.2 |
| Cerebellum, lobule VI | L | −18 | −72 | −18 | 65.9 | 69.5 | 62.3 |
| Cerebellum, lobule VII | L | −10 | −76 | −46 | 69.3 | 78.9 | 59.8 |
| Inferior Occipital Gyrus | L | −44 | −70 | −16 | 62.3 | 64.7 | 59.8 |
| Cerebellum, Crus I | L | −36 | −56 | −30 | 68.9 | 73.2 | 64.7 |
| Cerebellar vermis, lobule VI | M | 0 | −60 | −18 | 67.2 | 70.9 | 63.6 |
| Middle Temporal Gyrus | L | −48 | −58 | 2 | 57.4 | 55.5 | 59.3 |
| Cerebellum, Crus II | L | −28 | −84 | −40 | 61.8 | 67.0 | 56.5 |
| Inferior Temporal Gyrus | L | −62 | −54 | −12 | 57.4 | 58.7 | 56.0 |
| Cerebellar vermis, lobule VII | M | 0 | −78 | −28 | 56.5 | 64.1 | 48.9 |
| **Cluster 4** (852 voxels) | | | | | **64.3** | **67.5**[b] | **61.4**[b] |
| Cerebellum, lobule VII | R | 18 | −78 | −48 | 65.2 | 70.2 | 60.1 |
| Cerebellum, lobule VIII | R | 20 | −56 | −52 | 70.2 | 71.9 | 68.4 |
| **Cluster 5** (758 voxels) | | | | | **62.7** | **69.6** | **55.9** |
| Cerebellum, lobule IV–V | R | 22 | −48 | −24 | 70.7 | 69.9 | 71.5 |
| Cerebellum, lobule VI | R | 26 | −68 | −26 | 65.2 | 72.1 | 58.3 |
| Cerebellum, Crus I | R | 30 | −88 | −28 | 54.4 | 58.7 | 50.0 |
| **Cluster 6** (497 voxels) | | | | | **63.5** | **69.9** | **57.0** |
| Inferior Temporal Gyrus | R | 48 | −62 | −8 | 69.6 | 77.9 | 61.4 |
| **All significant voxels** | | | | | **67.4** | **70.6** | **64.0** |

*Note.* Group-mean values derived from the confusion matrices of the site (arm vs. palm) searchlight classifier (radius = 3 voxels; see Supplementary Table 10 for peak statistics). Bold rows give averages across all voxels of each significant cluster; indented rows give values at each local maximum. Acc. = decoding accuracy; Arm, Palm = percentage of test samples of each class correctly classified (chance = 50% for all columns). Values are descriptive, as clusters and local maxima were defined from the same data. Coordinates in MNI space (mm). Anatomical labels from the AFNI CA_ML_18_MNI (Macro Labels, N27-MNI) atlas. H = hemisphere; L = left, R = right, M = midline. [a]Peak outside a labelled voxel; nearest label within 5 mm reported. [b]Location at the inferior edge of the cerebellum, where smoothing partly averages in values from outside the brain; class-wise values were rescaled so that each row of the confusion matrix sums to 100% (accuracy reported as in the peak table).

#### Supplementary Table 9

*Speed decoding in Experiment 1: classification of slow and fast stroking*

| Region | H | x | y | z | Acc. | Slow | Fast |
|---|---|---|---|---|---|---|---|
| **Cluster 1** (705 voxels) | | | | | **58.7** | **56.4** | **61.0** |
| Postcentral Gyrus | R | 40 | −30 | 64 | 60.6 | 60.4 | 60.8 |
| Postcentral Gyrus | R | 28 | −48 | 62 | 60.3 | 60.5 | 60.0 |
| Precentral Gyrus | R | 36 | −20 | 46 | 60.9 | 54.5 | 67.2 |
| Precentral Gyrus | R | 46 | −2 | 48 | 56.9 | 55.4 | 58.4 |
| **Cluster 2** (323 voxels) | | | | | **61.6** | **64.4** | **58.7** |
| Supramarginal Gyrus | L | −54 | −42 | 24 | 65.4 | 66.2 | 64.6 |

| ~~Region~~ | ~~H~~ | ~~x~~ | ~~y~~ | ~~z~~ | ~~Acc.~~ | ~~Slow~~ | ~~Fast~~ |
| --- | --- | --- | --- | --- | --- | --- | --- |
| ~~**Cluster 3** (315 voxels)~~ | | | | | ~~**59.3**~~ | ~~**60.0**~~ | ~~**58.7**~~ |
| ~~Superior Parietal Lobule~~ | ~~L~~ | ~~−24~~ | ~~−52~~ | ~~64~~ | ~~59.6~~ | ~~62.2~~ | ~~56.9~~ |
| ~~**Cluster 4** (180 voxels)~~ | | | | | ~~**61.6**~~ | ~~**64.1**~~ | ~~**59.1**~~ |
| ~~Supplementary Motor Area~~ | ~~L~~ | ~~−2~~ | ~~4~~ | ~~68~~ | ~~60.5~~ | ~~60.5~~ | ~~60.4~~ |
| ~~Supplementary Motor Area~~ | ~~L~~ | ~~−6~~ | ~~22~~ | ~~60~~ | ~~61.6~~ | ~~68.5~~ | ~~54.8~~ |
| ~~**All significant voxels**~~ | | | | | ~~**59.8**~~ | ~~**59.8**~~ | ~~**59.8**~~ |

~~*Note.* Group-mean values derived from the confusion matrices of the speed (slow vs. fast) searchlight classifier (radius = 3 voxels; see Supplementary Table 11 for peak statistics). Bold rows give averages across all voxels of each significant cluster; indented rows give values at each local maximum. Acc. = decoding accuracy; Slow, Fast = percentage of test samples of each class correctly classified (chance = 50% for all columns). Values are descriptive, as clusters and local maxima were defined from the same data. Coordinates in MNI space (mm). Anatomical labels from the AFNI CA_ML_18_MNI (Macro Labels, N27-MNI) atlas. H = hemisphere; L = left, R = right, M = midline.~~

#### Supplementary Table ~~10~~8

*Familiarity × pleasantness rating interaction, Experiment 2*

| Region | H | x | y | z | $F$ |
| --- | --- | --- | --- | --- | --- |
| **Cluster 1** (12 voxels) | | | | | |
| Precuneus | R | 10 | −47 | 58 | 21.08 |

*Note.* Linear mixed-effects model (AFNI 3dLME). Voxel-level threshold $p < .002$ (uncorrected); cluster-level FWE $\alpha = .05$ (3dClustSim, minimum cluster size $k = 10$ voxels). Pleasantness ratings were averaged per condition and participant and mean-centred within condition. Clusters ordered by size; up to 10 peaks per cluster, separated by $\geq 10$ mm and ordered by $F$. Coordinates in MNI space (mm). Anatomical labels from the AFNI CA_ML_18_MNI (Macro Labels, N27-MNI) atlas. H = hemisphere; L = left, R = right, M = midline.

### Supplementary Table ~~11~~9

*Site decoding in Experiment 2: classification of arm and palm stimulation*

| Region | H | x | y | z | Acc. | Arm | Palm |
|---|---|---|---|---|---|---|---|
| **Cluster 1** (9,032 voxels) | | | | | **67.0** | **66.7** | **67.3** |
| Postcentral Gyrus | L | −42 | −32 | 48 | 87.5 | 89.6 | 85.3 |
| Rolandic Operculum | L | −40 | −16 | 18 | 85.5 | 87.6 | 83.4 |
| Postcentral Gyrus | L | −38 | −32 | 68 | 76.1 | 76.2 | 76.0 |
| Precentral Gyrus | L | −30 | −12 | 60 | 75.5 | 74.8 | 76.3 |
| Postcentral Gyrus | L | −46 | −12 | 48 | 78.0 | 78.1 | 77.8 |
| Supramarginal Gyrus | L | −58 | −24 | 36 | 72.2 | 73.6 | 70.8 |
| Postcentral Gyrus | L | −24 | −44 | 60 | 70.3 | 69.5 | 71.2 |
| Supplementary Motor Area | L | −4 | −10 | 54 | 71.6 | 73.5 | 69.7 |
| Superior Temporal Gyrus | L | −44 | −36 | 10 | 54.5 | 53.8 | 55.2 |
| Precuneus | L | −10 | −58 | 52 | 60.7 | 61.6 | 59.7 |
| Superior Temporal Gyrus | L | −46 | −10 | −2 | 59.3 | 60.4 | 58.1 |
| Inferior Parietal Lobule[a] | L | −28 | −44 | 40 | 60.4 | 61.3 | 59.5 |
| Precentral Gyrus | L | −40 | 0 | 32 | 59.1 | 57.9 | 60.3 |
| Superior Frontal Gyrus | L | −16 | −8 | 74 | 59.2 | 63.5 | 54.8 |
| Middle Frontal Gyrus | L | −34 | 6 | 52 | 58.8 | 55.9 | 61.7 |
| Precentral Gyrus | L | −58 | 10 | 28 | 57.8 | 58.6 | 57.0 |
| Postcentral Gyrus | L | −62 | −16 | 18 | 61.2 | 60.6 | 61.8 |
| Supplementary Motor Area | R | 6 | 8 | 52 | 60.3 | 57.0 | 63.6 |
| Middle Cingulate Cortex[a] | L | −14 | −18 | 38 | 55.5 | 52.0 | 59.1 |
| **Cluster 2** (3,353 voxels) | | | | | **65.3** | **66.4** | **64.2** |
| Postcentral Gyrus | R | 48 | −22 | 46 | 80.8 | 82.5 | 79.2 |
| Precentral Gyrus | R | 38 | −12 | 68 | 64.5 | 66.8 | 62.1 |
| Postcentral Gyrus | R | 28 | −44 | 64 | 67.2 | 66.4 | 68.0 |
| Postcentral Gyrus | R | 34 | −34 | 38 | 60.5 | 60.2 | 60.8 |
| Postcentral Gyrus | R | 44 | −32 | 64 | 60.4 | 62.2 | 58.6 |
| Postcentral Gyrus | R | 60 | −8 | 38 | 61.5 | 65.1 | 57.9 |
| Precentral Gyrus | R | 22 | −14 | 56 | 55.7 | 56.9 | 54.4 |
| **Cluster 3** (1,735 voxels) | | | | | **67.5** | **65.8** | **69.2** |
| Cerebellum, lobule IV–V | R | 16 | −52 | −24 | 79.0 | 78.6 | 79.3 |
| Cerebellar vermis, lobule IV–V | M | 2 | −56 | −10 | 63.9 | 63.8 | 64.0 |
| Cerebellum, lobule IV–V | R | 30 | −38 | −28 | 61.6 | 60.7 | 62.6 |
| **Cluster 4** (945 voxels) | | | | | **66.8** | **66.0**[b] | **70.9**[b] |
| Cerebellum, lobule VIII | R | 16 | −58 | −50 | 81.7 | 81.3[b] | 86.6[b] |
| **Cluster 5** (468 voxels) | | | | | **59.8** | **57.5** | **62.1** |
| Middle Temporal Gyrus | L | −48 | −60 | −2 | 59.9 | 59.7 | 60.0 |
| Middle Occipital Gyrus | L | −40 | −74 | 10 | 59.9 | 60.0 | 59.7 |
| **Cluster 6** (412 voxels) | | | | | **61.3** | **57.5** | **65.1** |
| Cerebellum, lobule IV–V | L | −22 | −50 | −18 | 66.4 | 62.0 | 70.8 |
| **Cluster 7** (279 voxels) | | | | | **62.5** | **65.9** | **59.1** |
| Rolandic Operculum | R | 46 | −14 | 16 | 68.0 | 72.5 | 63.4 |
| **Cluster 8** (269 voxels) | | | | | **59.5** | **56.0** | **63.0** |
| Middle Temporal Gyrus | R | 58 | −52 | 4 | 62.6 | 60.0 | 65.3 |
| Middle Temporal Gyrus | R | 44 | −68 | 6 | 58.3 | 56.7 | 59.8 |
| **Cluster 9** (210 voxels) | | | | | **60.0** | **57.7** | **62.4** |
| Superior Occipital Gyrus | L | −22 | −74 | 30 | 56.7 | 54.1 | 59.4 |

| Region | H | x | y | z | Acc. | Arm | Palm |
|---|---|---|---|---|---|---|---|
| Middle Occipital Gyrus | L | −38 | −86 | 26 | 57.8 | 56.4 | 59.2 |
| **All significant voxels** | | | | | **66.1** | **65.4** | **66.3** |

*Note.* Group-mean values derived from the confusion matrices of the site (arm vs. palm; leave-one-run-out across social contexts) searchlight classifier (radius = 3 voxels; see Supplementary Table 16 for peak statistics). Bold rows give averages across all voxels of each significant cluster; indented rows give values at each local maximum. Acc. = decoding accuracy; Arm, Palm = percentage of test samples of each class correctly classified (chance = 50% for all columns). Values are descriptive, as clusters and local maxima were defined from the same data. Coordinates in MNI space (mm). Anatomical labels from the AFNI CA_ML_18_MNI (Macro Labels, N27-MNI) atlas. H = hemisphere; L = left, R = right, M = midline. [a]Peak outside a labelled voxel; nearest label within 5 mm reported. [b]Location at the inferior edge of the cerebellum, where smoothing partly averages in values from outside the brain; class-wise values were rescaled so that each row of the confusion matrix sums to 100% (accuracy reported as in the peak table).

Confusion study 2 arm vs palm –11???
